# Assembling harmonised and read-verified cohorts across public sequencing archives

**DOI:** 10.64898/2026.12.18.775314

**Authors:** Aniruddha Mukherjee, Mukesh Reddy, Saket Choudhary

## Abstract

Public sequence archives hold millions of samples from underpowered studies that could be reassembled into cohorts. However, fragmentation across repositories and inconsistent, incomplete, and inaccurate metadata hinder their reuse. Here we present Seqout, a computational framework for unifying fragmented repositories, enabling embedding search and standardising metadata against biological ontologies using large language models. Seqout’s ‘pentimento’ layer fills the metadata gap by deriving sample attributes from deposited reads, recovering information missing or misannotated in repository records. For steatohepatitis, we use Seqout’s embedding search to assemble human and mouse cohorts, derive a human fibrosis signature and rank models against human disease. We characterise age-associated, cell-type-specific mosaic loss of chromosome Y using a Seqout-assembled single-cell blood cohort. We use pentimento on adoptive cell-therapy datasets to identify undeclared viral reactivation and microbial contamination. Seqout’s API and Model Context Protocol (MCP) server turn public archives into a queryable cohort-assembly resource for researchers and AI agents.

## Introduction

Public genomic repositories have grown exponentially over the past decade [1, 2], driven by the development of new biological assays and advances in high-throughput sequencing. Resources such as the NCBI Sequence Read Archive (SRA) [2] and Gene Expression Omnibus (GEO) [3] host large and continually expanding collections of sequencing datasets spanning diverse organisms and experimental modalities (Supplementary Fig. S1a–c).

The rapid growth of public sequencing archives provides exciting opportunities to assemble large and diverse collections of samples as ‘cohorts’ to answer questions that a single study might be underpowered to answer. Ideally, a user should be able to retrieve all samples of a given tissue or cell type, disease, age group and sex, and analyse them together. This requires all the associated metadata to be discoverable, complete, correct and standardised. In practice, however, five key challenges prevent this.

First, data are fragmented across multiple repositories, requiring users to query through different archive interfaces to perform a comprehensive search. Second, dataset records are not always linked to their associated publications, making it difficult to recover the full experimental context. Third, the metadata attributes (columns) are recorded inconsistently, hindering structured search at scale. Fourth, the biological vocabulary of the user’s query and that of the submitted metadata can differ. For example, a keyword search for “scRNA” does not retrieve all “single cell RNA-seq” datasets. Finally, the submitted metadata might be missing necessary attributes, such as whether a sample carried a microbial infection, or might have misspelled or incorrect fields, for example, mislabelled sex or Excel-corrupted gene names.

The International Nucleotide Sequence Database Collaboration (INSDC) [4] was established to ensure that raw sequencing data are synchronised across the NCBI SRA, the European Nucleotide Archive (ENA) [5] and the DNA Data Bank of Japan (DDBJ) [6]. But other archives such as the China National Center for Bioinformation (CNCB) Genome Sequence Archive (GSA) [7] and functional genomics resources such as GEO, ArrayExpress [8] and the DDBJ Genomic Expression Archive (GEA) [9] host their own data collections, which are not in sync. As a result, the same dataset can appear in multiple archives with different accession identifiers, or be available independently in just one archive, or be split across archives with separate identifiers for sequencing data and expression data matrices (Fig. 1a). Several command-line and web-based tools [10–16] have been developed to query raw and processed data as well as metadata across different repositories. However, they cover only a subset of the major public archives and do not support comprehensive search through all the repositories.

**Figure 1.**
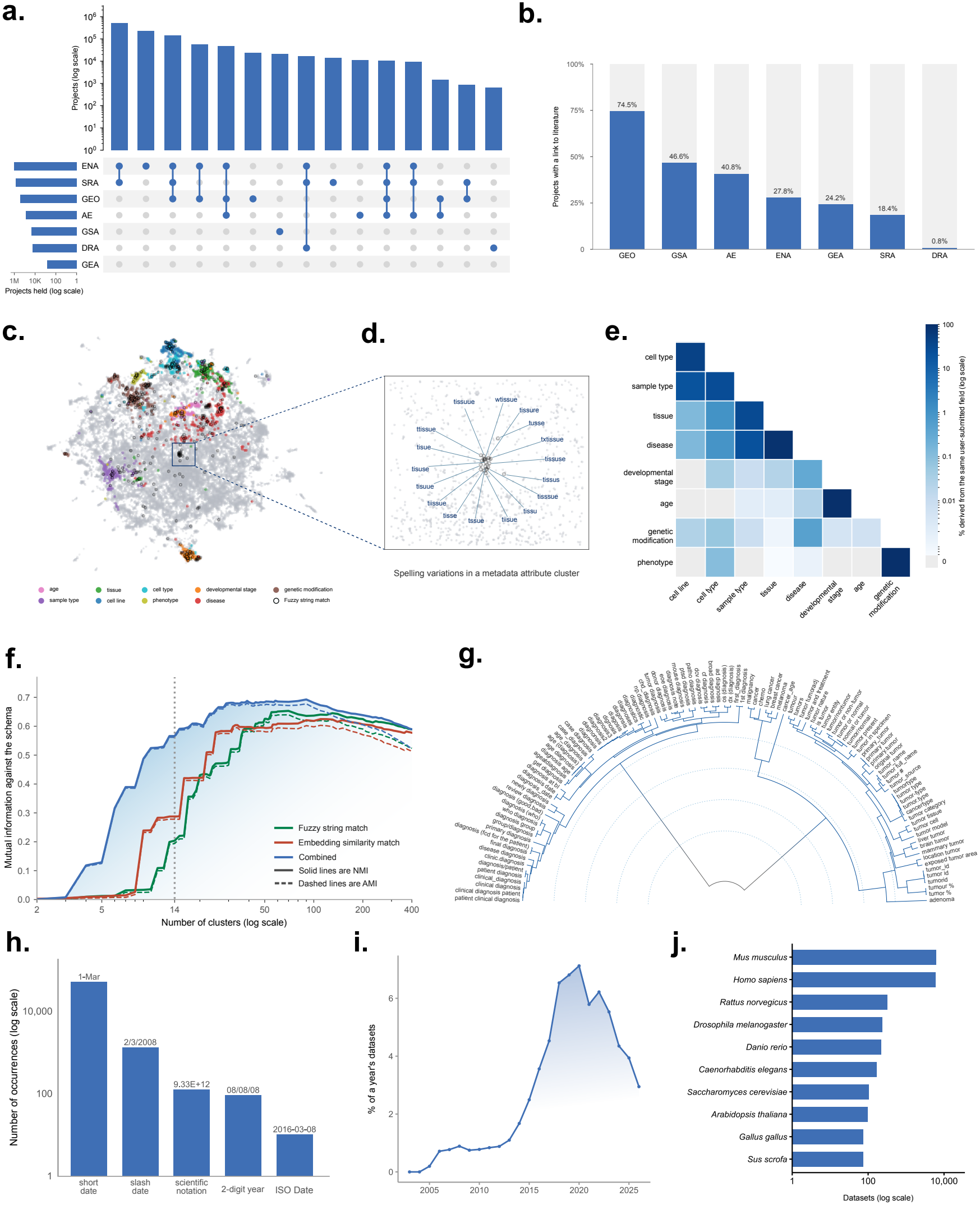
Challenges in genomics data discovery and reuse. **a**. Number of datasets (projects) per sequencing repository and their overlap across GEO, SRA, ENA, ArrayExpress (AE), GSA, DDBJ Sequence Read Archive (DRA) and DDBJ GEA. Overlaps (top 15) are synchronised copies or different data types from one project. Left bars show the total number of projects per repository. Axes are on a log scale. **b**. Share of datasets linked to a publication, per repository, without cross-archive deduplication. **c**. UMAP [32] of medembed-large [17] embeddings for a random subset of 20,000 of the 119,869 distinct submitted metadata attribute names (columns) in the index, coloured by biological attributes. Open black circles mark points that fuzzy string matching assigns to the same attribute (token-sort ratio *≥* 75; Methods). **d**. Example of typographical variants within one tissue-related cluster in **c. e**. Each cell shows one pair of ‘harmonised’ metadata columns. The value is the percentage of samples in which the two attributes have the same source field. The percentage is calculated from the samples in which each of the two attributes has a source field (16,643,883 samples in total). A higher value (darker blue) indicates two attributes (metadata columns) frequently have the same source field and are not independent. **f**. Agreement (NMI, solid; AMI, dashed) between hierarchical clusterings of the 3,497 submitter field names (metadata columns) used by the harmonisation pipeline, based on spelling, semantic, or combined similarity. The vertical line marks 14 clusters, corresponding to the 14 target attributes of the harmonisation pipeline (all 15 target attributes except assay category, which is derived from the harmonised assay). At this point, the combined measure achieves an NMI of 0.54, compared with 0.29 for semantic similarity and 0.21 for spelling similarity. All measures peak at substantially higher cluster counts. NMI = normalised mutual information; AMI = adjusted mutual information. **g**. Dendrogram of 105 disease field names (columns), drawn from 553 submitter fields mapped to the disease attribute. Fields were hierarchically clustered by average linkage using a combined spelling and semantic distance. The 105 names form two of the nine top-level groups of the tree: the main split separates names for the diagnosis from names for the tumour, with finer branches capturing spelling variants. `fcd`: *final clinical diagnosis*. **h**. Distribution of different spreadsheet corruption types. The most common example for each type is indicated at the top of the bar. **i**. Percentage of datasets per year with corrupted gene names; the post-2020 decline follows HGNC renaming (*SEPT* to *SEPTIN, MARCH* to *MARCHF, DEC1* to *DELEC1*, and so on). **j**. Ten species with the most datasets affected by Excel-induced gene name errors.

The fragmentation problem extends beyond the deposited data themselves. For reusing and interpreting these data, publications provide essential context. However, linking a dataset to its associated papers is typically left to the submitter’s discretion and is often not mandated during data deposition or publication. Consequently, 69.4% of the 1,190,671 distinct archived datasets lack a direct link to any publication, and the share with a link varies widely between repositories, from 0.8% in the DDBJ Sequence Read Archive (DRA) to 74.5% in GEO (Fig. 1b). This creates a substantial gap between the data available in public repositories and the data that can be readily utilised with their entire scientific context.

Metadata deposited in sequencing archives often carry information as free text even for key attributes such as tissue and sex. Therefore, the same concept can appear in different forms across studies. For example, male sex is annotated as “M”, “male”, “Male”, “m”, “0”, “male (XY)” and “MM”, among others. Similarly, brain tissue can be annotated as “brain”, “Brain”, “Whole brain”, “frontal cortex”, “cortex” and “Cortex”, among others, although their meaning is similar for someone interested in the brain. We explored a random subset of 20,000 of the 119,869 distinct metadata attributes (columns) by converting the column names into embeddings (numerical vectors that capture the meaning of text) [17] and grouping them by semantic similarity (Fig. 1c). The 20,000 most frequent attributes are described in Supplementary Fig. S1d–g. The tissue group alone contains *tissuue, tisssue, tisue, tssue* and more than a dozen further misspellings (Fig. 1d). The converse also occurs: the value of a single submitted attribute (column) can carry two different canonical attributes. For example, a “tissue” field with the value “liver tumor” specifies both “liver”, a tissue, and “tumor”, a disease. These are two independent attributes that in practice are derived from the same source field (Fig. 1e).

Since metadata values are also entered as free text, they are often highly heterogeneous. For example, the same disease can appear as “NAFLD”, “non-alcoholic fatty liver disease” or even “metabolic associated steatotic liver disease” [18]. Similarly, single-cell assays can appear as “scRNA-seq”, “scRNAseq” or “10x chromium”. Most archive search interfaces match the keywords of a query against this free text, so a query retrieves only the datasets that happen to share its wording.

This lack of standardised metadata remains a key barrier to retrieving samples by pre-defined attributes, both within and across repositories, thereby preventing large-scale analyses of publicly available data. Grouping submitter field names by spelling or semantic similarity alone only partially recovers the underlying attributes (Fig. 1f). The field names used for a single attribute such as disease can have many spelling and semantic variants (Fig. 1g). While pioneering resources such as ARCHS4 [19] and recount3 [20] provide uniformly processed expression data, they are limited to fixed assays, organisms and snapshots. Similarly, MetaSRA [21] harmonises metadata to ontologies but is restricted to human and mouse samples of specific assays. Logan [22] enables sequence search across SRA, and Malva [23] enables reference-free search of raw sequences at single-cell resolution. However, a general solution that scales across repositories, organisms and assays is largely lacking.

Finally, deposited metadata are often incomplete and occasionally inaccurate. Basic sample-level covariates needed for case-control analyses, such as sex and ethnicity, are frequently missing in submitted metadata. Even when reported, these attributes may be incorrect, and contamination or coinfection by other species often goes unreported [24, 25]. Similarly, in single-cell studies, technical variables, such as sequencing chemistry or whether cells or nuclei are used, strongly influence the downstream analysis. Yet, this information too is often missing or inaccurately reported. Incomplete and incorrect metadata prevent large-scale cohort assembly and reanalysis.

Gene identifiers are also vulnerable to corruption. Spreadsheet software such as Microsoft Excel silently alters gene symbols such as SEPT2 and MARCH1 into dates, and RIKEN clone identifiers such as 2310009E13 into scientific notation [26]. Despite repeated warnings [27], these errors remain common in published supplementary files (Fig. 1h–j, Supplementary Fig. S2). Corrupted gene names cannot be reliably mapped to standard annotations such as Ensembl [28], which prevents their linkage to functional and biological information. While existing tools correct individual, user-supplied gene lists [29, 30], they currently do not address corrupted entries at repository scale.

Here, we present Seqout, a computational framework and resource for harmonising metadata across seven major genomic repositories. Seqout enables cross-repository discovery through ontology-guided search and embedding-based semantic retrieval. It actively links publications to their corresponding datasets on archives. Seqout leverages large language models to map heterogeneous sample metadata to a controlled schema with ontology-linked values. It complements submitted metadata for single-cell RNA-seq datasets with read-derived characteristics such as sex, single-cell chemistry, and microbial and contaminant sequences absent from the submitted metadata. The resulting harmonised index enables the creation of ‘sample cohorts’ across datasets and repositories, supporting large-scale analyses spanning diseases, ethnicity, sex, tissues and assay types. We demonstrate this with human steatohepatitis cohorts, from which we derive a fibrosis signature, and we rank mouse models by concordance with human disease. We also assemble a single-cell blood cohort that reveals age-associated loss of chromosome Y differing by cell type. Additionally, Seqout resolves corrupted gene names to canonical gene symbols that can be reliably mapped to standard annotations. Seqout’s read-derived characteristics reveal incorrect metadata and unreported lytic virus reactivation in clinical samples. Collectively, these capabilities provide a unified framework for discovering, validating, and integrating heterogeneous public sequencing data at scale. We expose this framework to AI agents through a Model Context Protocol (MCP) [31] server, making Seqout a data layer for AI-agent-driven genomics discovery and analysis pipelines.

## Results

### Unified indexing resolves fragmentation across repositories

We first address the problem of sequencing data being fragmented across archives (Fig. 1a). Seqout maintains a regularly updated index of sequencing metadata from seven major repositories (Fig. 2a). Seqout’s index contains 2,291,027 archive-level projects, which reduce to 1,190,671 distinct projects after we collapse cross-archive accessions, for example, the same project available on both SRA and ENA. Of these, 852,430 (71.6%) projects are available in two or more archives and 238,361 (20.0%) in three or more (Fig. 1a). At the sample level, across the three INSDC archives there is a total of 82.4 million sample records (45.1 million in SRA, 36.6 million in ENA and 0.76 million in DRA), which correspond to 45.1 million distinct INSDC samples (55% of the total) after collapsing cross-archive mirrors (Methods). Duplication is not confined to INSDC mirroring, as we found that 59,154 of 80,681 ArrayExpress projects (73.3%) also appear in GEO. Of the 303,040 GEO projects, 170,918 (56.4%) also have their sequencing reads deposited in SRA under a separate accession. Out of 28,555 GSA projects, 28,497 (99.8%) are not present in any other archive. Any search restricted to SRA, ENA and DRA would hence miss these projects, highlighting the need to integrate across repositories. Seqout enables search on this integrated corpus through a single interface while preserving cross-repository links.

**Figure 2.**
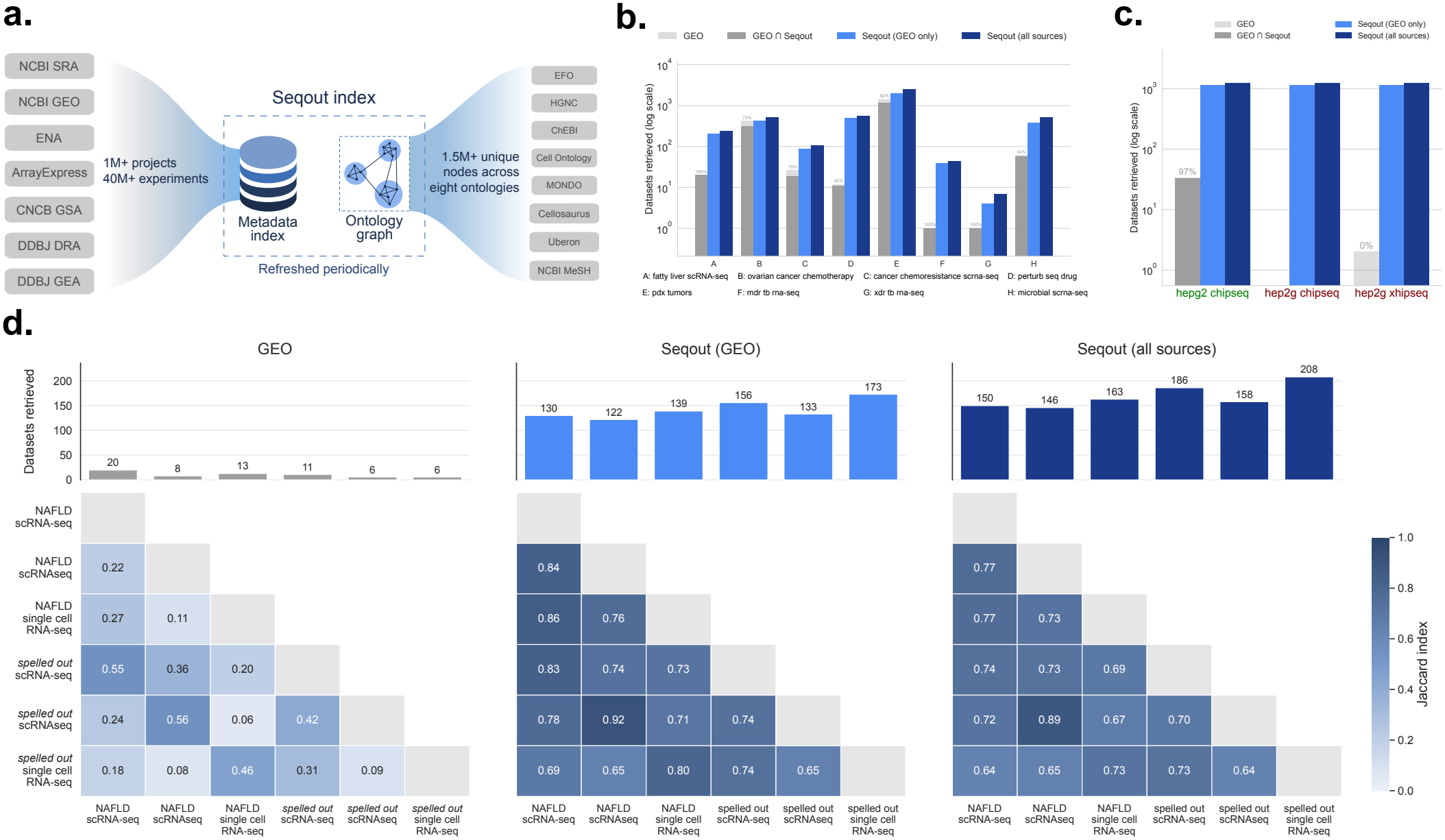
Seqout enables ontology-guided cross-repository dataset search. **a**. Public datasets from seven sequence and functional genomics archives (NCBI SRA, NCBI GEO, ENA, ArrayExpress, CNCB GSA, DDBJ DRA and DDBJ GEA) are periodically ingested to build a unified metadata index. Biomedical terms from eight ontologies (EFO, HGNC, ChEBI, Cell Ontology, Mondo, Cellosaurus, Uberon and NCBI MeSH) are used to construct a knowledge graph of interconnected biomedical concepts. These resources enable Seqout to search and retrieve datasets across repositories despite heterogeneous descriptions of biological concepts. **b**. Number of datasets retrieved by GEO’s native search and by Seqout for eight queries (A–H, listed below the panel). For GEO, the light bar shows all datasets returned and the dark bar shows those also returned by Seqout, with the percentage indicating the share of GEO’s results that are also retrieved by Seqout. Light blue, Seqout restricted to GEO; dark blue, Seqout across all sources. Log scale. **c**. Robustness to spelling errors. Datasets retrieved for one query, “HepG2 ChIP-seq”, written correctly (green) and with two variants of typographical errors (red). GEO’s native search returns no datasets for the first misspelling and, for the second, two datasets that match the misspelled cell-line name as written by their submitters but contain no ChIP-seq data (*GSE306429, GSE107728*). Seqout returns the same results for all three spellings. **d**. Robustness to synonyms and spelling variants. One query, “NAFLD single-cell RNA-seq”, is written in six ways: the disease as “NAFLD” or spelled out (“non-alcoholic fatty liver disease”), each combined with three variants of the assay name. The bars at the top show the number of datasets each query retrieves via the different methods. Matrices show the Jaccard index between the result sets of every pair of queries.

Publications are typically linked to deposited datasets by authors after publication. These provide both the biological and the technical context (i.e., how the data were processed) for the project. However, we found that 825,790 of 1,190,671 distinct projects (69.4%) lacked a linked publication in any of their archive records despite being publicly available. To bridge this gap between experimental context and sequencing data, Seqout searches PubMed Central (PMC) and Europe PMC to identify and link relevant publications. It identified publications for 27,705 distinct projects (53,982 archive records), increasing overall coverage from 30.6% to 33.0%, including publications for 17,628 GEO series (increasing GEO coverage from 74.5% to 80.4%; Supplementary Fig. S3a). Seqout also indexes publication titles to enable dataset discovery based on publication information alone. Additionally, Seqout geocodes submitting laboratories and entities, enabling users to discover datasets based on the geographic location of the submitting centre (Supplementary Fig. S4).

This is particularly useful for searching for datasets with geographical constraints, such as from labs focused on metagenomics.

### Ontology-guided search overcomes synonym and typo variation

A key challenge in large-scale genomic data analysis workflows arises from inconsistencies in biological terminology, whereby the same concept may be represented using different terms across datasets. For example, a dataset profiling “T lymphocytes” and another profiling “CD4+ helper T cells” may both be relevant to a user studying T cell biology. A keyword search for either form, however, misses datasets described with the other.

To address variation in biological terminology, Seqout uses an ontology knowledge graph that integrates eight biomedical ontologies: Mondo [33] for diseases, Uberon [34] for anatomy, the Cell Ontology [35] for cell types, the Experimental Factor Ontology (EFO) [36] for assays and experimental factors, ChEBI [37] for chemical entities, HGNC [38] for human genes, Cellosaurus [39] for cell lines and MeSH [40] for general biomedical concepts (Fig. 2a). Seqout uses this graph in ‘term expansion’ mode to include synonyms and alternative terms for biological concepts, enabling retrieval of relevant datasets regardless of the specific terminology used during original metadata deposition. Seqout also incorporates spelling correction to accommodate minor typographical errors in user queries, such as ‘Hep2G’ for ‘HepG2’.

While ‘term expansion’ broadens the search terms, we designed Seqout to ensure interpretability of search results. Seqout ensures that search results always stay grounded in explicit textual evidence. Datasets are returned only when query terms or their ontology-expanded alternatives appear directly in dataset metadata (project-level record), sample metadata or associated publications.

To benchmark Seqout’s term expansion performance, we compared it against the native search interface of GEO. We first considered eight representative queries encompassing diverse tissues, cell types, diseases and assays (Fig. 2b). For each of these queries, Seqout not only recovered the majority of the datasets returned by GEO (70–100%) but also identified additional datasets that GEO did not return. We note that systematically assessing the relevance of these additional datasets is challenging given that there is no ground truth of relevant hits for a query. However, since Seqout’s retrieval is grounded in explicit textual evidence, the textual basis for each returned dataset is transparent and auditable.

We next assessed Seqout’s robustness to typographical errors, which commonly arise when users search for cell line names and assay types. We compared results for the query “HepG2 ChIP-seq” with two misspelled variants (Fig. 2c). Seqout returned identical results across all three formulations. In contrast, GEO returned no results for one misspelling, and for the other, retrieved two datasets that did not contain the requested assay.

We further evaluated retrieval sensitivity to synonymous disease terms and variations in assay terminology using six formulations of the query “NAFLD single-cell RNA-seq” (Fig. 2d). While GEO’s native search returned results varying considerably across formulations, Seqout retrieved more datasets both when restricted to GEO and across all repositories, with greater consistency between query formulations as measured by pairwise Jaccard indices. Seqout also returned more datasets, with greater consistency, than the native search of SRA and ENA, although its overlap with the native SRA results varied widely across queries (0–100%; Supplementary Fig. S5).

### Embedding retrieval identifies similar expression profiles

Keyword-based search requires explicit conceptualisation of the query. Any open-ended exploration, such as identifying target datasets for a search topic, requires conceptualisation beyond the search terms. For example, a user may ask whether similar mouse model experiments exist for a given human disease dataset. We argued that such conceptualisation is better captured in a ‘latent space’ defined by the embeddings of a text embedding model. To enable this, Seqout stores a high-dimensional vector embedding of the metadata text for each study and implements a nearest neighbour search for identifying semantically similar datasets in that vector space. For each query dataset, neighbouring datasets are identified based on cosine similarity between their embedding representations. Embedding-based exploration therefore complements keyword search by identifying datasets that might lack explicit textual matches to the query but are semantically similar. We selected F2LLM-v2-8B [41] as our embedding model by evaluating 30 text embedding models on their ability to retrieve datasets from a curated benchmark [42] of six human conditions (Supplementary Fig. S6; Methods).

To test whether embedding neighbours were similar in gene expression, we randomly sampled 300 human bulk RNA-seq GEO series as queries and compared their top 100 embedding neighbours with two baselines from the same pool. The first baseline was the top 100 datasets ranked by BM25 [43]. The BM25 score quantifies the overlap in words between the query and a candidate dataset, giving more weight to rarer words. The second baseline was 100 randomly sampled datasets, capturing the rate expected by chance. Candidates sharing samples, a parent series (SuperSeries), a publication or a contributor with the query were excluded. We used uniformly processed RNA-seq data from ARCHS4 and classified a candidate dataset as biologically related if its expression similarity to the query exceeded the 95^th^ percentile of that query’s random candidates (see Methods).

We found that embedding neighbours were more frequently biologically related to their query datasets than datasets retrieved by keyword search alone. Among the top 10 candidates for each query, 48% of embedding neighbours were biologically related, compared with 43% for BM25 and 5% for random series (Fig. 3a; *P* = 4.0 *×* 10^*−*4^ for embedding compared with BM25), and the gap widened across the top 100 candidates (39% compared with 31%; *P* = 5.5 *×* 10^*−*13^). To quantify expression similarity directly, we identified, for each query sample, its most highly correlated sample in the candidate dataset, and took the median of these correlations across query samples (best-match *r* ; Methods). Embedding neighbours were more similar in expression to their queries than BM25 candidates in every rank bin (mean best-match *r* of 0.69 compared with 0.66 for ranks 1–10 and 0.63 compared with 0.59 for ranks 76–100), and both exceeded random candidates (0.47; Fig. 3b). When considering all candidates for each query, cosine similarity also distinguished biologically related from unrelated datasets more accurately than BM25, achieving a higher area under the receiver operating characteristic curve (AUROC) in 209 of 300 queries (Fig. 3c).

**Figure 3.**
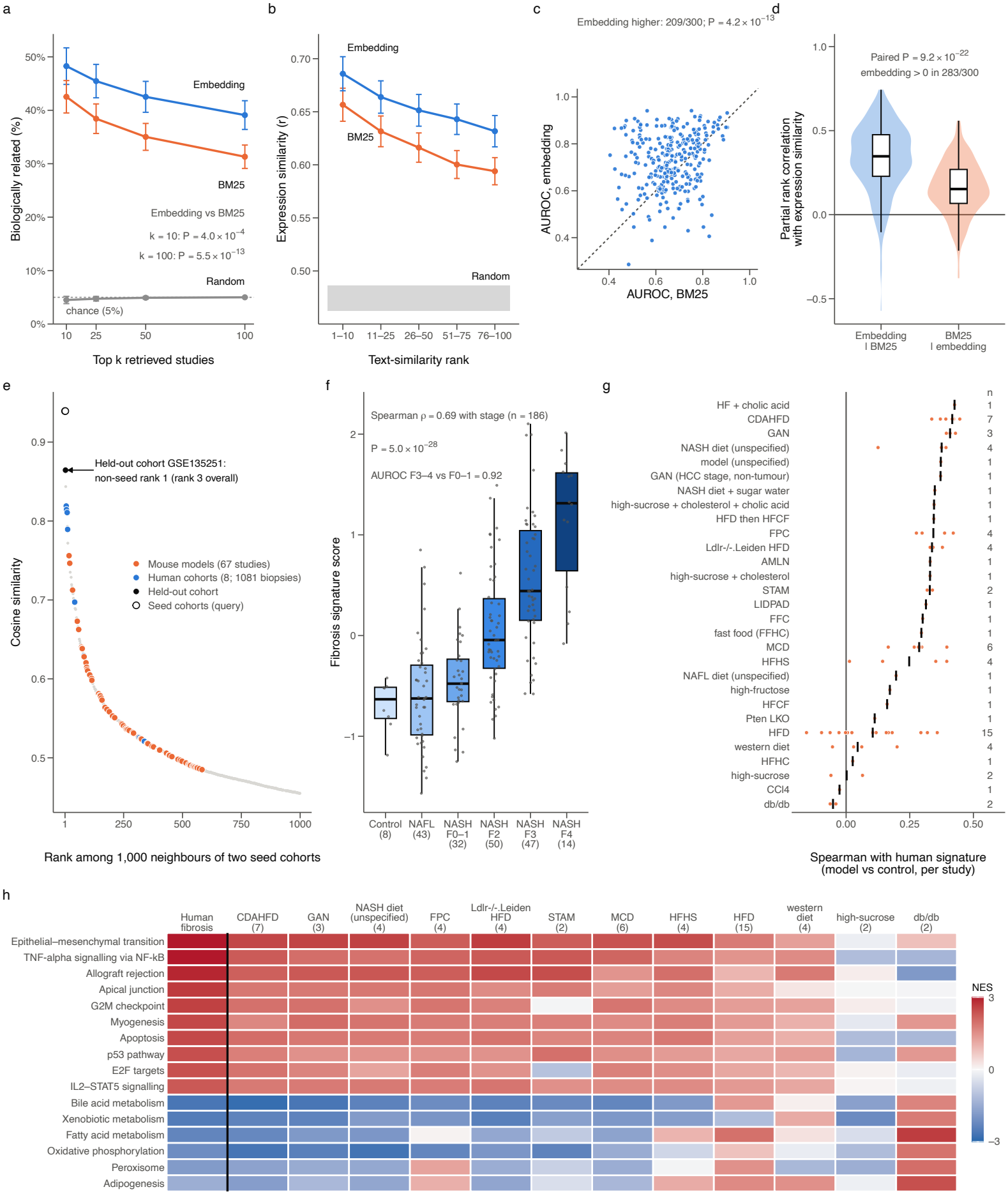
Embedding-based search finds biologically related datasets. **a–d**. Benchmark of 300 randomly drawn human bulk RNA-seq queries from GEO, each with 100 candidate datasets from Seqout’s embedding neighbours, BM25 keyword search or random selection. Candidates sharing samples, a parent project (SuperSeries), a publication or a contributor with the query are excluded. A candidate is “biologically related” when its expression similarity to the query (ARCHS4) exceeds the 95^th^ percentile of the query’s random candidates. **a**. Percentage of the top *k* candidates that are “biologically related”; mean and 95% confidence interval across queries. Dashed line marks the 5% expected-by-chance threshold. **b**. Expression similarity by retrieval rank; per-query means, then mean and 95% confidence interval across queries. Grey band indicates random candidates. **c**. Per-query area under the receiver operating characteristic curve (AUROC) for separating related from unrelated candidates by embedding cosine similarity and by BM25 score; dashed line indicates equal performance. **d**. Partial rank correlation of each text score with expression similarity, controlling for the other score; one value per query. Embedding | BM25, embedding cosine similarity controlling for BM25 score, and vice versa. **e–h**. Application to fatty liver disease. **e**. The 651 human or mouse GEO series among the 1,000 nearest to the mean embedding of two human non-alcoholic fatty liver disease (NAFLD) seed cohorts (open circles), ranked by cosine similarity. Coloured points mark the datasets used in **f**–**h. f**. Fibrosis score from the human meta-signature (8 retrieved cohorts from 10 GEO series, 1,081 biopsies; seeds not included) across the 194 ARCHS4-quantified biopsies of the held-out cohort *GSE135251* (of 216 deposited in GEO), by histological group (NAFL, non-alcoholic fatty liver, steatosis without steatohepatitis; NASH, non-alcoholic steatohepatitis, by fibrosis stage F0–F4; labels are from the original study). Numbers of biopsies are indicated in parentheses. Spearman *ρ* and AUROC are evaluated across the *n* = 186 NAFLD biopsies (excluding the 8 controls). **g**. Agreement between each retrieved mouse model and the human fibrosis gene signature: Spearman correlation of the model-versus-control test statistics with the human meta-analysis statistics across one-to-one orthologues (74 comparisons, 67 studies). *n* column indicates number of comparisons. Model types are ordered by their median. CDAHFD, choline-deficient, L-amino-acid-defined, high-fat diet; GAN, Gubra–Amylin NASH diet; AMLN, Amylin liver NASH diet; FPC, fructose, palmitate and cholesterol diet; MCD, methionine- and choline-deficient diet; STAM, Stelic animal model (neonatal streptozotocin with high-fat diet); HFD and HF, high-fat diet; HFHS, high-fat, high-sucrose diet; HFCF, high-fat, cholesterol and fructose diet; HFHC, high-fat, high-calorie fructose diet; FFC, a diet high in fat, fructose and cholesterol; FFHC, fast-food diet (labelled FFHC by the original study); LIDPAD, liver disease progression aggravation diet; *Pten* LKO, liver-specific *Pten* knockout; *Ldlr*^*−/−*^.Leiden, low-density lipoprotein receptor-deficient Leiden mice; db/db, leptin receptor-deficient mice; CCl_4_, carbon tetrachloride. **h**. Hallmark gene sets enriched in the human fibrosis signature (preranked gene set enrichment analysis, GSEA; the 10 most enriched upregulated and all 6 downregulated sets at false discovery rate (FDR) *<* 0.05) and their enrichment in each mouse model type with at least two comparisons (median NES, normalised enrichment score, over comparisons; numbers of comparisons are indicated in parentheses), ordered left to right as in **g**. Model types with a single comparison are not shown. NES limited to *±*3 for display. All *P* values are from two-sided paired Wilcoxon signed-rank tests across queries (**a, c, d**) or Spearman correlation (**f**).

Finally, we asked whether embeddings capture biological signal beyond what is explained by keyword overlap. We computed the partial rank correlation between cosine similarity and expression similarity while controlling for BM25 score. Cosine similarity retained a positive association with expression similarity in 283 of 300 queries (median partial correlation 0.35). BM25 score also retained a positive association in 255 of 300 queries after controlling for cosine similarity (median 0.15; Fig. 3d). The two scores therefore carry partly independent information about expression similarity, with the embedding-based approach carrying the stronger association.

### Embedding retrieval assembles human and mouse MASH cohorts

We further evaluated whether embedding-based retrieval could assemble relevant human cohorts and mouse models for studying fibrosis in metabolic dysfunction-associated steatohepatitis (MASH). Although mouse models are central to MASH drug development, their fidelity to human disease varies substantially across dietary regimens and genetic backgrounds [44]. We aimed to derive a human fibrosis gene signature from public cohorts, validate it in an independent cohort, and assess its concordance with mouse models, using a single embedding query to identify relevant datasets. We averaged the embeddings of two human non-alcoholic fatty liver disease (NAFLD) liver RNA-seq studies (*GSE126848* [45] and *GSE130970* [46]; hereafter, the seed studies) and retrieved the 1,000 nearest GEO studies, of which we retained the 651 human or mouse studies. The large cohort *GSE135251* [47] (216 deposited biopsies spanning fibrosis stages F0–F4, of which 194, comprising 186 NAFLD biopsies and 8 controls, were quantified in ARCHS4) was held out from signature development for independent validation. After filtering the retained studies by tissue and study design, and requiring fibrosis staging for human studies (Methods), we obtained eight human liver cohorts (sets of series derived from the same publication; the seed studies and the held-out cohort not included) and 67 mouse MASH studies (Fig. 3e).

We used the retrieved human cohorts to derive a fibrosis gene signature. Within each cohort, we identified genes whose expression was associated with fibrosis stage, adjusting for sex and sequencing batch, and combined gene-level estimates using random-effects meta-analysis. We excluded the two seed studies to ensure the gene signature was derived exclusively from the retrieved cohorts. We defined the signature using the 100 most significantly increased and 100 most significantly decreased genes, scoring each sample as the difference between the mean expression of these two gene sets. Across the 186 NAFLD biopsies of the held-out cohort (excluding the 8 controls), the signature score increased with fibrosis stage and distinguished advanced (F3–F4; *n* = 61) from mild (F0–F1; *n* = 75) fibrosis (Fig. 3f; Spearman *ρ* = 0.69, AUROC 0.92). To test whether this performance depended on the specific identified gene set, we evaluated 2,000 random signatures of 200 genes (100 assigned positive and 100 negative weight). None of the random signatures matched the observed correlation or discrimination (95^th^ percentiles *ρ* = 0.23 and AUROC 0.65; maxima *ρ* = 0.46 and AUROC 0.81; one-sided empirical *P* = 0.0005 for both; Methods). As fibrosis and disease activity can be confounded in NAFLD, we next asked whether the signature merely reflected disease activity. After controlling for the NAFLD activity score (NAS), the signature remained strongly associated with fibrosis stage (partial *ρ* = 0.59, 95% confidence interval (CI) 0.47 to 0.69; Methods), indicating that it captures fibrosis beyond inflammatory activity.

The 67 retrieved mouse studies yielded 74 disease-versus-control comparisons, covering 29 model types, predominantly diet-induced models (Fig. 3g). We assessed concordance with human fibrosis by correlating gene expression changes in each mouse comparison with those associated with human fibrosis. Among model types with at least two comparisons, the choline-deficient, L-amino-acid-defined, high-fat diet (CDAHFD) and the Gubra–Amylin NASH (GAN) diet showed the strongest concordance (median Spearman correlations 0.42 and 0.41), whereas high-fat diet (0.11), western diet (0.05), high-sucrose diet (0.00) and the genetically obese db/db model (*−*0.05) showed the weakest. One single-comparison model, high-fat diet with cholic acid, ranked highest (0.43) but was represented by only one study.

Pathway analysis showed that fibrosis in humans was associated with increased epithelial-mesenchymal transition, TNF-*α*/NF-*κ*B signalling, immune activation, cell-cycle programmes and apoptosis, alongside reduced bile acid, xenobiotic and fatty acid metabolism, and oxidative phosphorylation (Fig. 3h). The best-matching mouse models reproduced both trends, whereas high-sucrose and db/db models failed to capture key inflammatory and fibrotic programmes. In contrast to the reduced lipid metabolism of human fibrosis, the db/db model and high-fat diet showed increased fatty acid metabolism and adipogenesis, and western diet increased adipogenesis. These results, which recapitulate major axes of mouse-to-human concordance established by multi-centre benchmarking [44], demonstrate how embedding-based retrieval can assemble cross-species datasets for independent validation of a human disease signature.

### Harmonised sample metadata enable structured cohort queries

A major challenge in querying biological samples across repositories and datasets is the heterogeneity and incompleteness of sample metadata. Repositories have only partial control over the additional metadata fields submitted by users, and a substantial proportion of sample annotations are provided using submitter-defined fields and terminologies. Consequently, semantically equivalent attributes are represented using different field names, vocabularies, and levels of granularity in different datasets and repositories. This heterogeneity makes it difficult to construct comprehensive queries that retrieve samples consistently across datasets, particularly when the relevant information is distributed across different metadata schemas. For example, a user interested in creating a cohort of all healthy liver tissues from public data would want to query all databases where *tissue*=*‘liver’* and *disease*=*NULL*, but this remains largely unsupported because not all datasets have tissue and disease attributes present or populated with the correct values.

To address this challenge, we developed a metadata harmonisation (‘enrichment’) pipeline, assisted by large language models (LLMs), that maps heterogeneous sample metadata to a common schema and controlled vocabulary (Fig. 4a). The target schema comprises 15 attributes: tissue, cell type, cell line, developmental stage, disease, phenotype, sample type, assay, assay category, treatment, genetic modification, age, sex, ethnicity, and strain. For each target attribute, we first identify potentially relevant metadata fields using a combination of embedding-based similarity and fuzzy (approximate string) matching. These candidate fields, together with contextual information about the dataset, including its title, summary, and overall experimental design, are then provided to an LLM specialised for the corresponding target attribute. The LLM uses this information to infer the value of the target attribute while preferentially using user-submitted values when available (Methods). The resulting values are subsequently mapped to ontology terms using exact or partial matching. Assays are matched to EFO, tissues and developmental stages to Uberon, diseases to Mondo, and cell types to the Cell Ontology, enabling standardised case-control cohort retrieval via *SampleSearch* in Seqout (Fig. 4b; Methods).

**Figure 4.**
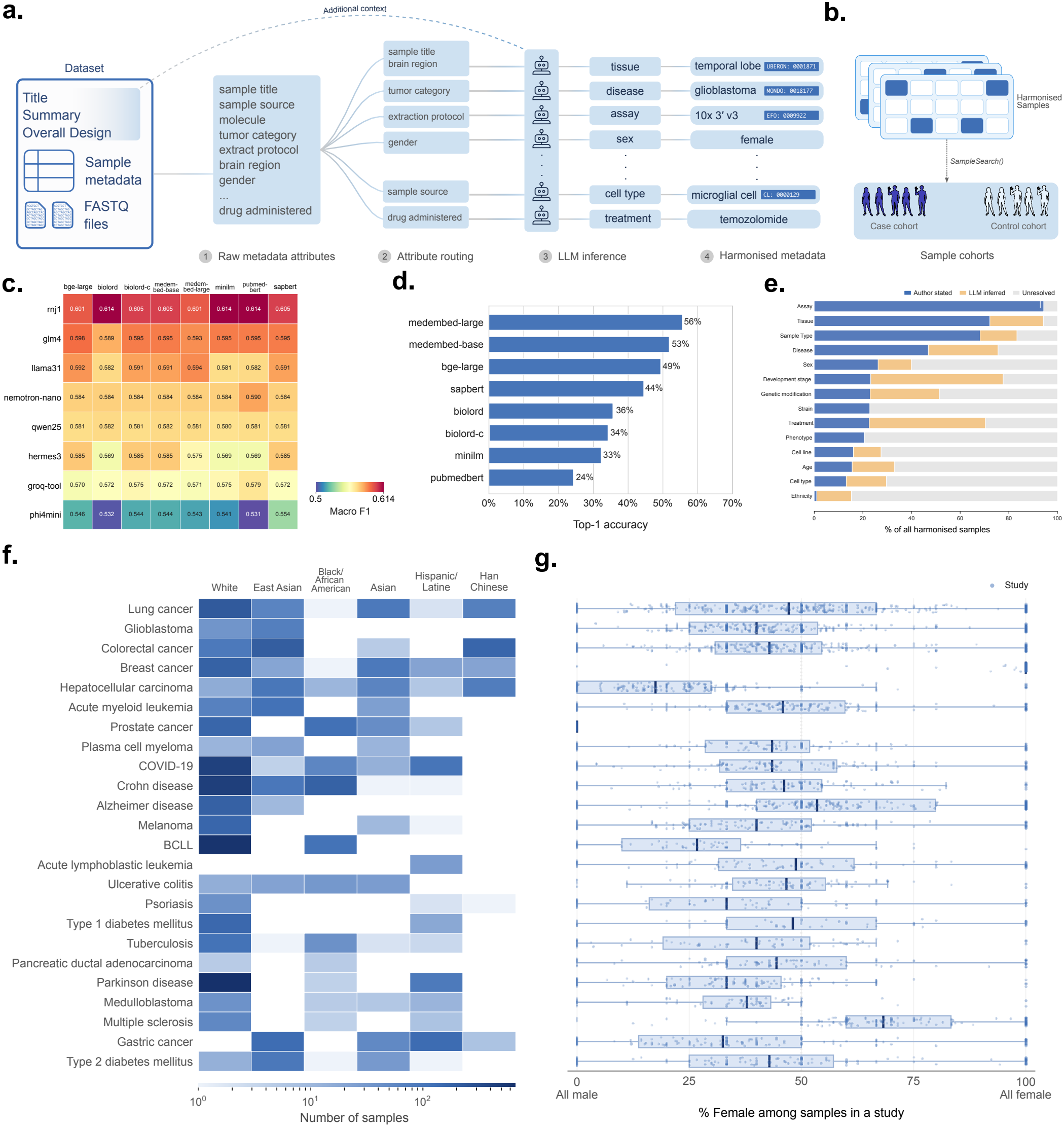
Seqout harmonises heterogeneous sample metadata into a fixed schema of ontology-linked values. **a**. Sample metadata are harmonised in four steps: (1) the raw metadata attributes of a sample are taken as input and (2) routed to the target attributes they may inform; (3) an LLM for each target attribute infers its value, with the dataset title, summary and overall design as additional context; and (4) the values are mapped to ontology terms to generate harmonised metadata in a fixed schema. This enables sample-level standardised retrieval across datasets regardless of the original user-submitted annotations. **b**. Harmonised sample metadata can be used to create case-control cohorts via Seqout’s *SampleSearch* routine. **c**. Macro F1 of 64 combinations of eight LLMs (rows) and eight embedding models (columns) (Supplementary Table S1) on 50 ChIP-Atlas studies (Supplementary Table S2; see Methods). Macro F1 is the mean of the tissue, disease and cell-line F1; rows are ordered by their median. **d**. Top-1 accuracy of each embedding model in assigning 97 manually curated metadata column names (Supplementary Table S4) to their harmonisation field. **e**. Provenance of harmonised attribute values for 14 target attributes (all except assay category, which is derived from the harmonised assay). For each attribute, bars partition all 16,643,883 harmonised sample records by the origin of their value. Author stated (blue): the value was extracted from a metadata field supplied by the submitter. LLM inferred (amber): no corresponding submitter field existed, and the value was derived from free-text descriptions by the large language model or, for cell lines, supplied by Cellosaurus. For ethnicity, all values in amber come from Cellosaurus. Unresolved (grey): no value could be assigned. **f–g**. Both panels cover the 24 most frequently studied disease terms in the harmonised metadata, ordered by frequency. They include only human samples, and exclude cell-line samples. BCLL is short for B-cell chronic lymphocytic leukaemia. **f**. Number of samples for each combination of disease and reported ethnicity (colour, log scale). Blank cells indicate no samples. The six most frequently reported population categories are shown, after grouping synonymous labels. **g**. Distribution of the female proportion of samples within each study, by disease. Each point is a study–disease pair (total of 3,739 study–disease pairs spanning 117,952 samples). Box plots show the median and interquartile range across studies.

We evaluated combinations of eight embedding models and eight LLMs (Supplementary Table S1) against curated reference annotations for 50 ChIP-Atlas [48] studies (Fig. 4c; Supplementary Table S2; Methods). As ChIP-Atlas provides reference annotations only for tissue, disease, and cell line among our target attributes (3 out of 15; Discussion), our evaluation was restricted to these three attributes. We considered only openly licensed LLMs with fewer than 10 billion parameters that could be deployed on a single workstation GPU. We scored each combination by its *macro F1*, which is the mean of its tissue, disease and cell-line F1 scores (F1 is the harmonic mean of precision and recall). Each of the three attributes thus has equal weight in the score, and a high macro F1 requires correct annotations for all three attributes (Methods). `rnj-1` [49] achieved the highest macro F1 with every embedding model (0.60–0.61), ahead of `glm4` (0.59–0.60), although the eight LLMs differed only modestly (0.53–0.61 overall). No single LLM was best on every attribute: `nemotron-nano` and `rnj-1` led on disease (F1 of 0.78–0.80, peaking at 0.803 for `nemotron-nano` versus 0.797 for `rnj-1`), whereas `llama-3.1` and `hermes3` were strongest on cell line (0.54–0.55 compared with 0.35–0.36 for `rnj-1`), and tissue scores were similar among the leading models (Supplementary Table S3). Because ground-truth reference annotations are lacking for the remaining 12 attributes (see Discussion), we selected `rnj-1` for full-scale harmonisation based on its leading macro F1 across these three benchmarked attributes.

We independently evaluated the embedding models on their ability to match metadata column names to the corresponding harmonised attributes (Supplementary Table S4). Fig. 4d reports the proportion of correctly identified columns for each model, with `medembed-large` achieving the highest accuracy (56%). Accordingly, the harmonised sample dataset released with this paper was generated using `rnj-1` and `medembed-large` for LLM inference and metadata field identification, respectively. However, the pipeline is model-agnostic and supports alternative combinations of LLMs and embedding models, allowing users to select models suited to their computational resources and specific use cases.

In total, Seqout provides harmonised ‘enriched’ metadata for 16,643,883 samples from 484,969 datasets (including 8,166,618 human samples), of which 16,198,211 are assigned to one of 29,146 organisms (Supplementary Fig. S3b), across diverse tissues and assay types (Supplementary Fig. S3c). Among enriched samples, 98.3% have at least one attribute linked to an ontology term.

Seqout enriches metadata using the following hierarchy: (i) a value taken directly from a submitter field that exactly matches the attribute (for example, an explicit *assay* column) or is matched to it by fuzzy matching or embedding similarity; (ii) LLM extraction (inference) from the matched submitter fields; (iii) LLM inference from the free-text description, sample title and source name, together with the study context, when no field matches or the primary extraction returns no valid value; and (iv) for samples whose cell line resolves to a Cellosaurus entry, the cell line’s sex, disease, organism and sample type, which override earlier values, and its age and population, which fill missing values (Methods). At each step, Seqout also stores the provenance information about how each enrichment value was derived. We observe that the provenance of harmonised attributes varies substantially. For example, across all harmonised samples, the proportion derived from submitter-provided metadata ranges from 94.4% for assay to 1.0% for ethnicity (Fig. 4e). This variation reflects the differing extent to which sample characteristics can be recovered directly from submitted metadata, rather than requiring LLM-based inference or Cellosaurus lookup.

The harmonised representation of sample metadata enables consistent queries across datasets and repositories, regardless of differences in submitter-specific schemas and terminology (Fig. 4b). We used this capability to retrieve samples by disease, exclude cell-line-derived samples, and examine demographic characteristics across studies. Examining samples associated with the 24 most frequently studied diseases revealed substantial gaps in demographic reporting. Only 2.8% of samples (8,853 of 320,601) had an ethnicity label. We took these labels from submitter-provided fields and grouped synonymous terms (for example, ‘Caucasian’, ‘European’ and ‘White’ as White), leaving out mixed or unspecified labels. Categories follow the submitters’ wording and can overlap (for example, Asian and Han Chinese). Of the labelled samples, 43% were White, while Black/African American and Hispanic/Latine samples were present in only 14 and 16 of the 24 diseases, respectively (Fig. 4f).

We further examined how the female proportion of samples varies across and within studies of the same disease (Fig. 4g). Across 3,739 study–disease pairs comprising 117,952 samples, sex composition was both skewed and highly variable. Setting aside breast and prostate cancer, which are effectively sex-specific, 20 of the remaining 22 diseases had a median female proportion below 50% (median across diseases 43.2%). Among these 22 diseases, only multiple sclerosis (68.3%) and Alzheimer disease (53.5%) showed a female majority. The male skew was most pronounced for hepatocellular carcinoma (median 17.5%), chronic lymphocytic leukaemia (26.7%), gastric cancer (32.5%), psoriasis (33.3%) and Parkinson disease (33.3%). Harmonised ‘enriched’ metadata thus provide a foundation for cross-study analyses by enabling the retrieval and integration of samples based on shared characteristics, irrespective of their source dataset or repository.

### Read-derived annotations verify and complete sample metadata

The reliability of downstream meta-analyses using public sequencing datasets depends on the completeness and accuracy of submitted metadata. For example, case-control analyses must account for covariates such as biological sex and sequencing batch. Yet, among the 16,643,883 harmonised sample records, only 4,370,542 (26.3%) carry a sex explicitly reported by the submitter (Fig. 4e). A further 2,183,685 (13.1%) inherit sex from their annotated cell line, while the remaining 10,089,656 (60.6%) have no sex annotation. Missing sex annotations exclude samples from sex-stratified analyses, while incorrect annotations can add noise to case-control studies.

In single-cell studies, accounting for technical and biological covariates is particularly important when comparing variation within individual cell types between cases and controls. Technical factors such as library chemistry and whether the input material consists of whole cells or nuclei have substantial effects on single-cell measurements [50, 51]. Successive versions of the same droplet chemistry, for example, differ in the number of molecules detected per cell, while single-nucleus profiling alters both the observed cell-type composition and the fraction of reads originating from unspliced transcripts. Reuse of single-cell datasets is often constrained by the unavailability of gene count matrices. For example, of the 13,384 studies whose reads Seqout identified as single-cell, 22.8% (3,046) have no processed count matrix (3,042 with only sequencing reads indexed and 4 without indexed read or matrix links; Supplementary Fig. S7a). We found the deposited single-cell matrices have varied formats (a study may provide several): Matrix Market (52.2%), delimited text tables (25.2%), 10x HDF5 (15.5%), Seurat [52] or other R objects (8.4%) and AnnData [53] (2.9%) (Supplementary Fig. S7b). While matrices are often deposited with the raw FASTQ reads, studies without a matrix are more common outside human and mouse, for example in pig and *Arabidopsis* (Supplementary Fig. S7c). However, generating count matrices from reads requires alignment tools to be configured with the appropriate sequencing chemistry (the lengths of the cell barcode and of the unique molecular identifier, UMI). Despite their importance, these characteristics are frequently missing from submitted metadata. Among 89,017 samples in the Seqout index whose sequencing reads unambiguously identified a 10x Chromium chemistry (excluding ambiguous chemistry ties), only 36,584 (41.1%) specified the chemistry version in their metadata. Similarly, of 90,365 samples whose reads indicated single-nucleus input, 76,608 (84.8%) made no mention of nuclei in their submitted metadata.

We reasoned that sequencing reads could provide an independent means of recovering characteristics such as sex and nuclear or cellular origin, even when they are absent or incorrectly reported in the metadata. Recently developed tools provide machine-readable representations of sequencing chemistry across different single-cell technologies, further motivating the recovery of this information directly from reads [54, 55]. Here, we developed a read-based annotation layer in Seqout, called ‘pentimento’, which acts as a metadata verifier and generator. In finished paintings, infrared or X-ray examination can reveal traces of an earlier composition that the artist later painted over. By analogy, sequencing reads can reveal biological and technical characteristics that are absent from, or obscured in, the submitted metadata. While recovering these characteristics usually requires downloading entire FASTQ files and aligning them to a reference, we found it to be impractical for the scale of public archives. We argued that a small sample of reads drawn from the FASTQ should have sufficient signal to recover the characteristics. We therefore developed *preflightx* [56], a tool that generates alignment-free read-level checks for the pentimento layer of Seqout. *Preflightx* infers six sample characteristics: species, biological sex, whether the library is bulk or single-cell, the single-cell sequencing chemistry, whether a single-cell library was generated from whole cells or nuclei, and which end of the transcripts the reads cover (Fig. 5a; Supplementary Fig. S8; Methods). Separately from *preflightx*, the pentimento layer also screens runs for microbial content using Logan unitigs [22], which are sequences assembled from the reads of a run wherever the assembly is unambiguous (Fig. 5b; detailed below). These read-derived characteristics are reported separately from the submitted metadata, allowing them to complement existing annotations and expose discrepancies.

**Figure 5.**
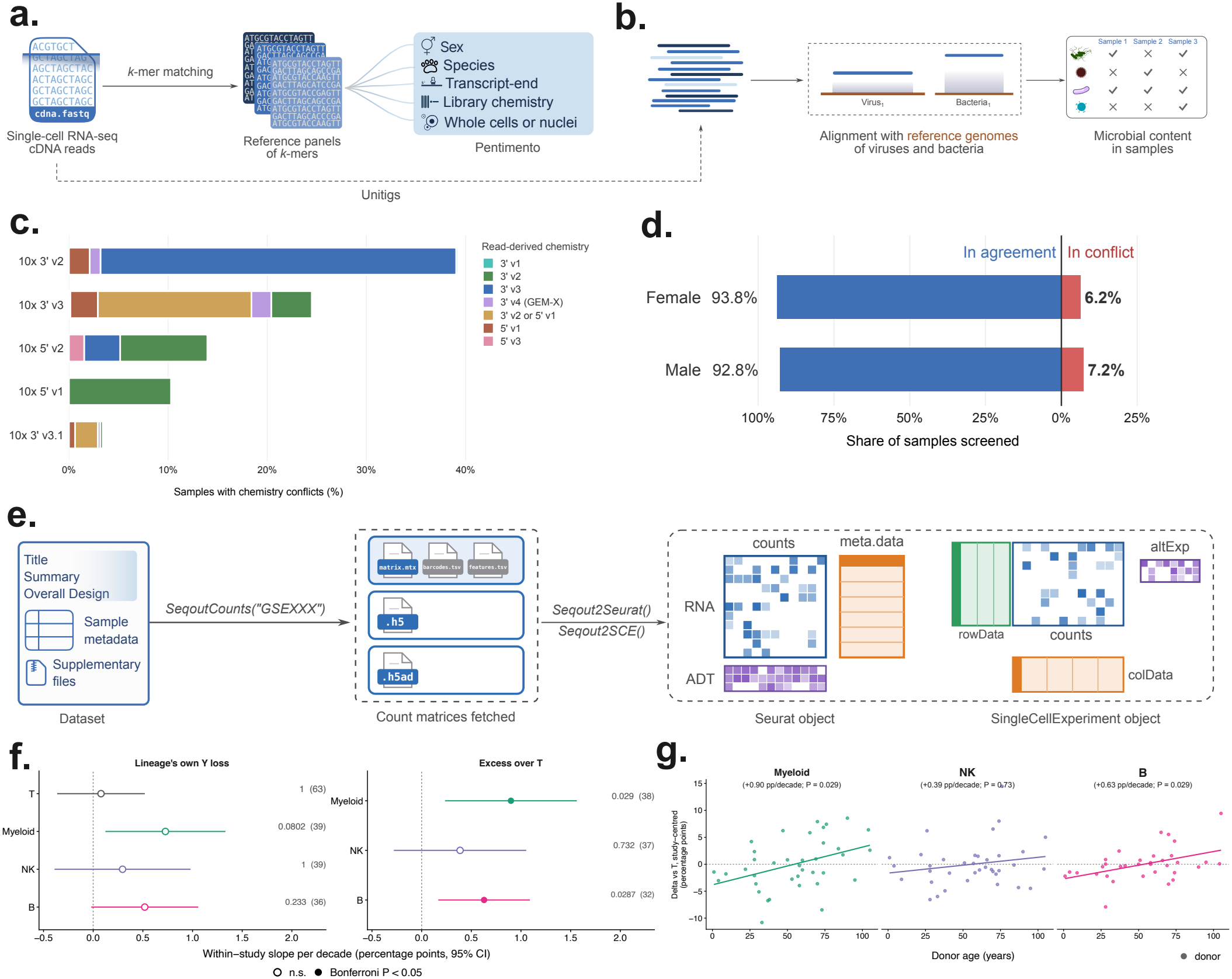
Read-derived sample characteristics and lineage-resolved loss of chromosome Y. **a**. For RNA-seq datasets with FASTQ reads submitted, Seqout infers six characteristics: sex, species, whether the library is bulk or single-cell, the library chemistry, whether a single-cell library was prepared from whole cells or nuclei, and the end of the transcript the reads cover (the panel shows the five inferred for single-cell libraries). It uses the read-length distribution, read-1 geometry, barcode whitelists and *k*-mer matching of cDNA reads against reference panels. **b**. Seqout screens runs for microbial content by aligning pre-assembled Logan unitigs [22] to reference genomes of viruses and bacteria. **c**. Single-cell samples whose harmonised 10x chemistry (rows) conflicts with the chemistry derived from the reads, as a percentage of the samples with that harmonised chemistry that received a read-derived 10x call. Colours show the read-derived chemistry. **d**. Agreement between the read-derived and the submitter-stated sex, for 60,376 screened samples that are not cell lines and whose sex was stated by the submitter, split by the stated sex. **e**. Through its R package, Seqout provides three methods (*SeqoutCounts, Seqout2Seurat* and *Seqout2SCE*) that allow users to retrieve count matrices directly from a dataset and convert them into standard formats simply by providing the dataset accession. **f**. Within-study slope per decade (95% CI) for each lineage’s own Y loss (left) and its excess over T cells from the same donor (right). Filled points indicate Bonferroni-adjusted *P <* 0.05. Numbers denote the *P* values, with the number of donors given in parentheses. **g**. Excess Y loss over T cells (centred within each study) against donor age in healthy male donors of all ages, for myeloid, NK and B cells. Lines show the within-study slope. ‘pp’ is percentage points.

We first evaluated pentimento’s ability to recover sequencing chemistry. Of 114,748 single-cell samples with pentimento, 37,858 carried both a harmonised 10x chemistry version and a read-derived 10x call (including ambiguous chemistry ties such as 3^*′*^ v2 or 5^*′*^ v1). The two agreed in 53.7% of samples. In a further 13.6%, the reads could not distinguish between closely related chemistry versions, such as 3^*′*^ v3 and 3^*′*^ v3.1, or 5^*′*^ v1 and 5^*′*^ v2. In the remaining 32.7% (12,366 samples across 1,821 studies), the read-derived and metadata-based calls disagreed, indicating potential misannotation in the submitted metadata or read-level ambiguity (Fig. 5c). Conflicts were most frequent among samples annotated as 3^*′*^ v2, most of which the reads identified as 3^*′*^ v3, followed by samples annotated as 3^*′*^ v3, whose reads most often matched the barcode whitelist (the list of valid cell barcodes for a chemistry) and read structure shared by 3^*′*^ v2 and 5^*′*^ v1. These discrepancies show that submitted chemistry annotations are not always reliable and that read-derived calls provide an independent means of identifying potentially incorrect assignments. We also assessed the ability to recover biological sex from sequencing reads. Pentimento inferred sex for 389,096 samples. Of these, 280,263 (72.0%) lacked a male or female annotation in the harmonised metadata, making the read-derived call their only available evidence of sex. The remaining 108,833 samples had both read-derived and metadata-based assignments. Among the 60,376 samples for which sex was explicitly stated by the submitter and that were not cell lines, the read-derived call agreed with the submitted annotation in 93.2% of cases (56,288), while 6.8% (4,088) disagreed (Fig. 5d). Thus, the pentimento layer provides read-derived sex annotations for otherwise unannotated samples while also identifying discrepancies in existing metadata.

### Public blood cohorts recover lineage-specific Y loss

Mosaic loss of chromosome Y (LOY), in which only a fraction of cells lose the chromosome, is the most common clonal alteration in the circulating blood cells of men, and has been associated with shorter survival and increased cancer risk [57, 58]. Previous studies have shown that its frequency varies between immune cell types [59], suggesting that public single-cell data could be used to study LOY at lineage resolution across many donors. However, such an analysis depends on correctly identifying male donors. Among the blood samples with unambiguous sex calls that we analysed, the harmonised metadata recorded sex for only 176 of 390 samples (45%). We therefore asked whether a cohort assembled with Seqout and its pentimento-enriched metadata could recover lineage-specific LOY from deposited datasets.

We queried Seqout for human blood, bone marrow, spleen and haematopoietic samples and excluded cell lines, Cellosaurus-inherited annotations, transplant recipients, non-transcriptomic libraries and low-cell or unfiltered barcode matrices, obtaining a cohort of 10,389 samples from 973 studies (Methods). Since downloading all matrices across the full cohort is prohibitive, we scored a 402-sample subset (passing cell-level quality control; 56 studies) prioritising samples with a recorded age: 337 had a harmonised age (261 with an exact submitter-reported age and 76 with age ranges or non-exact age text) and 65 unaged samples were carried over from earlier age-independent scoring passes (Methods). We retrieved each sample’s count matrix using the Seqout R package (Methods). Both the R and Python packages for Seqout streamline the analysis of any publicly available count data. In R, `SeqoutCounts`, `Seqout2Seurat` and `Seqout2SCE` can load any GEO single-cell or bulk RNA-seq dataset as a matrix, a Seurat [52] or a SingleCellExperiment [60] object. Similarly, in Python, `SeqoutListCounts` followed by the `anndata()` method loads it as an AnnData [53] object. These functions also ‘attach’ the metadata to the corresponding objects (Fig. 5e).

We first called sex from *XIST* and Y-chromosome expression in each count matrix, independently of the read-derived call from the FASTQ reads (Methods). This approach relies on the fact that females have high *XIST* expression and low or no expression of Y-chromosome genes. Of the 402 scored samples, 199 were called male and 191 female (390 samples across 53 studies); the remaining 12 samples gave ambiguous calls (9 expressing both *XIST* and Y-chromosome genes above threshold and 3 below both thresholds) and were excluded from all subsequent analyses. We also provide an R package, *SexSeek*, that generalises this marker-based approach (Methods). Expression-derived sex agreed with read-derived sex in all 87 samples with both calls, whereas it disagreed with the harmonised metadata for 12 of 176 samples. In all four discordant samples that also had a read-derived call, the reads agreed with expression rather than metadata. We therefore used expression-derived sex for all subsequent analyses (390 samples; 199 male and 191 female).

To measure LOY, we counted, for each donor and lineage, the fraction of cells that had no Y-chromosome transcripts. Some cells show no Y transcripts only because of dropout (transcripts that are present but not captured), so we subtracted the dropout expected at matched expression levels (Methods). We report two values for each lineage. The first is its ‘own Y loss’. The second is its ‘excess Y loss’ over T cells from the same donor; this comparison removes donor and library effects. Because LOY accumulates with age [57], we tested both readouts against donor age in healthy male donors, fitting a within-study slope so that differences between studies do not influence the trend (Methods). Own Y loss showed positive point estimates with age in myeloid (+0.73 percentage points (pp) per decade), B (+0.52 pp) and natural killer (NK) cells (+0.30 pp) compared with T cells (+0.08 pp), although none of the individual-lineage slopes reached significance after Bonferroni correction (Fig. 5f). Relative to T cells from the same donor, excess Y loss increased with age in myeloid cells (+0.90 pp per decade, 95% CI 0.24–1.56; Bonferroni *P* = 0.029; 38 donors, 8 studies) and B cells (+0.63 pp, 0.17–1.09; *P* = 0.029; 32 donors, 7 studies), but not in NK cells (+0.39 pp, *−*0.28 to 1.05; *P* = 0.73; 37 donors, 9 studies; Fig. 5f, g). Restricting to adults aged 18 years or older (Methods) yielded a steeper excess-Y-loss slope in myeloid cells (+1.15 pp per decade, 95% CI 0.27–2.04; Bonferroni *P* = 0.039; 35 donors, 8 studies), whereas the B-cell trend did not remain significant after correction (+0.78 pp, 0.13–1.42; *P* = 0.062; 29 donors, 7 studies) and NK cells remained non-significant (+0.56 pp, *−*0.35 to 1.47; *P* = 0.64; 34 donors, 9 studies). Library size artefacts are unlikely to cause the trend given the T-cell slope is close to 0 (+0.08 pp across all ages; +0.14 pp in adults). Our analysis here demonstrates that a cohort assembled with Seqout recovers age-associated LOY in myeloid cells, and in B cells when all ages are included, from public data generated for other purposes.

### Read-level checks separate microbial signals from artefacts

Public sequencing data are being increasingly reused to answer questions beyond the scope of the original studies. However, the presence of unrecorded and ‘latent’ organisms can introduce both biological and technical variation that can confound downstream analyses. For example, *Mycoplasma* contamination affects one in ten rodent and primate datasets deposited on GEO [61] and is known to affect the expression of host genes. In the absence of systematic quantification of such contaminants, comparative analysis across pooled datasets can conflate this “technical variation” with biological heterogeneity. This challenge extends well beyond cell culture, as sequences from unexpected species are present in public datasets [24]. Extraction kits can also introduce bacterial DNA into samples with low biomass [62].

In contrast, these “foreign” (unmapped) reads also present an untapped opportunity to discover novel biology. For example, unbiased reanalysis of public sequencing data has enabled identification of previously uncharacterised RNA viruses [63] and detection of the reactivation of human herpesvirus 6 in chimeric antigen receptor (CAR) T-cell products [64]. Viral reads can also be resolved to individual cells, where their presence can be related to host gene expression [65]. Sequence search can reveal discrepancies between sample labels and their underlying biological content. For example, Malva detected SARS-CoV-2-positive cells in lung samples labelled as healthy, tracing them to an *in vitro*-infected cell line [23]. However, non-target organisms are rarely documented by submitters and are also not captured by standard experimental metadata. Thus, latent signals, which can represent both confounders and avenues for discovery, remain largely uncharacterised in standard analytical workflows.

We argued that our pentimento layer could be extended to detect microorganism and contaminant sequences in raw sequencing data. In the pentimento data layer, Seqout also catalogues microbial content by aligning pre-assembled run unitigs from Logan [22] against reference genomes of microorganisms, including bacteria and viruses. The pentimento layer covers 488,931 measurable sequencing runs (*≥* 100,000 reads) from 367,688 samples and 15,028 studies in our initial microbial screen (Fig. 5b; Methods). Across non-cell-line human tissue samples, the organisms detected varied with the tissue sequenced (Fig. 6a). For example, we found SARS-CoV-2 was most frequent in kidney (0.26% of 3,842 screened samples) and lung (0.26% of 24,188), hepatitis B virus (HBV) in liver, the gut bacterium *Phocaeicola vulgatus* (formerly *Bacteroides vulgatus*) in colon, and *Fusobacterium nucleatum* in oesophagus and colon. By contrast, *Mycoplasma hyorhinis* was detected in every tissue shown and *Escherichia coli* in all but one. This pattern likely reflects culture and reagent contamination rather than infection. Across the broader multi-species screen, endogenous murine leukaemia virus (MLV) and mouse mammary tumour virus (MMTV) sequences were likewise common as host-genome background in mouse samples (Supplementary Fig. S9a), whereas the rare MLV hits in human tissues reflect retroviral vector or mouse-derived background.

**Figure 6.**
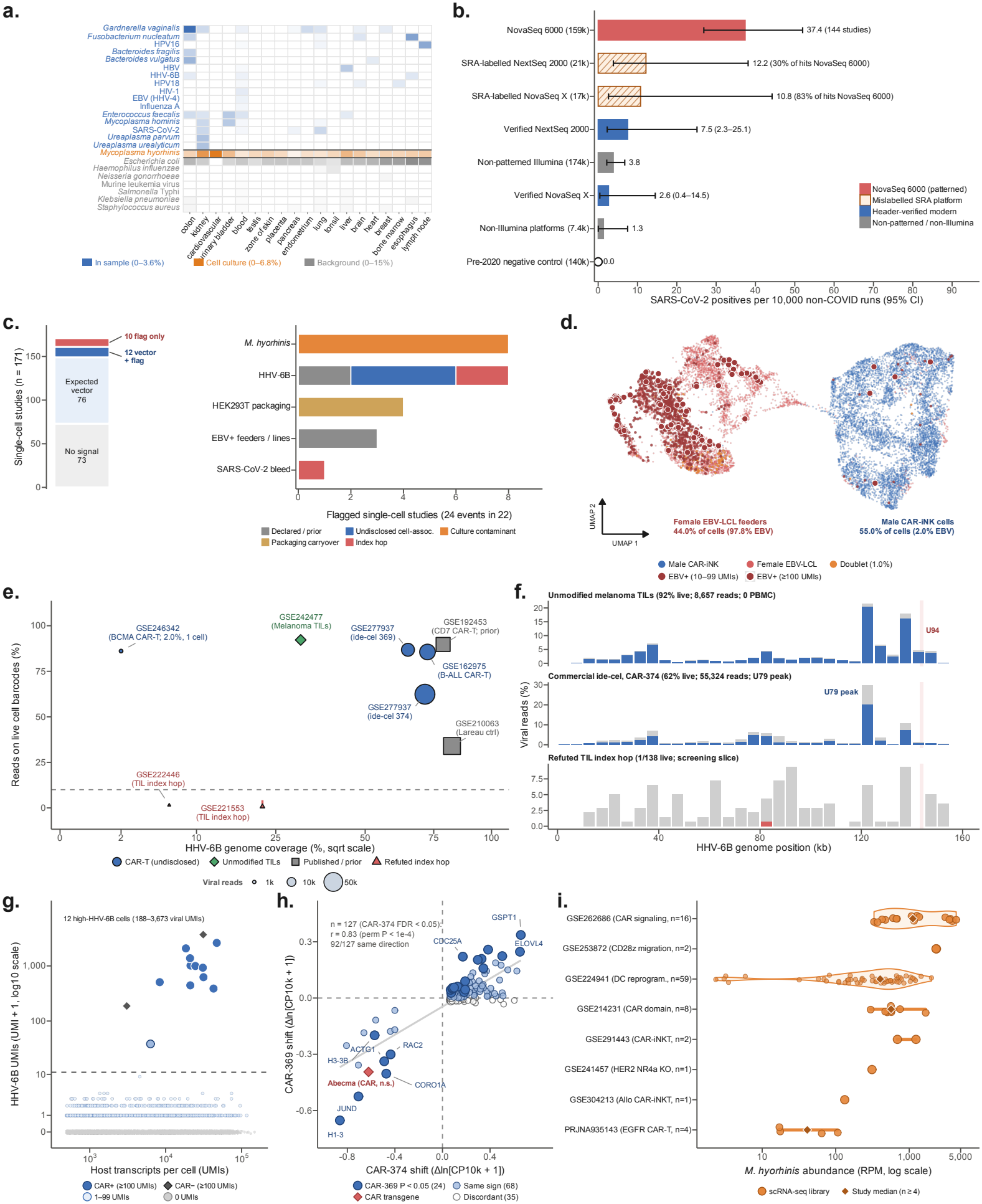
Cohort-scale microbial screening reveals viral activation and contamination in public human cell-therapy studies. **a**. Microbial and viral reads by human tissue. Each cell represents the percentage of non-cell-line human samples from a tissue (columns) that contain reads from a particular organism (rows). Organisms are grouped as present in the sample (blue), cell-culture contamination (orange) or detected at similar rates across unrelated tissues, consistent with reagent and host background (grey). Colour intensity is on a square-root scale within each group (group maxima in the key). A cell requires at least two contributing studies and a tissue at least 200 screened samples. *Bacteroides vulgatus* is now *Phocaeicola vulgatus*. **b**. Cross-sample viral bleed-through of SARS-CoV-2 across non-COVID runs post-2020 and pre-2020 (negative control) per 10,000 runs. Red bar indicates NovaSeq 6000; hatched orange indicates raw SRA instrument labels, inflated by misannotated NovaSeq 6000 runs (which account for 30% of the SRA-labelled NextSeq 2000 hits and 83% of the NovaSeq X hits). Error bars indicate 95% CI. Numbers of runs are in parentheses. **c**. Screening of human adoptive cell therapies and tumour-infiltrating lymphocyte (TIL) studies. Left: distribution of studies by whether they carried no signal, expected therapeutic vectors, a flagged microbe or both. Right: the 24 flagged events across 22 studies by organism and verification outcome (two studies carried both *M. hyorhinis* and HEK293T; validation controls in Supplementary Fig. S10). **d**. UMAP of 12,308 cells from two manufacturing lots of a male (*chrY* ^+^) CAR-iNK product expanded on irradiated female (*XIST* ^+^) EBV-transformed lymphoblastoid feeders (*GSE291599* [73]). Male CAR-iNK cells are in blue and female feeders are in light red. Doublets are indicated in orange. Dark red points indicate cells with at least 10 EBV UMIs and ringed points cells with at least 100 (sex and lineage controls in Supplementary Fig. S11a, b). **e**. HHV-6B genome coverage (square-root scale) against the percentage of viral reads with live cell barcodes across nine single-cell samples from eight studies; dashed line indicates the 10% live-barcode threshold. Marker shape and colour indicate the sample type and marker size the number of viral reads. **f**. Distribution of uniquely aligned HHV-6B reads in 5-kb bins across the viral genome for unmodified melanoma TILs (*GSE242477* [81]), commercial ide-cel CAR-374 (*GSE277937* [82]) and a TIL index-hop study (*GSE221553* [84], four pooled runs). Grey bars indicate all unique reads, coloured bars indicate live cell barcodes and pink shading indicates the *U94* latency locus. **g**. Distribution of HHV-6B UMIs and host cell UMIs across 9,116 live cells in CAR-374. The dashed line represents the maximum UMI observed across empty droplets. Blue circles show *Abecma* CAR-positive cells and grey diamonds show CAR-negative cells with at least 100 viral UMIs. **h**. Host gene expression shifts in HHV-6B-positive cells (*≥* 100 UMIs) compared with matched 0-UMI controls in CAR-369 (y axis) plotted against CAR-374 (x axis) for the 127 genes with FDR *<* 0.05 in CAR-374. Dark blue indicates genes differentially expressed with *P <* 0.05 in CAR-369; a lighter colour indicates genes with the same direction; open circles indicate genes with the opposite direction; a diamond indicates the CAR transgene. **i**. *Mycoplasma hyorhinis* abundance (reads per million, logarithmic scale) across the eight single-cell adoptive cell-therapy studies with a pentimento hit. Points show individual libraries; horizontal violins and diamonds show distributions and medians for studies with at least four libraries.

To assess how much of this microbial signal was reported in the original metadata, we searched the deposited records for every detected organism, including the positive sample’s metadata, study title, abstract, summary and design, other samples from the same study, and the title of any linked publication. We classified a detection as *declared* if the organism was explicitly named in any of these records, *implied* if it was not named but its presence could be inferred from the cell line or diagnosis (e.g., human papillomavirus 18 (HPV18) in HeLa), and *undeclared* otherwise. Of the 3,790 confirmed detections, 1,731 (45.7%) were undeclared, 1,292 (34.1%) were declared, and 767 (20.2%) were implied (Supplementary Fig. S9a, b; Supplementary Table S5). Undeclared detections occurred across 567 studies, with 22.7% of viral detections and 97.6% of cell-culture *Mycoplasma* detections being undeclared. Among individual viruses, we found SARS-CoV-2 was most often declared, with 76% of its detections originating from studies designed to investigate it. By contrast, 52.6% of HPV detections and 46.2% of respiratory syncytial virus detections were undeclared. As a temporal negative control, we used SARS-CoV-2, which should not be detected in samples from studies deposited prior to 2020. All 433 confirmed detections came from studies deposited after its emergence (Supplementary Fig. S9c).

We next asked if the catalogue of bacterial and viral reads in the pentimento layer indicated a real biological infection or mere contamination. Libraries sequenced on patterned flowcells, which hold DNA clusters in fixed nanowells (unlike non-patterned flowcells, where DNA clusters attach randomly across the surface), are more prone to ‘index hopping’, where a read from one sample is assigned to another sample because of a wrong barcode (index) [66, 67]. To separate these confounders systematically from genuine cell-associated signals, we built a verification framework across an expanded snapshot of 690,757 quantified runs from 21,817 studies in pentimento (Methods).

We first sought to quantify the contribution of ‘index hopping’ artefacts to unexpected viral detections. Building on our previous results, we used 465,598 post-2020 non-COVID runs alongside 140,381 pre-2020 negative controls to quantify how often pentimento detects SARS-CoV-2 reads in non-COVID runs across all species. We observed a pronounced elevation of SARS-CoV-2 bleed-through (reads assigned to the wrong sample) in non-COVID runs on patterned NovaSeq 6000 flowcells relative to non-patterned Illumina instruments (37.4 versus 3.8 positives per 10,000 runs; study-clustered adjusted odds ratio = 5.49, *P* = 5.9 *×* 10^*−*7^; Fig. 6b). Surprisingly, our analysis also revealed that libraries annotated on SRA as NextSeq 2000 or NovaSeq X had increased rates of detection (12.2 and 10.8 per 10,000, respectively). We used the raw FASTQ headers to verify the correctness of the SRA-annotated platform. Based on 153 runs, our analysis revealed that the high rates were confounded by misannotated NovaSeq 6000 runs, which accounted for 30% of NextSeq 2000 and 83% of NovaSeq X checked viral bleed hits. Correcting for instrument misannotation revealed that the rate of bleed-through on NextSeq 2000 was 7.5 per 10,000 (95% CI 2.3–25.1) and 2.6 per 10,000 on NovaSeq X (95% CI 0.4–14.5), closely matching non-patterned Illumina and non-Illumina platforms (1.3 per 10,000 [68]).

It is important to note that just the presence of a read flagged by Seqout’s pentimento layer is not sufficient to establish cellular infection in single-cell datasets. Given that droplet libraries have a distinct cellular barcode and UMI read (Read 1 or “R1”) and an associated transcript cDNA read (Read 2 or “R2”), distinct technical artefacts can drive the read-level characteristics as measured by pentimento. First, index-hopped reads from another single-cell library on the same sequencing flowcell can lead to microbial reads having a different “R1”, thereby not matching the library’s own cellular barcodes (typically *≤*2% random overlap between unrelated libraries sharing the 737,280-barcode 10x Genomics whitelist, and *<*0.2% on the 6.8M-barcode 3^*′*^ v3 whitelist). Second, paired-end reads from bulk or genomic libraries could align to R1 instead of R2. We reasoned that while pentimento provides an overview of microbial co-existence in assembled cohorts, to establish cellular infection, the microbial reads should primarily originate from the cDNA mate (*≤* 10% aligning to R1) and at least 10% of these should carry the expected cellular barcode of the library. We arrived at these cutoffs by benchmarking 30 training datasets (16 real viral or bacterial signals and 14 index-hop or R1 artefacts; Supplementary Fig. S10a). Across these training datasets, genuine signals showed *≤* 4.3% R1 alignment and *≥* 47% matching live cellular barcodes. We used a 10% cutoff on both metrics, which achieved 100% sensitivity and specificity (recovering all true signals and rejecting all artefacts) across 18 independent cohorts (Supplementary Fig. S10a). Our simulations across 5 to 500 microbial reads showed that the cutoff remained discriminative (AUROC above 0.95) even with just five reads when at least half of the microbial reads carried live barcodes, whereas ambient-rich signals (dominated by cell-free RNA) needed about 250 reads to reach a sensitivity of 0.95 (Supplementary Fig. S10a, b). We also masked synthetic vectors including the cytomegalovirus (CMV) promoter, the hepatitis B virus and woodchuck hepatitis virus post-transcriptional regulatory elements (HPRE and WPRE), lentiviral cis-elements, the adenovirus 5 (Ad5) E1A/B locus of HEK293 cells and the simian virus 40 (SV40) origin and poly(A) signal of plasmids to reduce false positives. Applying these filters eliminated 96.0% of raw vector false positives across vector-mimicking viruses and cleanly distinguished expected clinical Ad5f35 CAR-macrophage backbones (SRP553659 [69]) from HEK293T packaging-cell carryover (SRP456530 [70], GSE221411 [71]) and residual packaging debris (GSE263932 [72]; Supplementary Fig. S10c).

### Cell-therapy cohorts reveal HHV-6B and *Mycoplasma*

We next applied this framework to screen a cohort of 171 public human single-cell adoptive cell-therapy (ACT) studies queried using Seqout. In these datasets, immune cells such as CAR-T cells or CAR natural killer cells derived from induced pluripotent stem cells (CAR-iNK) are engineered or expanded *ex vivo* prior to infusion. Our cohort also included tumour-infiltrating lymphocytes (TILs) spanning both *ex vivo*-expanded products and primary tumour biopsies. Given that cell manufacturing in ACT involves viral transduction, feeder-cell co-culture and prolonged T-cell stimulation, these cultures are particularly vulnerable to microbial infection from latent viruses and cell contaminants. We screened the cohort for likely microbial infection in single cells. We flagged 24 events across 22 studies. Of the 171 studies, 14 (8.2%) carried 16 undisclosed microbial infections or contaminants: eight *M. hyorhinis*, four HEK293T carryover or packaging-debris signals, and four cell-associated human herpesvirus 6B (HHV-6B) detections (with two studies carrying both *M. hyorhinis* and HEK293T) (Fig. 6c).

To test if our framework recovers known cellular hosts, we focused on a co-culture dataset of male CAR-iNK cells expanded on irradiated *XIST* ^+^ (female) Epstein–Barr virus (EBV)-transformed feeders (GSE291599 [73]), which we quantified with STARsolo [74, 75]. Consistent with our expectations, we observed that 97.8% of retained-cell EBV UMIs localised to surviving female feeders compared with 2.0% in male CAR-iNK cells (Fig. 6d; Supplementary Fig. S11a, b).

We next focused on a betaherpesvirus, HHV-6B, a ubiquitous latent virus carried by most adults. It can be reactivated upon T-cell stimulation and has been linked to post-infusion encephalitis in CAR-T recipients [76, 77]. Recent single-cell studies have shown that latent HHV-6B can be reactivated in experimental CAR-T cultures, post-infusion blood and allogeneic CD7 CAR-T samples (GSE210063 and GSE192453 [64, 78]). Despite these observations, whether HHV-6B also undergoes lytic reactivation in primary tumour TILs or commercial pre-infusion CAR-T bags remains largely uncharacterised.

Here we used our ACT cohort to identify genuine HHV-6B reactivation in four different cases (Fig. 6e) that have not been previously identified: (1) pre-infusion B-cell acute lymphoblastic leukaemia (B-ALL) CAR-T plates (GSE162975 [79]); (2) a focal single-cell detection in day-30 post-infusion B-cell maturation antigen (BCMA) CAR-T bone marrow (GSE246342 [80]); (3) freshly isolated primary acral melanoma TILs sequenced on DNBSEQ (non-patterned) (GSE242477, MEL03 [81]; Supplementary Fig. S11c); and (4) two of the 38 screened pre-infusion commercial idecabtagene vicleucel (ide-cel, marketed as *Abecma*) products in GSE277937 [82] (CAR-374 and CAR-369). Using read-level transcriptome coverage, we confirmed that both the MEL03 TILs and the commercial ide-cel product CAR-374 have lytic transcription predominantly within cells with valid barcodes (92% in MEL03 and 62% in CAR-374; Fig. 6f). For both samples, we observed the highest coverage at the *U79* open reading frame (ORF) locus. In contrast, we noticed minimal expression at the canonical *U94* latency gene [83] (0.05–0.20% of uniquely mapped viral reads).

For a TIL index-hop study (GSE221553 [84]; four pooled runs), we observed scattered coverage across the genome, which is consistent with non-specific background. Only 1 out of 138 reads (0.7% pooled; maximum 4.2% in a single patient run) mapped to a cell with a live cell barcode. Although 14% of live cells in CAR-374 contained at least one HHV-6B UMI, these UMIs could reflect ambient viral RNA from lysed cells. To account for this, we used the maximum viral UMI count in empty droplets as an empirical cutoff (11 UMIs in CAR-374, Fig. 6g; 3 UMIs in CAR-369). Our analysis revealed that a majority (90.9–93.5%) of live-cell viral transcripts originated from just 12 high-expressing cells in CAR-374 and 14 in CAR-369 (*≥* 100 viral UMIs; Fig. 6g; Supplementary Fig. S11d), with all 23 high-expressing cells with paired T-cell receptor (*TRAV* –*TRBV*) calls showing unique clonotypes (Supplementary Fig. S11e).

We compared each of these high-viral-UMI cells with 20 control cells matched for host UMI count, *CD4* and CAR status. The effect sizes of genes that were differentially expressed in CAR-374 (false discovery rate (FDR) *<* 0.05) were highly correlated with the effect sizes in CAR-369 (Pearson *r* = 0.83; 92/127 in the same direction; 24 at nominal *P <* 0.05; Fig. 6h and Supplementary Fig. S11f). Downregulation of the *Abecma* CAR gene was not significant. Permutation-based pathway enrichment confirmed that the type-I interferon, actin cytoskeleton and nucleosome programmes were repressed in cells with high viral transcript counts in both patients (*P ≤* 0.021 with baseline matching; *P <* 0.041 with 5-marker matching; Supplementary Fig. S11g; Methods), and over-representation analysis of the 13 downregulated genes in CAR-374 independently confirmed actin-cytoskeleton and chromatin/nucleosome enrichment with no terms enriched among upregulated genes (Supplementary Fig. S11h). In contrast, co-expressed translational and ribosome gene sets (with a high variance inflation factor, a measure of co-expression) showed inflated enrichment; cytoplasmic translation was non-significant and ribosome biogenesis and rRNA processing did not replicate across the donors (Supplementary Fig. S11g).

*M. hyorhinis* abundance varied widely across libraries and experimental conditions in the eight single-cell ACT studies (Fig. 6i). To check whether these bacterial reads originate from intracellular infection or extracellular contamination, we compared the *M. hyorhinis*-positive samples with five clinical bacterial datasets (Methods). Unlike viral reactivation, bacterial UMIs predominantly localise outside intact human cells. Whereas 67–97% of HHV-6B and EBV UMIs localise within intact cells, most bacterial UMIs originate from extracellular bacterial clumps or ambient droplets: only 14–19% of *M. hyorhinis* UMIs and 7–25% of clinical bacterial UMIs (in five of six clinical profiles) fall within intact cells (Supplementary Fig. S12a, b). Even among intact cells, bacterial load varies across cell types. The apparent differential expression between bacteria-positive and bacteria-negative cells disappears once cells are matched within the same subcluster, dropping from 385 to 0 differentially expressed genes at FDR *<* 0.05 in clinical macrophages and to 0 in *M. hyorhinis*-contaminated T cells (Supplementary Fig. S12c–e; Methods).

### Viral screening uncovers a brain atlas library collision

The pentimento layer can capture library-level artefacts more broadly outside cell-therapy studies. For example, we examined a single-nucleus brain RNA-seq dataset profiled from an *APOE3* Christchurch homozygote (GSE206744 [85]), a female patient protected from Alzheimer’s disease for three decades beyond the expected age of onset. PET imaging in the original study showed atypical tau pathology predominantly affecting the occipital cortex relative to the frontal cortex and hippocampus. Single-nucleus profiling reported two *RORB*^+^ clusters (*RORB*^+^1, *n* = 819 nuclei; *RORB*^+^2, *n* = 474 nuclei) enriched in the less tau-affected frontal cortex and hippocampus with an unusual low-synaptic, neurodevelopmental profile (Supplementary Fig. S13a). Pentimento flagged an undeclared herpes simplex virus 1 (HSV-1) signal in this dataset. HSV-1 reactivation is known to be correlated with increased risk of Alzheimer’s disease [86]; however, as previously established, pentimento’s flags do not by themselves establish actual infection in live cells. To determine whether these reads reflected genuine infection, we carried out an expression and read-level analysis of all three brain regions. In the *RORB*^+^1/2 clusters, we found canonical photoreceptor genes including *OTX2, CRX* and *EYS* to be differentially expressed over other cortical excitatory neurons (Supplementary Fig. S13b). We also found higher expression of retinal progenitor genes such as *VSX2, SIX3, RAX* and *PAX6*, alongside downregulation of synaptic markers such as *SLC17A7* and *SNAP25*. Additionally, the *RORB*^+^1/2 clusters were depleted of female-specific *XIST* (Supplementary Fig. S13c), and contained 94 of the 98 nuclei carrying raw HSV-1 reads (90 of 555 *RORB*^+^ nuclei, or 16.2%, in the hippocampus and 4 of 700, or 0.6%, in the frontal cortex, versus zero of 38 occipital *RORB*^+^ nuclei; Supplementary Fig. S13d). Splitting the *RORB*^+^1 cluster by region revealed that retinal markers and *XIST* loss were restricted to the frontal cortex and hippocampus, whereas the 38 occipital *RORB*^+^ nuclei showed normal female *XIST* levels (Supplementary Fig. S13e). In the frontal cortex and hippocampal libraries, these foreign retinal nuclei accounted for 28.9% (700 of 2,422) and 25.2% (555 of 2,206) of total nuclei. These nuclei also had higher read depth (3.4–3.5*×*). We removed these 1,255 nuclei and obtained a total of 4,228 clean patient brain nuclei, including the 38 from the occipital *RORB*^+^ cluster (Supplementary Fig. S13f). Investigation of the raw reads confirmed that this contamination came from a single-index library collision with co-sequenced lab-infected retinal libraries. Both patient origin and endogenous infection can be ruled out, as the frontal cortex and hippocampal runs carried wild-type *APOE* R136 (`CGC`) reads (54.8% and 47.7%, versus 0.0% in occipital cortex) and the synthetic eGFP coding sequence of the recombinant HSV-1 strain *Patton-GFP-US11* [87] (99.7% and 99.4% breadth versus 7.6% in occipital cortex). In contrast, we observed trace Zika virus (`PRVABC59`) reads with the wrong Read 1 chemistry (95.5–100%) across all three runs, indicating lane-level index hopping rather than a direct index collision (Supplementary Fig. S13g; Methods). Thus, we believe the reported frontal cortex and hippocampal enrichment of *RORB*^+^ clusters is a sequencing collision artefact rather than a feature of *APOE3* Christchurch neuroprotection. More broadly, our analysis reveals that pentimento’s microbial layer acts as a first-pass check, flagging unexpected viral signals that can then be analysed further to separate biological signal from artefacts, enabling cleaner and more reliable reuse of public data.

## Discussion

Public sequencing archives were conceived as permanent records of individual studies. Their key value is that they enable a planetary-scale, longitudinal perturbation screen of biological systems across tissues, developmental stages, diseases, and species. In principle, with more than 40 million samples across different biological contexts and distributed across different archives, researchers should be able to assemble virtual cohorts at a scale that is not possible in a single study. In practice, however, the public repositories often function as write-once, rarely read and rarely updated archives. Experimental context is often deposited as unconstrained free text or structured but non-harmonised metadata, fragmented across incompatible repositories and decoupled from the primary literature. Despite previous steps towards harmonisation, the genomics community has lacked a unified search engine to query, verify, and integrate samples from the public archives. Seqout addresses this gap by integrating metadata indexed across repositories, harmonised sample annotations, read-derived characteristics and an ontology graph into a unified resource. This resource is accessible through a web application, R and Python packages, a command-line tool and an MCP server for AI agents (Fig. 7a).

**Figure 7.**
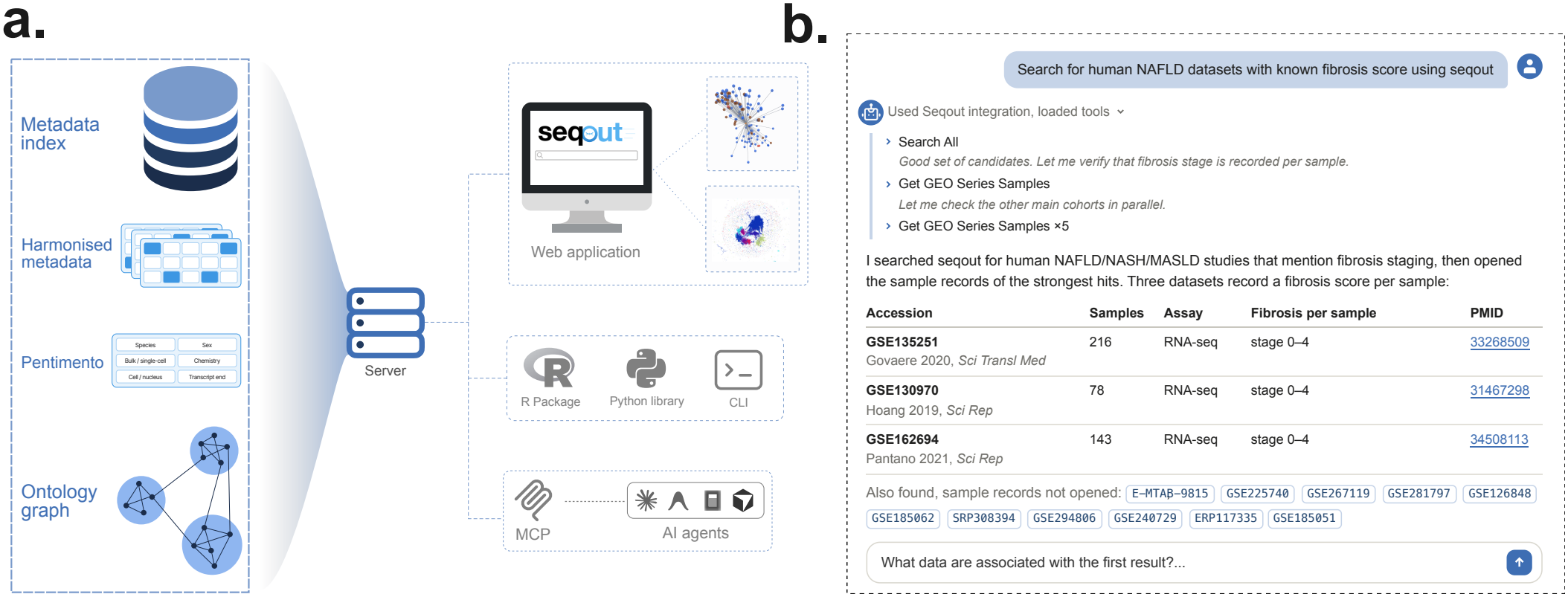
Overview of Seqout and demonstration of Seqout MCP. **a**. The Seqout metadata index, harmonised sample metadata, pentimento and ontology graph can be accessed via a web application, R and Python packages and a command-line application. Additionally, Seqout can be connected to AI agents such as Claude, Antigravity, Opencode and Cursor via MCP. The web application features three- and two-dimensional graphical views of semantically similar datasets. **b**. An example interaction with an AI agent connected to Seqout through MCP. When asked “Search for human NAFLD datasets with known fibrosis score using seqout”, it uses functionalities provided via Seqout to fetch the relevant datasets.

A key insight of our work is that biological data discovery using public sequencing archives requires both deterministic ontological grounding and continuous semantic representation. Our analysis highlights that simple keyword matching alone breaks down on submitter metadata, where synonyms, abbreviations and typos often cause relevant studies to be missed. Text-to-vector-based approaches are a promising solution but come at the cost of interpretability, which is crucial, particularly when defining inclusion criteria for a cohort. Seqout takes a complementary approach by leveraging a knowledge graph built from eight biomedical ontologies and combining it with dense embeddings of each dataset. When we compared Seqout’s retrieved projects for a query against uniformly processed transcriptomes from ARCHS4, we found that datasets close together in metadata embedding space also tend to have similar gene expression profiles. These results hold even after controlling for shared words in metadata. Using a single Seqout embedding query followed by tissue, study-design and staging filters, we assembled cross-species cohorts of MASH. We derived a human fibrosis signature that generalises to held-out clinical biopsies and further used the search results to systematically rank 29 preclinical mouse model types by their molecular similarity to human pathology.

Text-based metadata harmonisation by itself is insufficient. Seqout treats deposited metadata as an informative but incomplete prior, and sequencing reads as a direct molecular record. This distinction becomes particularly important for cross-study meta-analysis of single-cell datasets. Unreported technical factors, such as the source of the library (cells or nuclei) or the sequencing chemistry, and mislabelled attributes, such as sex, can influence gene detection and cell type composition, thereby affecting overall biological interpretation. In our analysis, 84.8% of read-inferred single-nucleus samples made no mention of nuclei in their submitted metadata, whilst 58.9% of read-identified 10x Chromium samples lacked a chemistry version, and in 32.7% of samples carrying both annotations, submitted and read-derived calls disagreed.

To overcome the problem of metadata text being an incomplete prior, we developed the pentimento layer, which pairs two read-level approaches. The first, *preflightx*, infers species, sex, suspension type, library chemistry and transcript polarity from a small sample of raw reads, using alignment-free *k*-mer screening, read-geometry inspection and panels of broadly expressed genes. The second uses reference alignment of pre-assembled Logan unitigs [22] for microbial and viral screening. Pentimento provides a molecular verification layer for resolving inconsistencies between metadata text and sequencing reads. We recover hundreds of thousands of samples with read-derived sex and library chemistry that would otherwise be unavailable for stratified analysis. Public blood single-cell cohorts assembled using Seqout enabled us to identify age-associated mosaic loss of chromosome Y in myeloid and B-cell lineages, despite these datasets having been generated for unrelated immunological studies. Seqout also extends this approach to processed gene count matrices through *genevintage*, its gene name correction package, which repairs spreadsheet-corrupted gene symbols.

Seqout is complementary to sequence search engines such as Malva [23]. While Malva locates cells that contain a given sequence within single-cell and spatial transcriptomic datasets, Seqout searches for samples by their biological attributes across repositories, organisms and assays. The pentimento layer provides a verification framework for submitted metadata and captures microbial sequences that might lie inside or outside intact human cells (Supplementary Fig. S12a).

Several limitations of our study motivate future work. To harmonise more than 16 million samples within practical computational limits, we used smaller and openly licensed language models with fewer than 10 billion parameters that can run locally. Although our ChIP-Atlas evaluation benchmarks tissue, disease and cell-line extraction across 50 studies, large-scale annotated metadata ground-truth datasets remain lacking. Curated collections such as MetaHQ [88] are complementary to our approach and are beginning to fill this gap for GEO transcriptomic samples. They provide high-confidence labels for a subset of samples and could serve as reference sets for evaluating model-based harmonisation at archive scale. Extraction from sparse or ambiguous free text remains vulnerable to overgeneralisation, particularly when we infer attributes from study-level descriptions rather than explicit sample annotations. We recommend incorporating our attribute provenance annotations for downstream analysis. Our pentimento layer, though grounded molecularly, largely targets human and mouse single-cell transcriptomic datasets and only considers XY systems for sex determination. Expanding its panels to non-model organisms, ZW systems (as in birds), spatial assays and epigenomic modalities will broaden sequence-level validation. Finally, while Seqout addresses discovery and covariate assembly, downstream analysis still requires statistical modelling of batch effects and other covariates.

We anticipate that harmonised and read-verified metadata will become core infrastructure for two emerging applications. First, biological foundation models are increasingly constrained not by the quantity of sequencing data but by the availability of annotated metadata required for training, evaluation and cross-context generalisation. Second, with the availability of both open-source and enterprise-grade autonomous agents, we envision that more scientific discoveries will be enabled by agentic AI. Autonomous agents require machine-readable and actionable access to cohorts, covariates and provenance. For example, AI agents retrieved viral sequence datasets more accurately when given a deterministic query tool [89]. Seqout’s MCP server (https://seqout.org/mcp; also available directly in Anthropic’s Claude plugins directory at https://claude.ai/directory/seqout) exposes the entire index, ontology graph and pentimento layer for agentic AI-driven discovery (Fig. 7b).

While retrospective harmonisation can standardise public genomic metadata, it underscores the need for prospective reform. We envision that repositories and journals will require machine-readable library specifications and ontology-constrained sample schemas at deposition, in line with recent calls for data and results to be published in machine-readable form [90]. Until such standards are routine, Seqout provides a bridge to a coherent and standardised metadata atlas for biological discovery.

## Methods

### Seqout index

To support low-latency dataset search and metadata retrieval, we maintain local mirrors of public dataset metadata from seven major repositories: SRA, GEO, ENA, ArrayExpress, DDBJ Sequence Read Archive (DRA), DDBJ Genomic Expression Archive (GEA) and the CNCB-NGDC Genome Sequence Archive (GSA). Repository-specific records are transformed into a common representation of studies, experiments, samples and publications, and stored in a PostgreSQL [91] database instance. The ingestion pipeline runs periodically to incorporate newly deposited records.

#### Dataset metadata ingestion

Data ingestion is implemented as a staged pipeline of Python [92] command-line tasks. Each data source writes to a date-stamped SQLite [93] database file, which is subsequently reconciled with the other sources and bulk-transferred to the production PostgreSQL instance. Data from each repository are ingested with a dedicated script targeting its native distribution mechanism and record format.

##### SRA

Full-metadata archives are mirrored over HTTPS from the SRA metadata directory on the NCBI FTP server [94]. Each archive contains per-submission XML files (`.submission`, `.study`, `.sample`, `.experiment`, and `.run`). These files are streamed and parsed with `lxml` [95] in a three-stage pipeline comprising `pigz` [96] extraction workers, parsers, and a database writer. The publication and revision dates of datasets are ingested from the `SRA_Accessions.tab` file available at the SRA FTP server.

##### GEO

Series records are ingested from the NCBI GEO FTP server [97]. For every series, the MINiML family archive is downloaded and parsed with `lxml` to extract series, sample, platform, and contributor records.

##### ENA

ENA metadata are retrieved as JSON through the ENA Portal REST API [98]. Each study is queried at three granularities: `study` for descriptions and organism/taxonomy fields, `read_experiment` for run, library, platform, and instrument-level metadata, and `sample` for the full BioSample record.

##### ArrayExpress

ArrayExpress is served through EBI BioStudies. Records are discovered with the BioStudies search API [99] using the `collection=arrayexpress` query parameter, then downloaded as JSON study records together with their MAGE-TAB [100] files. For legacy studies whose processed-data bundle is not represented in BioStudies, we probe the historical EBI ArrayExpress FTP [101] hierarchy.

##### DRA

Public DDBJ Sequence Read Archive studies are discovered from DDBJ’s livelist [102]. For each submission, metadata XML files are downloaded from the DRA `fastq` directory hierarchy and parsed with the same INSDC-formatted XML parser used for SRA. The local schema therefore retains submissions, studies, samples, experiments, and runs.

##### GEA

Public DDBJ Genomic Expression Archive experiments are discovered from the archive’s `livelist.txt` file in the DDBJ public database [103]. Experiments are downloaded from their accession-bucketed directories along with associated MAGE-TAB files.

##### GSA

CNCB-NGDC Genome Sequence Archive records comprise open, non-human studies (`CRA` accessions) and open-access human studies (`HRA` accessions). Non-human studies are enumerated from the CNCB download storage indexes [104], with study-level metadata collected from the GSA search/browse webpages and per-study metadata workbooks fetched via the GSA export endpoint and parsed into study, sample, experiment and run tables. Open-access human studies are ingested via a separate pipeline from the human bulk export [105]: for each study, we download the metadata workbook (parsed into individual or cell-line, sample, experiment and run records) and the file manifest (supplying run file names, download URLs and MD5 checksums).

GSA BioProject metadata. As a supplementary CNCB-NGDC ingestion stage, distinct `PRJCA` BioProject accessions referenced by GSA studies are enumerated and their public BioProject browse pages are downloaded. These pages are parsed into project-level title, description, relevance, data type, organism, sample scope, publication, funding, submitter, and date fields. Although they are not treated as an independent dataset archive, these records provide additional context for the corresponding GSA studies.

#### Publication and additional metadata ingestion

Seqout uses `pysradb` [12] (version 2) to recover linked publications from PMC and Europe PMC when dataset records lack literature information. It further enriches publication metadata using OpenAlex [106], retrieving the h-index, i10-index, total citation count and other metadata. Submitting-centre names are standardised into structured geographic fields, including place name, city, state, country, ISO country code, latitude, and longitude. To resolve these locations, Seqout first attempts to match centre names against the Research Organization Registry (ROR) [107] using fuzzy string matching. Centres that cannot be resolved through ROR are subsequently geocoded using OpenStreetMap Nominatim [108] or ArcGIS [109].

#### Biomedical ontology knowledge graph

To account for the variation in biological terminology during retrieval, we integrate terms and relationships from Mondo [33], Uberon [34], Cell Ontology [35], EFO [36], ChEBI [37], HGNC [38], Cellosaurus [39] and MeSH [40] into a unified ontology graph. Each of these ontologies was ingested into our knowledge graph from its official release and processed to extract synonym and hierarchical parent-child relationships. Deprecated terms are excluded. Very short or overly generic symbols (e.g., “cell” and “disease”) are also excluded to reduce ambiguous matches. The ontology graph is stored in a Neo4j [110] graph database instance, with one node per ontology term. The same term from different ontologies is represented by the same node. To preserve provenance, each node records the source identifiers contributed by each vocabulary. The graph uses three relationship types: `MAPS_TO`, `IS_A`, and `PART_OF`. The `MAPS_TO` relationships link synonyms to their canonical terms. Seqout uses `MAPS_TO` relationships for query expansion and hierarchy relationships (`IS_A`, `PART_OF`) separately for an ontology deep-dive explorer.

#### Query expansion

User queries are expanded in three stages. First, Seqout identifies ontology terms within the submitted query. The query is decomposed into contiguous word sequences, with the longest matching sequences retained so that multi-word biological concepts are treated as single terms. Second, for each matched term, synonymous terms are collected from the ontology graph. Third, alternative query formulations are generated by combining these synonymous terms.

Suppose a query contains *k* matched terms, where *o*_*i*_ denotes the original user-provided form of term *i* and *S*_*i*_ is its set of ontology-derived synonyms (excluding *o*_*i*_ itself). The set of alternatives *A*_*i*_ for that term can be described as

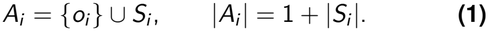

A query variant is obtained by selecting one alternative from each matched term. Therefore, the total number of possible variants can be calculated as

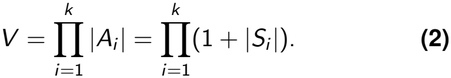

Since this number can grow rapidly with the number of matched terms and synonyms, we limit the number of variants to a maximum of *N*_max_ = 200:

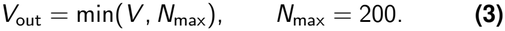

The variants are enumerated for retrieval with single-term substitutions first and only then followed by the combinations involving multiple-term substitutions. We combine all query variants with the logical OR operator, resulting in the query *Q*_expanded_:

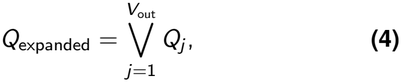

where *Q*_*j*_ denotes the *j*-th query variant.

#### Full-text retrieval and ranking

Seqout uses PostgreSQL full-text search [111] to retrieve datasets. For each dataset, we store a precomputed text vector, tsv, that contains stemmed words from the dataset title, description, study design, sample annotations, author names, and linked publication titles. We use a Generalized Inverted Index (GIN) [112] to map these tsvs to their corresponding datasets. Given a user query, the system constructs two search expressions: *Q*_orig_, corresponding to the submitted query, and *Q*_expanded_. A dataset is retrieved if its indexed metadata matches either of these expressions. Retrieved datasets are ranked by relevance to both the original and expanded queries using the scoring rule in equation (5):

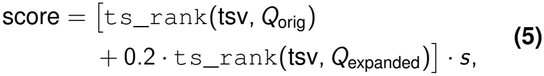

where `ts_rank` [113] is a PostgreSQL function that measures the relevance of the indexed metadata to a query and *s* is a repository-specific tie-breaking factor that is 1.0 for GEO and 0.7 for others. Results are subsequently deduplicated using canonical dataset identifiers with a preference for GEO records when available.

#### Typographical error correction

Seqout addresses noisy user input by correcting likely typographical errors before retrieval. Potential corrections are first identified using SymSpell [114]. Terms not resolved by SymSpell are matched with dataset metadata using trigram similarity through PostgreSQL’s `pg_trgm` extension [115].

#### Embedding-based dataset representation and retrieval

Seqout complements lexical retrieval with embedding-based semantic retrieval, enabling the discovery of datasets with similar biological content. For each dataset, the title and available descriptive fields (summary, description and overall design) are concatenated after stripping HTML tags and URLs, then encoded into a fixed-dimensional vector using a text embedding model.

We selected the embedding model using the benchmark of Brown et al. [42], which evaluates whether dataset-description embeddings can retrieve other datasets studying the same condition. The search pool comprised 5,997 GEO series curated in the Gemma database [116], including 330 series annotated with one of six human conditions: neuroblastoma, Parkinson’s disease, bipolar disorder, Down syndrome, triple-negative breast carcinoma and juvenile idiopathic arthritis. We evaluated 30 text embedding models: the top 21 models on the Hugging Face MTEB leaderboard [117] and 9 models trained on scientific or biomedical literature (Supplementary Table S6).

For each condition, the annotated series were randomly split into a reference set and a test set. The embeddings of the reference series were averaged to obtain a single query vector representing the condition. The held-out test series and those not annotated with the condition were ranked by cosine similarity to this vector. Retrieval performance was measured using the area under the precision-recall curve (AUPRC), treating only the series in the test set as relevant. The 30 models were ranked by AUPRC for each condition. Their overall ranking was determined by the median rank across the six conditions (Supplementary Fig. S6a). To assess performance under varying degrees of class imbalance, we repeated the evaluation on smaller pools, keeping the test series and a random subset of the irrelevant series, sized at 1, 2, 5, 10, 100 or 300 times the number of test series (Supplementary Fig. S6b). General-purpose embedding models outperformed domain-specialised models overall and maintained comparatively strong retrieval performance as class imbalance increased. We selected the best-performing model, F2LLM-v2-8B [41], for Seqout.

All datasets across the seven repositories were encoded using the selected model and stored in a ChromaDB [118] vector database instance. For each dataset, Seqout retrieves its 300 nearest neighbours across all seven repositories, enabling the discovery of related studies beyond the dataset’s source repository.

To visualise relationships among datasets at different scales, the high-dimensional embedding space is projected into two and three dimensions using UMAP. Three-dimensional projections are used for per-dataset similarity graphs, in which the selected dataset is shown together with its nearest neighbours. A two-dimensional projection of the complete dataset collection provides a global atlas of public sequencing datasets, allowing researchers to explore regions of the embedding space beyond individual search results.

The two-dimensional map accessible via the Seqout web platform shows named clusters of the dataset embeddings. These clusters are identified directly in the high-dimensional embedding space using HDBSCAN [119] at multiple levels of granularity. To provide interpretable labels, metadata terms within each cluster are ranked by term frequency–inverse document frequency (TF-IDF) and supplied to a quantised 27-billion-parameter Qwen 3.6 language model [120] to produce a short human-readable name; this model was chosen for its strong score on GPQA [121], a benchmark of graduate-level science questions, and for being compact enough to run at high throughput on our hardware. The model was instructed with the following system prompt, with `temperature` set to 0.7, `top_p` to 0.8, `presence_penalty` to 1.5, and `max_tokens` to 30:

> *You are a domain expert in genomics and biomedical research who names clusters of research datasets. You are given the most distinctive keywords from one cluster (ranked by TF-IDF over the datasets’ metadata). Reply with ONLY a specific 2-5 word label that names the organism, disease, tissue, assay/technique, pathway, or biological process distinguishing the cluster. Never use generic terms like ‘Genomic Research’, ‘Biomedical Analysis’, or ‘Sequencing Studies’. Good labels look like: ‘E. coli Antibiotic Resistance’, ‘Arabidopsis Epigenomics’, ‘Single-Cell RNA-seq Tumours’, ‘Gut Microbiome 16S’. Output the label text only — no quotes, punctuation, explanation, or reasoning*.

For the two-dimensional map, the point cloud and cluster layers are implemented with quadtree tiles [122] for progressive, level-of-detail rendering in the browser.

#### Evaluation of embedding-based retrieval

Dataset metadata (title, summary, overall design, samples, contributors, PubMed identifiers and SuperSeries relations) for all human and mouse GEO series profiled by high-throughput sequencing were taken from the Seqout index. Embeddings were taken from the ChromaDB embedding index. Gene-level read counts were taken from ARCHS4 version 2.7. A series was considered bulk if the median ARCHS4 single-cell probability of its samples was below 0.5.

##### Query and candidate pool

We created a pool of datasets comprising human-only GEO series that were bulk and had at least six samples in ARCHS4 and were not SuperSeries. We randomly sampled 300 series from this pool to be used as queries.

##### Retrieval methods

For each query, we retrieved 100 candidate datasets from the pool by three methods: (i) Embedding neighbours, ranked by cosine similarity to the query embedding. (ii) BM25 [43], which calculates the overlap between query and candidate words, putting more weight on rare terms while adjusting for the length of the text (*k*_1_ = 1.2, *b* = 0.75). We used BM25 as the keyword baseline because it ranks based on shared terms and hence any gain of embedding neighbours over BM25 reflects similarity not explained by shared terms. We used the query’s title, summary, and overall design as the search text and compared it with the same fields of all pool series. We counted each distinct query term once, lowercased all text, and removed stop words and terms occurring in fewer than two or more than half of the series. (iii) Random, with candidates sampled uniformly from the pool. We avoided trivial matches by skipping candidates that shared a sample, SuperSeries, PubMed identifier, or contributor with the query, and selecting the next candidate in that method’s ranking instead.

##### Expression similarity

To judge whether a retrieved dataset was biologically related to its query independently of their respective text descriptions, we compared their gene expression profiles directly using processed counts from ARCHS4. Read counts were normalised for sequencing depth and log-transformed (log_2_(CPM + 1), where CPM is counts per million). To avoid biasing the comparison towards either retrieval method, we selected genes using background samples unrelated to the queries. We randomly sampled 3,000 ARCHS4 samples in 30 blocks of 100, retained bulk samples, and selected the 12,000 genes with the highest mean expression (one per gene symbol), followed by the 2,000 most variable among them. For each sample in a query dataset, we computed the maximum Pearson correlation with any candidate sample across the 2,000 selected genes. The “best-match *r*” was calculated by taking the median of these maximum correlations across all query samples. Series containing more than 60 ARCHS4 samples were randomly subsampled to 60 to limit computational cost.

Biological relatedness and evaluation. For each query, a candidate was classified as biologically related if its best-match *r* exceeded the 95^th^ percentile of that query’s random candidates. We computed four measures per query: (i) Precision at *k*: the fraction of each method’s top *k* candidates (*k* = 10, 25, 50, 100) that were related (Fig. 3a). (ii) Similarity by rank: mean best-match *r* of each method’s candidates within rank bins (1–10, 11–25, 26–50, 51–75, 76–100), compared with the mean over random candidates (Fig. 3b). (iii) AUROC: to compare cosine similarity and BM25 directly, we considered all unique candidates retrieved by embedding search, BM25 and random selection. Using the relatedness labels, we computed the AUROC for each score with `scikit-learn` [123] (Fig. 3c). (iv) Partial rank correlation: for the same candidates, we ranked cosine similarity, BM25 score and best-match *r* . The partial correlation of cosine similarity with best-match *r*, controlling for BM25, was calculated as the Pearson correlation between the residuals of the cosine-similarity and best-match-*r* ranks after separately regressing each on the BM25 ranks; the converse was calculated analogously (Fig. 3d). Figures show means across queries with normal-approximation 95% confidence intervals, and methods were compared with two-sided paired Wilcoxon signed-rank tests across queries (normal approximation with tie and continuity correction).

#### MASH case study

We averaged the embeddings of two seed studies of human NAFLD liver RNA-seq, GSE126848 and GSE130970, and retrieved the 1,000 nearest GEO series from our embedding index. From the retrieved set, the series GSE135251 was designated the validation dataset and was excluded from signature development. The retrieved series were considered for further steps if they were human or mouse expression-profiling series with at least six samples and were not SuperSeries.

##### Human cohorts

From the eligible human series, we only kept liver tissue studies with histological fibrosis stage, excluding paediatric, non-tissue (organoid, stem-cell, cell-line, tissue slice, organ-on-chip), single-nucleus, tumour, adipose, blood and alcohol or virus-related studies. For each sample in these studies, the fibrosis stage (F0–F4) and sex were recorded. Grouped stages (e.g., “F0–F1”) were assigned the midpoint as the stage. For repeatedly sampled patients (specifically GSE193066 where 58 out of 164 biopsies were repeat biopsies), only the first biopsy was used. Series from the same publication were combined to form cohorts, with series included as a covariate to account for batch effects.

##### Mouse comparisons

For each eligible mouse study, we defined disease-versus-control comparisons between a MASH mouse model and its matched control. Each comparison was classified by the disease-induction method, primarily by diet but otherwise by toxin exposure or genetic modification.

##### Fibrosis signature

We restricted our selection of genes to those annotated in the Ensembl release 116 primary assembly. Within each cohort, we retained genes with at least 10 counts in at least max(3, *⌈*0.1*n⌉*) samples, where *n* is the number of samples in that cohort. We used the Seqout R package to process all count matrices, as it automatically converts Ensembl gene IDs to gene names and hence gives a uniform set of genes across studies. We fitted DESeq2 [124] models with fibrosis stage as a numeric predictor, estimating the log_2_ fold change per unit increase in fibrosis stage. We adjusted for sex and series where necessary. For genes measured in at least max(3, *⌈*0.6*k⌉*) of *k* cohorts, estimates were combined by random-effects meta-analysis using `metafor` [125] with the restricted maximum-likelihood estimator and Knapp-Hartung adjustment, followed by Benjamini-Hochberg [126] correction. The seed studies were excluded from this analysis. Among genes with a false discovery rate (FDR) below 0.05, we defined the signature as the 100 most significant genes whose expression increased with fibrosis stage (*U*) and the 100 most significant genes whose expression decreased (*D*). For each sample *s* in a validation cohort, the fibrosis signature score was calculated as

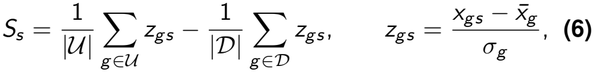

where *x*_*gs*_ is the log-transformed normalised expression of gene *g* in sample *s*, and 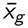 and *σ*_*g*_ are its mean and standard deviation across all samples in that cohort.

##### Validation

The validation dataset (GSE135251) contained 216 biopsies, 194 of which had expression counts available in ARCHS4 (8 controls and 186 NAFLD biopsies). All 194 biopsies are shown by histological group in Fig. 3f. Expression counts were log_2_(CPM + 1) transformed and standardised per gene across the 194 samples before computing *S*_*s*_ . Excluding the 8 controls, we evaluated the signature across the 186 NAFLD biopsies using Spearman correlation with fibrosis stage and AUROC for distinguishing advanced (F3–F4; *n* = 61) from mild (F0–F1; *n* = 75) fibrosis. To assess whether performance exceeded that expected from arbitrary gene sets of the same size, we generated 2,000 random signatures, each comprising 200 genes sampled without replacement from 29,703 meta-analysed genes with non-zero variance in GSE135251 (100 assigned to *U* and 100 to *D*). Each signature was scored using the same procedure as the observed signature. One-sided empirical *P* values were calculated as (1 + *k*)*/*2,001, where *k* denotes the number of random signatures with *ρ* or AUROC values equal to or greater than the observed value. To distinguish the association with fibrosis from that with necroinflammatory disease activity, we computed the partial Spearman correlation between signature score and fibrosis stage, controlling for the NAFLD activity score (NAS), across all 186 NAFLD biopsies with recorded NAS. This was calculated as the Pearson correlation between the ordinary least-squares residuals obtained by separately regressing the rank-transformed signature scores and fibrosis stages on rank-transformed NAS. The 95% confidence interval was estimated from the 2.5th and 97.5th percentiles of 2,000 non-parametric bootstrap resamples of the 186 biopsies.

##### Concordance of mouse models

For each comparison, we fitted DESeq2 models to genes with at least 10 counts in three or more samples, comparing diseased and control mice. Available covariates (e.g., sex, strain, diet duration) were included if each level contained both groups. Mouse genes were mapped to human one-to-one orthologues (Ensembl release 116) using the `fetch_orthologs` function in *genevintage*, excluding pairs with mismatched gene symbols. Concordance with human fibrosis was assessed using Spearman correlation between mouse DESeq2 Wald statistics and human meta-analysis *z*-scores across shared genes. Positive correlations indicate concordant changes in diseased mice and human fibrosis.

##### Pathway analysis

We performed preranked gene set enrichment analysis using `fgsea` [127] (multilevel; gene sets of 15 to 500 genes) on human meta-analysis *z*-scores against MSigDB Hallmark [128], GO Biological Process [129], KEGG [130] and Reactome gene sets [131], applying Benjamini-Hochberg correction separately within each collection. For each mouse comparison, we performed the same analysis using Hallmark gene sets and the Wald statistics of the human orthologues. Fig. 3h shows Hallmark gene sets significant in humans (FDR *<* 0.05), including the ten most positively enriched and all negatively enriched sets. For model types with at least two comparisons, we report the median normalised enrichment score across comparisons.

### Sample metadata harmonisation and enrichment

Seqout harmonises (enriches) heterogeneous sample-level metadata into a fixed schema of 15 biological attributes: age, sex, ethnicity, phenotype, cell type, tissue, strain, disease, assay, assay category, cell line, treatment, developmental stage, sample type and genetic modification. The harmonisation pipeline combines metadata field identification, LLM-based attribute extraction and ontology mapping to convert heterogeneous repository annotations into structured and interoperable sample metadata.

#### Metadata field identification

Repository submissions contain both biological and technical fields. As the first step, Seqout excludes non-biological columns (sample, experiment, run and BioSample identifiers; sample names, titles and free-text descriptions; library, layout, platform and instrument descriptors; taxonomy fields; and ENA/INSDC submission-tracking and centre fields). Each of the remaining column names is then matched against a small set of query terms defined for each of our target attributes (Table 1), except for assay category, which is derived from the canonicalised assay rather than from user-submitted metadata (Supplementary Table S7).

**Table 1.** Query terms used to identify candidate metadata columns for each target attribute.

| **Attribute** | **Query terms** |
|---|---|
| Sex | sex, gender |
| Age | age |
| Ethnicity | ethnicity, population |
| Phenotype | phenotype |
| Strain | strain |
| Cell type | cell type, histological |
| Tissue | tissue, organ, body site, tumor site |
| Disease<sup>*a*</sup> | disease, disease state, condition, tu-mor, diagnosis, infection, cancer, study disease, subject status |
| Cell line | cell line, cellline |
| Treatment<sup>*b*</sup> | treatment, vaccine, drug treatment, stimulus |
| Developmental stage<sup>*c*</sup> | developmental stage, development stage, life stage, age group |
| Sample type<sup>*d*</sup> | sample type, tissue type, material type |
| Genetic modification | genotype, genetic modification, knock-out, transgene, mutation |
| Assay<sup>*e*</sup> | *assay* (exact); columns containing *pro-tocol*; *molecule* (exact) |

<sup>*a*</sup> Columns matched for tissue are also passed to the model as context.
<sup>*b*</sup> Columns named exactly *treatment*, *vaccine*, *diet*, *condition*, *perturbation*, *stimulus*, *compound*, *intervention* or *exposure* are also included directly.
<sup>*c*</sup> Columns matched for age are also passed to the model as context.
<sup>*d*</sup> Columns matched for cell line are also passed to the model as context.
<sup>*e*</sup> Matched by exact or substring name rather than fuzzy or embedding similarity (see text).

For each of our preset query terms, we determine textual similarity with every candidate column name using the token-sort similarity ratio from the RapidFuzz library [132]. If none of the column names meets the threshold of 75, the query term is embedded with medembed-large (`abhinand/MedEmbed-large-v0.1`) [17] and compared with the embeddings of the column names. We accept column names that have a cosine similarity of more than 0.8 with the query term. For every target attribute, matched column names across all query terms are pooled and deduplicated. For assay identification, we follow a separate procedure, prioritising an explicit *assay* column, followed by columns whose names contain *protocol* or an exact *molecule* column, and finally the INSDC *library_strategy* value when submitter-provided information is unavailable. The matched column names and values are passed to the next stage for value extraction. Free-text fields (description, sample title and source name) are excluded from column matching and reserved as fallback context.

#### LLM-based attribute extraction

The metadata extraction pipeline is implemented as a LangGraph [133] workflow, with separate processing steps for each target attribute. Before extraction, samples with identical values across all candidate biological columns are grouped, and each unique combination is processed once, with the results copied to duplicate samples. Attributes with categorical submitted values are extracted using predefined rules rather than an LLM: sex is mapped from *male*/*m* and *female*/*f*, whilst strain and phenotype take the first valid value from their matched columns. The remaining attributes are extracted using an LLM. Each LLM request uses the same two-message template (Supplementary Table S8, first row). The system message contains an attribute-specific prompt, while the user message provides study-level context (title, description and overall design, with the archive’s experimental-design text appended to the description when available), followed by the sample values to interpret. Study context helps resolve ambiguous or abbreviated annotations. Each of the attribute prompts specifies the expected output, provides positive examples, identifies cases that must return null, and distinguishes the target attribute from related attributes. For example, cell line names must not be returned as tissues or cell types. Responses follow a structured schema containing a single string field for the attribute.

Each attribute has a *primary* prompt that receives values from its matched columns. For tissue, cell type, disease, cell line, treatment, developmental stage, sample type and genetic modification, a *fallback* prompt additionally uses the reserved free-text fields when no column is matched or the primary prompt returns no valid value. All prompts are reproduced verbatim in Supplementary Table S8. Age is converted to a common unit (hours) using tool calling [134]. The model extracts the numeric value and unit, taking the lower bound when age is expressed as a range, and calls a deterministic conversion function; years are assumed when no unit is specified. For assay, an explicit *assay* column is used directly without the LLM; otherwise, assay is extracted from the matched protocol, molecule and library fields using a prompt that lists recognition cues for each assay family and requires platform names and chemistry versions to be preserved. Assay values are canonicalised using a curated dictionary of aliases mapping to canonical assay names (Supplementary Table S9), a dedicated parser for 10x Genomics chemistries, and regular-expression rules for unseen variants, some of which reject values that are not assays. Each canonical assay is then mapped to a broad category (Supplementary Table S7). LLM outputs are rejected if they are null-like (e.g., *unknown, not applicable*), purely numeric, a URL or path, or a single character. The LLM, `rnj-1` [49], runs with temperature 0 and a limit of 512 output tokens. All the enrichments were run on NVIDIA RTX PRO 6000 Blackwell, RTX A6000 and GeForce RTX 3050 GPUs using our parallelisation toolkit `yuj`, which enables the reuse of an existing set of idle desktops with minimal GPU configuration as a GPU cluster.

#### Ontology mapping

After extraction, free-text values for five attributes are mapped to ontology terms. Disease is mapped to the Mondo Disease Ontology (Mondo), tissue and developmental stage to the Uberon multi-species anatomy ontology, cell type to the Cell Ontology (CL), and assay to the Experimental Factor Ontology (EFO).

Each value is mapped in two stages. First, Seqout attempts an exact case-insensitive match against ontology term names, followed by synonyms. If this does not result in any mapping, RapidFuzz token-sort similarity is computed against all term names and synonyms. The highest-scoring term is accepted if its score is at least 90. Values that fail both of these stages remain unmapped. Developmental-stage values require an additional preprocessing step to account for differences between the vocabulary produced during extraction and Uberon’s naming conventions. Values are first rewritten to their Uberon equivalents (e.g., *Adult* to *adult stage, Aged* to *late adult stage*, and *Adolescent* to *sexually immature stage*). If the rewritten value does not match, the original value is used for matching.

#### Characterisation of submitted metadata vocabularies

For the UMAP projection (Fig. 1c), each distinct attribute name was embedded with medembed-large [17]. Attributes related to age, tissue, cell type, developmental stage, genetic modification, sample type, cell line, phenotype and disease were identified by cosine similarity to embeddings of predefined target concepts (Table 1), supplemented by fuzzy string matching with RapidFuzz [132]. Attributes that do not match any biological concept include technical, experimental and administrative fields.

Attribute entanglement (Fig. 1e) was computed over Seqout’s index of harmonised samples. For each pair of attributes, it is the percentage of samples in which both attributes were derived from the same submitter-provided field.

For the clustering analysis (Fig. 1f), we took the 3,497 distinct field names that our harmonisation pipeline maps to the 14 attributes extracted from submitter fields. Note that assay category is excluded as it is derived from the harmonised assay. Because a field name can map to more than one harmonised attribute, we assigned each name to the attribute most frequently derived from it. Pairwise distance between names was measured in three ways: by spelling (fuzzy string distance), by semantics (cosine distance between medembed-large embeddings), and by a combined distance defined as the element-wise minimum of the two percentile-ranked distance matrices (treating a pair as close if either method rated it so). For each measure, names were grouped by average-linkage hierarchical clustering [135] into 2 to 400 clusters, and agreement between the clusters and the 14 attributes was scored with normalised mutual information (NMI) and adjusted mutual information (AMI), which corrects for agreement expected by chance.

#### Benchmarking

We tested pairings of eight embedding models with eight LLMs (Supplementary Table S1). Candidates were restricted to small, openly licensed models that can run on a single workstation GPU.

##### Evaluation set

The reference annotations come from ChIP-Atlas [48]. We pooled the sample annotations per study, such that a study’s reference for an attribute is the set of distinct values across all of its samples (Supplementary Table S2). Predictions were pooled in the same manner, with the values Seqout assigned to a study’s samples forming one set per study and attribute. We drew 50 studies from ChIP-Atlas by stratified random sampling across human, mouse and all other organisms. Each stratum was sampled in proportion to its size. For four studies in which ChIP-Atlas left the disease field empty, we completed the disease reference from GEO metadata (Supplementary Table S2).

##### Scoring

Since ChIP-Atlas provides curated reference annotations for only three of our fifteen target attributes (tissue, disease and cell line), our benchmark scores only these three. We compared each attribute against its corresponding ChIP-Atlas reference fields. Tissue was compared against both the cell-type class and primary tissue fields. Disease was compared against the tissue diagnosis field, while cell line was compared against the cell type field. Before scoring, we removed reference values that did not provide meaningful information. For tissue, these included *Unclassified, No description, Others, Cell line, Adult*, and empty values. For disease, we excluded *NOS, NA, normal, healthy*, and empty values. Additionally, for all three attributes, we excluded generic placeholders such as *unknown, not applicable, not specified*, and *missing*.

##### Ontology matching

Biological terms are often expressed at different levels of specificity. For example, a dataset may be annotated with *hippocampus*, while its reference is labelled *brain*. An exact text match would fail to recognise that these annotations are biologically related. To account for such cases, we compared predicted and reference values using ontologies rather than relying solely on textual similarity. Tissue annotations were mapped to Uberon [34] and the Cell Ontology [35], disease annotations to Mondo [33], and cell-line annotations to Cellosaurus [39]. Matching was not restricted to identical ontology terms. Relationships between terms were also considered, allowing predictions to receive credit when they were hierarchically related to the reference. For Uberon, the Cell Ontology and Mondo, ancestors were defined as all terms reachable through *is_a* and *part_of* relations. Thus, a prediction of *hippocampus* could be recognised as a match to the broader reference term *brain*. For Cellosaurus, we instead used derivation relationships between cell lines. Since some ChIP-Atlas cell-type classes, such as *Blood*, are broad groupings that correspond to no single ontology term, we wrote an expansion table (Supplementary Table S10) listing the specific Uberon and Cell Ontology terms each of these classes covers. For example, *Blood* expands to blood, bone marrow, thymus, lymph node, spleen and related terms, and *Gonad* to testis, ovary and germ cells.

##### Tissue and disease scoring

Each reference term *g* in a study has an ontology identifier, a set of ancestors *A*(*g*) and, for tissue, a set of expansion terms *E*(*g*) taken from the expansion table. Similarly, a predicted identifier *p* has a set of ancestors *A*(*p*). We assign *g* and *p* a score *c*(*g, p*) corresponding to the highest-priority relation they satisfy in Table 2.

**Table 2.** Relation levels used to score a predicted term *p* against a reference term *g* when scoring tissue and disease.

| Level | Relation between *g* and *p* | Credit |
|---|---|---|
| 1 | exact match, *p* = *g* | 1 |
| 2 | expansion match, *p* ∈ *E*(*g*) ∪ *A*(*E*(*g*)) or *E*(*g*) overlaps *A*(*p*) | 1 |
| 3 | prediction more specific than reference, *g* ∈ *A*(*p*) | 1 |
| 4 | prediction less specific than reference, *p* ∈ *A*(*g*) | 0.5 |
| 5 | no relation | 0 |

With *P* the set of ontology identifiers predicted for a study and attribute, *W* the predicted values that mapped to no ontology term, and *n*_ref_ the number of reference terms, we calculate recall *R* as the mean score of the reference terms, precision *P*_rec_ as the mean score of the predictions, with each unmapped value counted as a prediction with score 0, and F1 as their harmonic mean,

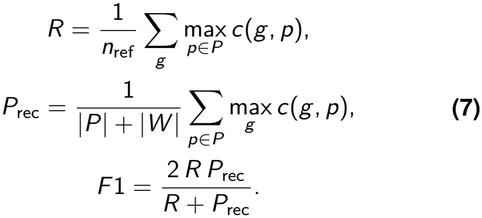

We take *F*1 = 0 when *R* + *P*_rec_ = 0 or when *P* is empty.

##### Cell line scoring

Using the Cellosaurus mappings above (matching registered names and synonyms), when both predicted and reference names resolved to Cellosaurus entries, a pair received a score of 1 if they referred to the same entry or if the predicted cell line was derived from the reference. For example, *HEK293T* received full credit against *HEK293*, as it is derived from this cell line. Conversely, if the reference was derived from the predicted cell line, the pair received partial credit of 0.5. When either name could not be resolved, we used textual comparison instead. A prediction received full credit (1) if it contained all words in the reference, and partial credit (0.5) if the reference contained all words in the prediction. Recall, precision and F1 were then calculated using the same procedure as for tissue and disease.

##### Empty references and macro F1

In cases where a study has no reference value for an attribute, a combination that predicts nothing, or an equivalent such as *not specified*, is considered correct and the study scores 1; any other prediction scores 0. For disease, predicting *healthy* or *normal* also counts as predicting nothing.

##### F1 was calculated separately for each attribute

The F1 for an attribute is the mean over all 50 studies. The three attribute scores were then averaged with equal weight,

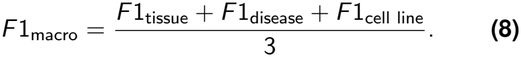

We call this the *macro F1* throughout the paper. The macro F1 of all 64 combinations of embedding and large language models is shown in Fig. 4c, with per-attribute scores in Supplementary Table S3.

##### Evaluation of embedding models for metadata field identification

The test set for embedding models contained 97 unique manually curated metadata column names (98 attribute–column pairs, as `tumor site` appears under both Tissue and Disease; Supplementary Table S4). For comparing the embedding models, we applied only the embedding-based matching step of the metadata field identification procedure described above. A column was counted as correctly identified when it was correctly assigned to its annotated attribute by a model. Fig. 4d shows the proportion of correctly identified columns for each model.

### Read-derived sample characteristics

Seqout infers species, sex, library chemistry, whether the library is bulk or single-cell, whether a single-cell library was prepared from whole cells or from nuclei, and which end of the transcripts the reads cover, directly from the reads of the sequencing runs of datasets. These checks are run by *preflightx* [56], which we developed to infer sample characteristics from a small sample of reads without alignment to a reference genome. It is implemented in Rust [136] and is also available as a standalone command-line tool and a WebAssembly web application. Additionally, Seqout screens sequencing runs for sequence from viruses, bacteria and other microorganisms. This uses a separate approach implemented in Python [92].

#### Selection of runs and read sampling

Read-derived characteristics are computed for studies classified as single-cell or single-nucleus, determined using full-text search over dataset metadata. For each sequencing experiment (SRA `SRX`, ENA `ERX` or DDBJ `DRX`) of such a study, Seqout takes the first run that has FASTQ download links. When the run has two FASTQ files, the files ending in `_1.fastq.gz` and `_2.fastq.gz` are treated as read 1 and read 2. Otherwise, the first file is analysed as single-end data. By default, the first 20,000 reads are taken from each file. The analysis of each run, including all of the checks, is limited to 15 minutes. A run whose analysis exceeds this limit does not contribute to further analyses.

#### Identification of the cDNA read

In droplet-based single-cell libraries, each fragment is sequenced from both ends, giving two reads that are delivered as two FASTQ files. Read 1 carries only the cell barcode and the unique molecular identifier (UMI), and read 2 carries the transcript (cDNA) sequence. The species, sex, nucleus and transcript-end checks must be run on the transcript read. For each file, the length of the first 512 reads is examined. A file is classified as a barcode read if its read length is nearly constant (standard deviation below 1 bp) and its mean length is within 1 bp of the barcode-read length of an assay in the `seqspec` catalogue [54]. Barcode reads are excluded, and the remaining files are used as cDNA reads.

#### Alignment-free k-mer matching

Species, sex, nucleus and transcript-end calls all use the same matching procedure, using panels of 50-mers labelled with a category. Each 50-mer is encoded using two bits per base and indexed in both its forward and reverse-complement orientations, allowing reads to match regardless of their sequencing strand. Each window of 50 consecutive bases in a read is looked up in the panels. Windows containing a base other than A, C, G or T are skipped, and reads shorter than 50 bases are not scanned. A read is counted at most once per category, regardless of the number of matching windows. All counts described below are therefore numbers of reads with at least one hit, which makes them robust to differences in read length.

Choice of *k*. For a given marker *k*-mer to be useful, it needs to be specific to a single species or genomic region. Thus, *k* should be chosen such that the probability of a given *k*-mer occurring by chance or being shared among related species is negligible. For *k* = 50, the probability of a specific *k*-mer occurring by chance in a random sequence the size of a mammalian genome is 3 *×* 10^9^*/*4^50^ *≈* 10^*−*21^. Conversely, two orthologous sequences with a per-site divergence *d* share a given *k*-mer with probability (1 *− d*)^*k*^ . For mouse and rat, with *d ≈* 0.12 in alignable regions, this probability is only 0.17% at *k* = 50. For the sex markers, human panels were constructed at *k* = 24, 36, and 50, three values for which Umap mappability tracks are available [137]. Their performance was evaluated using 200,000 simulated reads, including 10,000 reads from a marker set and the remainder randomly generated. We simulated 90-base reads with a 0.5% error rate and 60-base reads with a 1% error rate. Random reads produced no hits at any *k*. Among the three values, *k* = 50 yielded the fewest false Y hits from reads originating from X-chromosome homologues of Y-linked genes or *XIST* (Supplementary Fig. S8a). However, it also missed 9% of Y-gene reads at a 0.5% error rate and 35% at a 1% error rate (Supplementary Fig. S8b). We therefore chose *k* = 50, prioritising specificity over sensitivity. Unlike false Y hits, which can lead to incorrect male calls, missed hits can potentially be recovered by analysing a larger number of reads.

#### Ubiquitously expressed genes

The nucleus, transcript-end and ATAC panels described below are built from genes that are expressed in nearly every cell and every nucleus. We do this to ensure that their 50-mers are hit regardless of the tissue or cell type sequenced. These genes were selected from the CELLxGENE Census [138] (snapshot of 8 November 2025). Human primary-data datasets with at least 1,000 cells and at least five annotated cell types were assigned to a single-cell or a single-nucleus group, according to the suspension type of the majority of their cells. From each group, 50 datasets were selected by stratified sampling across tissues, so that the number of datasets from each tissue was proportional to its share of the eligible datasets. A gene was considered detected in a cell if it had a non-zero count in that cell, and its detection rate in a cell type was the fraction of cells of that type in which it was detected. Detection was measured separately in each cell type of each dataset. Cell types with fewer than 20 cells in a dataset were excluded. The cell types of all 50 datasets of a group were then considered together. Within each group, a gene was ranked only if it was detected in at least 80% of the cell types. Genes were ranked separately for whole cells and nuclei based on their mean detection rate across cell types. We then took the mean of the two ranks to obtain a final rank. A gene thus ranks highly only if it is detected widely and at a high rate in both whole cells and nuclei. Mitochondrial genes were excluded. Following this method, 15,213 genes were ranked, and the top 3,000 are treated as ubiquitously expressed, with the highest-ranked genes being *MALAT1, DDX5, NEAT1, HNRNPA2B1, DDX17* and *RBM39*. Gene lengths were obtained from the GENCODE v44 basic annotation [139]. Exonic length was calculated as the total length of the union of a gene’s exons, while intronic length was calculated as the gene’s genomic span minus its exonic length. For other species, we transferred the human ranking by matching gene symbols in a case-insensitive manner. We also evaluated two alternative ranking schemes, but neither was suitable. Ranking genes by their pooled detection rate placed ten mitochondrial genes among the top 25, making it unsuitable for this purpose given the depletion of mitochondrial transcripts in nuclei. Ranking by the difference in detection rates between nuclei and whole cells favoured long neuronal and adhesion genes, such as *GPHN, MAGI1* and *PARD3*, which are detected in only 15–19% of whole cells. Using the top 120 genes from this ranking to construct a nucleus panel also resulted in single-cell samples appearing intron-rich.

#### Species identification

Species is identified by closed-set matching against panels for 89 species (Supplementary Table S11). These cover common model organisms, livestock, primates and other vertebrates, as well as invertebrates such as *Drosophila melanogaster* and *Caenorhabditis elegans*. An organism without a panel cannot be identified.

##### Species panels

Each species panel contains up to 20,000 50-mers from autosomal genes that occur in the genome of that species and in no other genome of the set used to build the panels. Candidate 50-mers were first drawn from the transcripts of each species, using its genome assembly and gene annotation. Draws were allotted to each contig in proportion to its number of transcripts, and one 50-mer was taken from each randomly chosen transcript, either inside its 5’-most exon (35% of draws), inside its 3’-most exon (35%, taking strand into account), or spanning the end of a randomly chosen exon other than the last (30%). Five times more candidates were drawn than needed. The candidates of all species, 8,281,731 in total, were counted as canonical 50-mers with KMC v3.2.4 [140], keeping every 50-mer regardless of its frequency. A canonical *k*-mer represents a *k*-mer and its reverse complement together, so identical candidates from different species, and candidates that are reverse complements of each other, collapse into one, which left 8,185,454 distinct candidates. Each of the 89 genomes was then screened for these candidates, one at a time, by counting every canonical 50-mer of the assembly with KMC and intersecting the result with the candidate set. In the human genome, for example, 425,408 candidates were present. Candidates present in exactly one genome were retained, giving 6,303,737 genome-unique 50-mers, of which up to 20,000 were kept per species. Eighty species reach this limit (Supplementary Fig. S8c). The other nine share much of their sequence with a close relative in the set, which removes many candidates, and have between 8,348 and 13,046 50-mers. These are dog and grey wolf, chimpanzee and bonobo, three macaques, and taurine and indicine cattle.

##### Species calling

For each species, Seqout counts the number of cDNA reads that contain at least one of its 50-mers, and ranks species by this count. The top-ranked species is called if it is supported by at least 10 reads and at least 0.05% of the reads scanned. It is also called if it has a decisive lead, defined as at least 30 supporting reads and at least three times as many as the runner-up. Otherwise, the species is reported as unknown, which is expected for organisms absent from the panels, for very shallow data, or for reads that are not cDNA. A call is flagged as ambiguous when the runner-up has at least 80% as many supporting reads as the top species, which suggests closely related species or a mixed sample. The closely related species listed above are the most frequent source of such calls, and of calls that name the relative instead of the true species. The call has high confidence when the top species is supported by at least 0.5% of the reads and has at least twice as many supporting reads as the runner-up. Ambiguous calls have low confidence. Other calls have medium confidence if the top species is supported by at least 0.1% of the reads or has a decisive lead, and low confidence otherwise.

##### Single-nucleus libraries

These libraries consist largely of reads from unspliced pre-mRNA, which fall in introns and therefore rarely contain the exonic 50-mers of the species panels. In such libraries only 0.02 to 0.09% of reads hit a species panel. When the exon-based call is not of high confidence, Seqout therefore repeats the species identification on the same reads using a second set of panels, which contain intronic 50-mers. These intron panels exist for six species: cattle, horse, cat, rabbit, rat and zebrafish. Each contains 120,000 50-mers. In each protein-coding gene, intronic sequence was defined as the genomic span of the gene minus the merged exons of every gene on the same contig, so that no part of it is exonic in an overlapping gene. Genes on the X, Y, W, Z and mitochondrial contigs were excluded, so that the panels do not depend on sex or on mitochondrial content. Intronic segments shorter than 150 bp were discarded. 50-mers were then sampled every 300 bp in two strata, near the ends of an intron (50 to 500 bp from either end) and deep within it (at least 500 bp from both ends). Each gene contributed at most the first 8 near-end and 40 deep 50-mers that passed filters for ambiguous bases and low complexity, so that no single repetitive locus can produce a confident call. Since the intron panels are used only to choose among six species, a 50-mer was removed if it occurred among the candidates of more than one of them, which affected 271 of 3.7 million candidates. The 50-mers of each species were then selected in turn across genes, deep-intron 50-mers first, until the limit of 120,000 was reached. As this limit is reached early, each gene contributes at most 6 to 8 50-mers from each stratum in the final panels, which draw on 16,089 to 23,567 genes per species. Reads are counted against the intron panels in the same way as against the exon panels. The intron-based result is used only if its top species has at least 25 supporting reads and at least three times as many as the runner-up; otherwise, the exon-based call is kept. If the exon-based call named a species different from the intron-based call, the species is reported as unknown. Otherwise, the intron-based species is reported, with high confidence if it is supported by at least 75 reads and at least 0.15% of the reads scanned, and with medium confidence otherwise.

#### Genetic sex

##### Genetic sex is inferred from two kinds of marker

Reads from *XIST* (*Xist* in mouse), which is expressed from the inactive X chromosome, indicate a female sample. Reads from genes on the Y chromosome indicate a male sample. The panel of the identified species provides up to 10,000 *XIST* 50-mers and up to 10,000 Y-chromosome 50-mers. Of the 89 supported species (49 mammals and 40 non-mammals), 45 mammals have at least one sex-marker pool: 26 have both kinds of marker, 18 have only *XIST* markers (allowing female calls only) and 1 (*Cavia porcellus*) has only Y-chromosome markers (allowing male calls only); the remaining 44 species (40 non-mammals and 4 mammals) have neither. The sex call therefore depends on the species call: when the species is unknown, or its panel lacks both marker pools, sex is reported as unknown, and a single-pool panel cannot call the unrepresented sex. For sex calling, Seqout supports only species with an XY system.

##### Sex marker pools

For human and mouse, gene models were taken from Ensembl release 116. For 45 of the 47 other mammals in the 89-species set, *XIST* and a set of Y-linked genes were transferred onto each genome assembly with Liftoff [141], using minimap2 [142] for alignment. Annotations were transferred from human, except for rodents, for which mouse was used as the reference due to the rapid evolution of *XIST*, which makes human-to-rodent transfer unreliable. The human Y-linked genes were *DDX3Y, UTY, KDM5D, USP9Y, ZFY, RPS4Y1, EIF1AY, NLGN4Y, TXLNGY* and *SRY*, and the mouse genes were *Ddx3y, Uty, Kdm5d, Usp9y, Eif2s3y, Zfy1, Zfy2* and *Sry*. Most Y-linked genes have a closely related copy on the X chromosome, called a gametologue (for example *DDX3X* for *DDX3Y*), so a transferred Y gene can land on its X counterpart, particularly in assemblies without a Y chromosome. The X chromosome of each assembly was therefore located from the position of *XIST* or, failing that, of its neighbouring genes *CHIC1* and *SLC16A2*. A transferred Y gene was kept only if it did not lie on the X chromosome, its Liftoff coverage and sequence identity were both at least 0.5, and it carried no flag for low identity or partial mapping. Since the reads come from mature RNA, spliced transcript sequences were built from the retained gene models with `gffread` [143], and only 50-mers occurring exactly once in the genome of the species were retained. This removes 50-mers shared with gametologues, paralogues and repeats, and also 50-mers spanning splice junctions, which do not occur contiguously in the genome. Unlike the species markers, these 50-mers were not required to be unique across species. Up to 10,000 50-mers were sampled at random for each pool. Of the 49 mammals in the 89-species set (human, mouse, 45 lifted mammals, and two mammals not included in the Liftoff batch: *Eptesicus fuscus* and *Rhinolophus sinicus*), two rodents (*Heterocephalus glaber* and *Ictidomys tridecemlineatus*) retained no passing *XIST* or non-X Y-chromosome 50-mers, leaving 45 mammals with at least one sex-marker pool (Supplementary Fig. S8d and Supplementary Table S11). No pools were built for the 40 non-mammals because *XIST* is specific to placental mammals and birds determine sex with a ZW rather than an XY system.

##### Sex calling

Seqout counts the number of cDNA reads that hit a Y-chromosome marker (*n*_*Y*_) and the number that hit an *XIST* marker (*n*_*X*_), and computes the ratio *ρ* = *n*_*Y*_ */* max(*n*_*X*_, 1). Both counts include some reads from ambient RNA, so a ratio is used rather than either count alone. A call requires *n*_*Y*_ + *n*_*X*_ *≥* 8; otherwise, sex is reported as unknown. The sample is called male if *ρ ≥* 0.5 and *n*_*Y*_ *≥* 8. The additional floor on *n*_*Y*_ guards against false male calls, which are the more costly error because Y-chromosome genes share sequence with their X-chromosome homologues. The sample is called female if *ρ ≤* 0.2. All other cases with *n*_*Y*_ + *n*_*X*_ *≥* 8 (a ratio between 0.2 and 0.5, or *ρ ≥* 0.5 with *n*_*Y*_ *<* 8) are reported as uncertain (Supplementary Fig. S8e). A male or female call has high confidence when *n*_*Y*_ + *n*_*X*_ *≥* 20 and either *ρ ≥* 1 or *ρ ≤* 0.1, and medium confidence otherwise. A sample in which both signals are strong and comparable (*n*_*Y*_ *≥* 8, *n*_*X*_ *≥* 25 and 0.5 *≤ ρ ≤* 2) is flagged as possibly pooled from both sexes or XXY.

Since *XIST* and Y-chromosome transcripts are often lowly expressed, the initial 20,000 reads frequently contain too few marker reads for a call. Seqout therefore expands sampling in two stages.

In the first stage, each sequencing run is analysed separately, determining species and sex from the same sample of cDNA reads. If the species cannot be identified, or if the sex result is uncertain or rests on 1 to 7 marker reads, Seqout fetches double the number of reads and repeats both determinations. Doubling stops as soon as none of these conditions holds, or when the sample reaches 2,000,000 reads. A sample with no marker reads does not trigger doubling and is left unknown at this stage.

The second stage repeats the analysis with a much larger sample, and is applied only to samples whose sex is still unknown after the first stage. Since the first stage stops at 20,000 reads when no marker read is found, the second stage starts by fetching 400,000 reads, and then doubles as in the first stage. It is applied to the run analysed in the first stage and, if the sample has more than one run, also to the next run, so that up to two runs contribute. If the two runs give different sex calls, they are combined as described under *Experiment-level calls*. The resulting sex call and its confidence replace those from the first stage. All other calls of the experiment are kept from the first stage.

#### Library chemistry

The library chemistry is identified only for paired-end runs, because it is read from the structure of read 1. Seqout recognises six 10x Genomics Chromium chemistry classes and Drop-seq (Table 3). They differ in three ways that can be seen in the reads. The first is the length of the cell barcode and UMI at the start of read 1. The second is the barcode whitelist, which is the complete list of cell barcode sequences manufactured for the chemistry. Drop-seq has no whitelist, because its barcodes are synthesised at random. The third is whether the library captures the 3’ or the 5’ end of transcripts.

**Table 3.** Single-cell chemistries recognised from read geometry. Rows labelled 10x are 10x Genomics Chromium chemistries, and 3’ v4 is also known as GEM-X. Chromium 5’ v1 and 5’ v2 share identical read-1 geometry and barcode whitelist (`737K-august-2016`) and therefore cannot be separated from reads alone; similarly, 3’ v3.1 shares the read-1 geometry and `3M-february-2018` whitelist of 3’ v3. The barcode and UMI lie at the start of read 1, with the UMI immediately after the barcode. The read 1 length is the expected length of the barcode read. The R2 TSO column indicates whether the template-switch oligonucleotide (TSO) is expected at the start of read 2 and therefore contributes to the score.

| Chemistry | Barcode<br>(bp) | UMI<br>(bp) | Read 1<br>(bp) | R2 TSO | Whitelist |
|---|---|---|---|---|---|
| 10x 3’ v1 | 14 | 10 | 24 | not scored | 737K-april-2014 |
| 10x 3’ v2 | 16 | 10 | 26 | expected | 737K-august-2016 |
| 10x 3’ v3 | 16 | 12 | 28 | expected | 3M-february-2018 |
| 10x 3’ v4 | 16 | 12 | 28 | expected | 3M-3pgex-may-2023 |
| 10x 5’ v1 or v2 | 16 | 10 | 26 | absent | 737K-august-2016 |
| 10x 5’ v3 | 16 | 12 | 28 | absent | 3M-5pgex-jan-2023 |
| Drop-seq | 12 | 8 | 20 | not scored | none |

##### Candidate chemistries

Seqout first checks which file holds the barcode read. If read 1 does not have the length of a barcode read (within 2 bp of a barcode-read length in the `seqspec` catalogue) but read 2 does, the two files are assumed to have been supplied in the wrong order and are swapped. The most frequent length of the barcode read is then compared with the expected barcode-read length of each chemistry, which is the position where the barcode or the UMI ends, whichever is later. Chemistries whose expected length is within 2 bp of the observed length become the candidates. Some submitters upload the barcode read together with the cDNA that follows it, for example as 150 bp reads. When the barcode read is longer than any expected length, every chemistry with a whitelist is a candidate, and its barcode is taken from the start of the read.

##### Scoring

Each candidate is scored by how well the reads match the signals expected for it. For each signal, the signal rate *p*_1_ is the fraction of reads expected to show it if the candidate is correct, and the background rate *p*_0_ is the fraction expected to show it by chance if the candidate is wrong. If *k* of *n* reads show the signal, the evidence for the candidate is the log-likelihood ratio

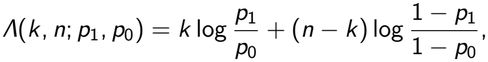

which quantifies how much more probable the observed count is if the candidate is correct. *Λ* is positive when the observed fraction *k/n* is closer to *p*_1_ and negative when it is closer to *p*_0_. The score of a candidate is the sum of *Λ* over its signals. The fraction at which *Λ* = 0, the break-even rate, lies between *p*_0_ and *p*_1_. It is about 6.6%, 21.9% and 14.9% for the three signals described below (Supplementary Fig. S8f), and an observed fraction above it counts as evidence for the candidate. The rates are fixed parameters of the method. The signal rates reflect the levels typically observed in libraries of each chemistry, and every background rate is set to 0.01, well above the frequency expected by chance, so that low-level noise does not count as evidence.

##### Template switching

This signal provides evidence for a 3’ chemistry. 10x chemistries attach a synthetic sequence, the template-switch oligonucleotide (TSO), to the end of each cDNA molecule that corresponds to the 5’ end of the transcript. In 3’ chemistries, the barcode is attached at the other end of the molecule, so the TSO lies at the end from which read 2 is sequenced, and a fraction of read 2 sequences begin with it. In 5’ chemistries, the barcode is attached next to the TSO, and read 2 does not begin with it. Seqout counts the read 2 sequences that contain the first 13 bases of the 10x TSO AAGCAGTGGTATCAACGCAGAGT, that is AAGCAGTGGTATC, within their first 30 bases. For the 3’ chemistries v2 to v4, this count is scored with a signal rate of 0.20. The score is set to zero when it would be negative, because many genuine 3’ libraries show the TSO only at background levels, and its absence is therefore not counted against them. The TSO contributes nothing to the score of the other chemistries.

##### Whitelist

This identifies the version of the chemistry. For each candidate, Seqout collects the distinct sequences found at the barcode position of read 1, and counts how many of them are on the whitelist of that chemistry. Distinct sequences, rather than reads, are counted as each cell contributes many reads with the same barcode. Real barcodes almost all occur on the list of their own chemistry, while sequences compared with the wrong list rarely do. The count is scored with a signal rate of 0.70. The signal rate is below 1 to allow for sequencing errors in the barcode, which produce distinct sequences that are not on the list, and for barcodes from ambient beads. The whitelists are the lists distributed by 10x Genomics, obtained unmodified from the `scg_lib_structs` collection [144].

##### Long barcode reads

When the barcode read is long, the sequence that follows the barcode and UMI provides a third signal of the end captured. In 5’ chemistries this is the TSO, detected as TTTCTTATATGGG within bases 24 to 45, and in 3’ chemistries it is the oligo-dT primer, detected as 12 consecutive Ts within bases 24 to 60. The fraction of reads showing the motif expected for each candidate is scored with a signal rate of 0.50, and negative scores are again set to zero.

##### Ranking and confidence

Candidates are ranked by their total score. Ties are broken in favour of the chemistry whose expected barcode-read length equals the observed length exactly. For confidence, the scores are divided by the number of reads sampled, so that the thresholds do not depend on the sample size. The call has high confidence if the top score exceeds 0.30 per read, it exceeds the score of the runner-up by more than 0.10 per read, and a whitelist was scored. The call has medium confidence if the top score exceeds 0.001 per read, which is any clear positive evidence, or if only one candidate matched the read length. Otherwise it has low confidence.

Since a score can be computed even for a bulk library, a chemistry is named only if the reads show some single-cell signal. This requires at least one of four conditions. (i) The barcode read has a barcode-read length, and its barcodes repeat, meaning the number of distinct barcodes is at most half the number of reads for the candidates without a whitelist. A real library contains many reads from each cell barcode, whereas a length that matches by coincidence produces mostly unique sequences. (ii) The TSO appears at the start of at least 10% of read 2 sequences. (iii) At least 50% of the distinct barcodes are found in a whitelist. (iv) For a long barcode read, the 5’ TSO follows the barcode and UMI in at least 30% of reads, or oligo-dT follows them in at least 50% of reads and the first 16 bases repeat as barcodes do. If none of these holds, the library is reported as not being single-cell. A single-cell library is also left without a named chemistry if no catalogued chemistry matches its barcode-read length, or if fewer than 10% of the distinct barcodes are in the whitelist of the top-ranked chemistry, since the whitelist then contradicts the read geometry.

Read geometry alone cannot distinguish some 3’ and 5’ chemistries. For example, 3’ v2 and 5’ v1 or v2 share the same barcode layout and whitelist. Seqout resolves such cases using the transcript-end signal described below, computed from read 2. When this signal is decisive (3’ or 5’ with medium or high confidence) and disagrees with the polarity of the top-ranked chemistry, the call is replaced by the highest-ranked chemistry of the opposite polarity that has the same barcode and UMI layout. When the transcript-end signal confirms a low-confidence call or changes the assigned chemistry, confidence is set to medium. If the transcript-end signal is not decisive and the top two chemistries differ only in polarity and have scores within one unit of each other, both are reported (e.g., “10x Chromium 3’ v2 or 10x Chromium 5’ v1 or v2”), with confidence limited to medium.

Chromatin-accessibility libraries (ATAC-seq) can have a barcode-read geometry similar to that of RNA libraries. Seqout distinguishes them using a panel of 50-mers derived from promoters and exons of ubiquitously expressed genes. As promoters are accessible in ATAC-seq but are not present in mature transcripts, ATAC-seq reads are expected to contain promoter 50-mers, whereas RNA reads are expected to contain exon 50-mers. Both reads of each pair are scanned because both are genomic in ATAC-seq. The promoter fraction is defined as the proportion of all marker hits that are promoter 50-mers. Among libraries with at least 10 marker hits, those with a promoter fraction of at least 0.30 are classified as ATAC-seq, those with a fraction of at most 0.10 as RNA, and intermediate cases as unknown. An ATAC-seq call overrides the chemistry call, and no RNA chemistry is assigned.

The marker panel is selected according to the identified species. For human, it comprises the top 250 ubiquitously expressed genes, without restricting gene biotype, because chromatin accessibility is not limited to protein-coding genes. Gene structures were obtained from the GENCODE v44 basic annotation, using the transcript tagged as Ensembl canonical or, when unavailable, the longest transcript, with sequences taken from GRCh38. Exon 50-mers are entirely contained within a canonical exon. Promoter 50-mers are sampled from the 1,000 bp immediately upstream of the transcription start site, with strand orientation taken into account, and terminate before the transcription start site so that they contain no sequence from mature or pre-mRNA. Promoter 50-mers overlapping an exon of any annotated gene were excluded. Each gene contributes at most 1,000 exon and 400 promoter 50-mers, selected at regular intervals, and 50-mers occurring in more than one gene or in both categories were removed. The resulting human panel contains 234,608 exon and 92,958 promoter 50-mers and was additionally filtered using the Umap mappability track.

Panels for mouse, rat, zebrafish, rhesus macaque, chimpanzee, marmoset, cat, cattle, horse and rabbit were constructed using the same procedure with their respective Ensembl annotations and genome assemblies. The Umap mappability filter was not applied because corresponding tracks were unavailable for these species. These panels contain 145,848 to 233,365 exon and 65,672 to 98,079 promoter 50-mers derived from 166 to 247 genes.

For each chemistry call, Seqout also records the best whitelist overlap, which is the highest percentage of distinct barcodes found on any one of the whitelists that were scored, or no value if no whitelist was scored. A call supported by the barcodes can thus be distinguished from one based on read length alone.

#### Bulk versus single-cell library geometry

Whether a library is bulk or single-cell is also judged from the length distribution of read 1 alone, using the dominant length *L* and the standard deviation *s* of the read lengths. If *L ≥* 50 bp, the library is reported as bulk. Confidence is high when the read lengths vary (*s ≥* 2), which typically results from trimming adapter sequence off the reads and does not occur in the barcode read of a single-cell library. When the lengths are nearly constant (*s <* 2), the reads may be untrimmed bulk reads, or barcode and cDNA reads of a 5’ library submitted as a single read, and the library is reported with medium confidence as one of these two. If *L* is within 1 bp of a barcode-read length in the `seqspec` catalogue, the library is reported as single-cell, with high confidence if *s <* 1 bp and with low confidence otherwise. Any other length distribution is reported as uncertain. In cases where the chemistry analysis finds a single-cell library but the read-length judgement is bulk, the more direct evidence of the chemistry analysis is preferred. The library is then reported as single-cell, with the confidence of the chemistry call. Plate-based full-length protocols such as Smart-seq2 and Smart-seq3 have no cell barcode in the read, so their read geometry is that of a bulk library. Such libraries are reported as bulk, and the chemistry analysis finds no single-cell signal. The transcript-end analysis described below usually reports them as full-length, which, together with metadata describing a single-cell study, indicates a plate-based library.

#### Whole cells versus isolated nuclei

Single-cell RNA libraries are prepared either from whole cells or from nuclei isolated from them, and the two kinds of library differ in which RNA they contain. Seqout determines which kind a library is from two properties of its cDNA reads.

##### Signals

The first signal is the share of reads from introns. Introns are removed from RNA by splicing, which begins in the nucleus, so a nucleus contains much unspliced pre-mRNA and a library prepared from nuclei has a high proportion of intronic reads. A whole cell also contains the spliced mRNA of its cytoplasm, which dilutes the intronic reads. The second signal is the share of reads from mitochondrial transcripts. Mitochondria lie in the cytoplasm, which is removed when nuclei are isolated, so a library prepared from nuclei has few mitochondrial reads, while a library prepared from whole cells usually has many. Each signal alone can mislead. For example, an isolated nucleus may retain mitochondrial RNA from the cytoplasm around it and then resemble a cell. Seqout therefore combines the two signals, relying on mitochondrial percentage alone only at its extremes and requiring agreement with the intronic fraction in the intermediate range.

##### Nucleus panel

The two signals are measured with a list of 50-mers, each labelled with the kind of region it comes from: an exon, an intron or the mitochondrial genome. Separate lists were built for human and for mouse, and both are used for every sample. The genes come from three groups. The first contains the 80 highest-ranked ubiquitously expressed genes that code for protein, are not ribosomal protein genes, and have an intronic length of at least 15,000 bp, for example *HNRNPA2B1, DDX17, RBM39, SON* and *ACTB*. Both their exonic and their intronic 50-mers are used. The second contains the 79 ribosomal protein genes (the *RPL* and *RPS* genes, *FAU* and *RACK1*), of which only the intronic 50-mers are used.

Because these genes are very highly expressed, their introns provide about half of all intronic 50-mers (78,341 of 158,309 in human). The third contains the nuclear-retained RNAs *MALAT1* and *NEAT1*, whose 50-mers are not used for scoring.

The labels are assigned from three sequence sources. Exonic 50-mers come from the mature transcript of a gene, using its canonical cDNA sequence retrieved from Ensembl. Intronic 50-mers come from the genomic sequence of a gene, keeping only those that occur neither in the mature transcript of any panel gene nor in the mitochondrial genome, so that a read containing one cannot have come from mature RNA. Mitochondrial 50-mers are the 50-mers of the mitochondrial genome. Each gene contributes at most 1,000 exonic and 1,000 intronic 50-mers, taken at regular intervals along its sequence, so that no single gene dominates the counts. Finally, 50-mers carrying more than one label, or belonging to more than one gene, were removed, so that every hit identifies a single region. Because this removal follows the selection, a 50-mer that occurs in two genes or regions is removed only if it was selected for both. The human panel has 80,000 exonic, 158,309 intronic and 16,518 mitochondrial 50-mers, and the mouse panel 80,000, 156,049 and 16,250.

##### Counts

Both panels are applied together to the first 50,000 reads of each cDNA file, without adaptive doubling. Seqout counts the number of reads with at least one hit in an intron (*n*_*I*_), in an exon (*n*_*E*_) and in the mitochondrial genome (*n*_*M*_). A read that spans two kinds of region counts towards both. From these counts it computes

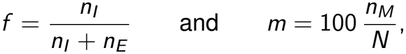

where *f* is the intronic fraction of the reads that hit a gene of the panel, *m* is the percentage of reads that hit the mitochondrial genome, and *N* is the number of reads at least 50 bases long, which are the only reads that can be matched.

##### Decision rule

If fewer than 20 reads hit the panel in total (*n*_*I*_ + *n*_*E*_ + *n*_*M*_ *<* 20), which usually indicates a species other than human or mouse or non-cDNA reads, the result is unknown. Otherwise, the rules in Table 4 are applied in order: extreme mitochondrial percentages (*m ≥* 12% or *m ≤* 1.5%) classify the library directly as whole-cell or single-nucleus, whereas intermediate values require confirmation from the intronic fraction *f* (evaluated only when *n*_*I*_ + *n*_*E*_ *≥* 30 reads hit a gene, and treated as unavailable otherwise). In the 2.5% to 12% mitochondrial range, where nuclei contaminated with cytoplasmic RNA can overlap with whole cells, a low intronic fraction confirms whole cells and a higher or unavailable fraction yields an ambiguous call; between 1.5% and 2.5%, the intronic fraction decides directly.

**Table 4.** Rules for calling a library whole-cell or single-nucleus, applied when at least 20 reads hit the panel. The intronic fraction is unavailable when fewer than 30 reads hit a gene.

| Mitochondrial percentage *m* | Intronic fraction *f* | Call (confidence) |
|---|---|---|
| ≥ 12% | any | whole-cell (high) |
| ≤ 1.5% | any | single-nucleus (high if *m* ≤ 0.5%, medium if *m* ≤ 1%, low otherwise) |
| 2.5% to 12% | < 0.45 | whole-cell (high if *m* ≥ 5% and *f* < 0.35, medium otherwise) |
| 2.5% to 12% | ≥ 0.45 or unavailable | ambiguous |
| 1.5% to 2.5% | ≥ 0.55 | single-nucleus (medium) |
| 1.5% to 2.5% | < 0.45 | whole-cell (low) |
| 1.5% to 2.5% | 0.45 to 0.55, or unavailable | ambiguous |

##### Benchmark

To develop and check the panel and the decision rule, we collected 45 human single-cell and single-nucleus libraries. Among these 45, 23 were from whole cells and 22 were from nuclei based on their study descriptions (Supplementary Table S12). We sampled 50,000 cDNA reads from each.

Of the 45 libraries, 32 could be predicted, and 31 of these predictions were correct (Supplementary Fig. S8g). The one error was a library of nuclei that was called whole-cell. The 13 samples without a prediction were mostly nuclei that still carried mitochondrial RNA and whole-cell libraries with much ambient RNA.

The comparison with simpler alternatives explains why the rule requires both signals to agree in the intermediate mitochondrial range. Using the mitochondrial percentage alone generated predictions for more libraries, but six contaminated libraries of nuclei were then called whole-cell, leaving 35 of 41 calls correct. On the other hand, letting the intronic fraction override the mitochondrial percentage led to whole-cell libraries with high ambient RNA being predicted as single-nucleus.

#### Transcript-end coverage

Droplet libraries capture either the 3’ end of transcripts, through oligo-dT priming of the poly(A) tail, or the 5’ end, through template switching at the cap, while full-length protocols cover the whole transcript. We scan the cDNA reads against a species-specific panel of 50-mers, each taken from either the 5’ end or the 3’ end of one ubiquitously expressed transcript. The panel is chosen by the identified species, and panels exist for 50 species. For any other species, the result is reported as unknown rather than compared against the 50-mers of another organism. Seqout counts the reads hitting 5’-end (*n*_5_) and 3’-end (*n*_3_) 50-mers, where a read that hits both ends counts towards both, and computes *r* = *n*_3_*/*(*n*_3_ +*n*_5_). If *n*_3_ + *n*_5_ *<* 10, the result is unknown. Otherwise, the library is called 3’ if *r ≥* 0.60 and 5’ if *r ≤* 0.40, with high confidence when *n*_3_ + *n*_5_ *≥* 40 and *r ≥* 0.85 or *r ≤* 0.15, respectively, and medium confidence otherwise. A ratio between 0.45 and 0.55 indicates even coverage of both ends and is reported as full-length, with medium confidence when *n*_3_ + *n*_5_ *≥* 40 and low confidence otherwise. Ratios between 0.40 and 0.45 or between 0.55 and 0.60 are reported as ambiguous. The thresholds were calibrated on whole-cell libraries. Reads from nuclei fall more often within introns and gene bodies, which pulls the ratio towards the middle, so it is less reliable for single-nucleus libraries.

##### Transcript-end panels

The human panel uses the 25 highest-ranked ubiquitously expressed genes that code for protein, have an exonic length of at most 2,500 nucleotides, and are not ribosomal protein genes, together with *MALAT1* and *NEAT1* as transcripts with reads concentrated at the 3’ end (27 genes in total). The length limit reflects the fact that 3’ chemistries concentrate their reads in roughly the last 500 nucleotides of a transcript. Ribosomal protein genes (*RPL* and *RPS* genes, *FAU, RACK1* and *RPLP0* to *RPLP2*) were excluded as their very abundant mRNAs would dominate the ratio. For each gene, the canonical cDNA was retrieved from Ensembl, or the longest transcript where no canonical transcript is defined. 50-mers were taken from the first 500 nucleotides (5’ end) and the last 500 nucleotides (3’ end) of the transcript. Low-complexity 50-mers, with fewer than three distinct bases or with one base making up more than 60% of the sequence, were discarded, and only 50-mers falling in exactly one combination of gene and end were kept, so that every hit identifies both. The human panel contains 22,027 50-mers (11,034 from 5’ ends and 10,993 from 3’ ends) from 26 of the 27 genes. The missing gene, *TMSB10*, has a transcript shorter than 500 nucleotides, so its two windows are identical and all its 50-mers were removed. The mouse panel uses six genes (*Actb, B2m, Gapdh, Malat1, Neat1* and *Tmsb4x*) and contains 4,902 50-mers. For 48 further species, the human gene list was applied to the longest transcript of each gene in the Ensembl cDNA set of the species, giving 2,154 to 22,183 50-mers from 3 to 25 genes. The human panel was evaluated on six runs whose library kit was documented, four 3’ and two 5’. The ratios were 0.63, 0.80, 0.81 and 0.95 for the 3’ runs and 0.04 for both 5’ runs, so the thresholds above separate all six. Two alternative panels were less suitable. A panel of six hand-picked genes separated the runs as well but gave no result for one 3’ run, and a panel of 40 genes filtered by Umap mappability did not separate them, with ratios between 0.00 and 0.32 for the 3’ runs.

#### Experiment-level calls

Seqout records the calls for each experiment, namely the species, sex, chemistry, bulk or single-cell geometry, cell or nucleus origin and transcript end, each with its confidence. When more than one run of an experiment is analysed, as in the deeper sex analysis, each call is the most frequent non-empty call among the runs. Ties are resolved in favour of the run analysed first.

#### Microbial and viral content

Seqout screens each run for sequence from viruses, bacteria and a few other microorganisms, which can indicate an infection, a contaminated cell culture, or contamination introduced by reagents. Unlike the characteristics above, this screen uses the whole run rather than its first reads, and is based on alignment to reference genomes rather than on exact matching of 50-mers.

##### Input

Seqout does not download the reads for this screen. It uses the unitigs of the run from Logan [22], a resource that has assembled every public run of the Sequence Read Archive. Unitigs are sequences assembled from the 31-mers of a run wherever the assembly is unambiguous, and each is annotated with the mean number of times its 31-mers occur in the reads. A run without Logan unitigs is recorded as not measured. The total number of reads in the run is taken from ENA.

##### Reference panel

The unitigs are aligned to a panel of reference genomes, each assigned to a class (detected organisms grouped in Supplementary Table S5). The *virus* class contains a curated set of human and mouse viruses, including herpesviruses, hepatitis viruses, HIV and HTLV, polyomaviruses, respiratory viruses such as SARS-CoV-2, influenza A and B and respiratory syncytial virus, enteroviruses, flaviviruses, lymphocytic choriomeningitis virus and the murine retroviruses MLV and MMTV, together with all human papillomavirus reference genomes of the Papillomavirus Episteme [145]. The animal papillomavirus genomes of the same resource form a separate class that serves as a negative control, since a hit in a human or mouse sample is a false positive. The bacterial classes contain human pathogens (*pathogen*), for example *Escherichia coli, Staphylococcus aureus, Klebsiella pneumoniae, Mycobacterium tuberculosis* and *Mycoplasma* and *Ureaplasma* species, normal vaginal flora (*flora*), common reagent contaminants such as *Cutibacterium acnes* and *Ralstonia pickettii* (*kitome*), and the cell-culture contaminants *Mycoplasma hyorhinis* and *Mycoplasma hyopneumoniae* (*culture*). Vector backbones (adeno-associated virus 2, the SV40 large T antigen and the Sendai virus used for reprogramming) and the PhiX174 sequencing control identify reagent-derived sequence. The panel is extended with organisms that infect the liver and biliary tree, among them hepatitis D virus, yellow fever virus, *Leptospira, Coxiella, Brucella* and *Bartonella* species, and the mitochondrial genomes of liver flukes, *Schistosoma* species, *Plasmodium falciparum* and *Leishmania donovani*. Whole genomes are used rather than 16S ribosomal RNA, which is too conserved to distinguish bacterial species from short unitigs.

##### Quantification

The unitigs are aligned with minimap2 in short-read mode, without secondary alignments. An alignment is kept if it has at least 40 matching bases and an identity of at least 95%. The threshold on matching bases lies above the level reached by spurious alignments. For each reference genome, Seqout sums the 31-mer mass of the aligned unitigs, ∑_*u*_*a*_*u*_(*l*_*u*_ − 30), where *a*_*u*_ is the mean 31-mer count and *l*_*u*_ the length of unitig *u*, and converts it to an estimated number of reads by dividing by 70, the number of 31-mers in a read of 100 bases. It also computes the breadth, which is the fraction of the reference genome covered by at least one alignment. For genomes of up to 50 kb, the covered bases are computed exactly by merging the aligned intervals, and for larger genomes they are approximated by 100 times the number of 100 bp windows containing an alignment.

##### Calls

Presence is called from breadth rather than from the number of reads, because many reads can pile onto a short region that a genome shares with other organisms, whereas a genome that is genuinely present is covered along much of its length. A virus with a genome of at most 300 kb is reported as evidence of the virus when at least 20% of its genome is covered, and as confirmed when at least 50% is covered. The 20% threshold was chosen on the animal papillomavirus negative control, where it detects 6.7 times as many viruses as the 50% threshold at the same rate of false positives. MLV, MMTV, HIV and HTLV require 50% coverage in all cases, because mouse genomes carry sequences related to MLV and MMTV and lentiviral vectors carry HIV and HTLV sequence, so lower coverage usually reflects the host genome or a vector rather than infection. Bacterial genomes are millions of bases long, so a bacterium or cell-culture contaminant is reported as present only when at least 20,000 bases and at least 30% of its genome are covered. Bacteria do not add poly(A) tails to their RNA and are captured mainly through internal priming of ribosomal RNA, so a negative bacterial result is weaker than a negative viral result. Organisms with read evidence in more than 20% of all measured runs, such as *E. coli* and *Cutibacterium acnes*, are treated as background from reagents or the environment and are not reported as findings. A run with fewer than 100,000 reads is reported as not measurable. When more than one human papillomavirus type passes, the call is marked as ambiguous between types.

### Lineage-resolved loss of chromosome Y

Loss of chromosome Y (LOY) was measured directly from the count matrices of public blood single-cell samples assembled through Seqout in three steps: assembling the cohort from the Seqout index, scoring every sample, and testing the scores.

#### Cohort assembly

Candidate samples were drawn from the Seqout index in a single query that joins the harmonised sample table, its provenance table and the read-derived calls, restricted to *Homo sapiens* samples for which a count matrix had been quantified. A sample entered the cohort query if its tissue ontology term was `UBERON:0000178` (blood), `UBERON:0002371` (bone marrow), `UBERON:0002106` (spleen), `UBERON:0012168` (umbilical cord blood), `CL:0000988` (haematopoietic cell) or `CL:2000001` (peripheral blood mononuclear cell), or any descendant of these in the ontology closure; or if its submitted tissue text contained one of 20 blood terms (blood, peripheral blood, whole blood, venous blood, peripheral blood mononuclear cell, buffy coat, leukocyte, white blood cell, bone marrow, cord blood, umbilical cord blood, spleen, lymphocyte, T cell, B cell, natural killer cell, monocyte, granulocyte, myeloid cell and haematopoietic stem cell); or, when no tissue was recorded at all, if its cell-type ontology term fell within the haematopoietic cell closure. Together with each sample we retrieved its harmonised attributes, the provenance of each attribute, the read-derived calls for that sample, and, for GEO samples with an age, the submitter’s own source and characteristics fields.

From 18,156 candidate samples (1,532 studies), samples were excluded based on five criteria, leaving 10,389 cohort samples from 973 studies (7,476 healthy and 2,913 diseased). First, samples with fewer than 200 cells were excluded, as were those with cell counts exactly matching standard barcode or spot grid sizes (737,280, 736,320, 6,794,880, 4,992, or 3,000,000), indicative of unfiltered barcode matrices (2,922 excluded). Second, libraries not corresponding to single-cell RNA-seq were excluded based on reported and read-derived assay annotations, and tissue and sample-type descriptions (359 excluded).

Third, transplant recipients were excluded by matching disease, phenotype, treatment and GEO characteristics text against terms including graft-versus-host disease, graft, transplant, HSCT, allogeneic, BMT, UCBT and SCT, because circulating blood cells after allografting can carry the donor’s genome (86 excluded). Fourth, cell lines, xenografts, organoids and pluripotent stem cell lines were excluded based on the harmonised cell line field and text searches across tissue, sample type, cell line and GEO source fields (2,410 excluded). Fifth, samples carrying any attribute whose provenance was Cellosaurus were excluded, as those values describe a cell line’s donor of origin rather than a primary study donor (1,990 excluded).

Samples were classified as healthy if no disease was reported, defined as an empty disease field or a value indicating healthy, control, or normal status. All remaining samples were classified as diseased.

A sample was assigned an exact age only if the submitter-provided value in the age column contained a numeric value accompanied by a time unit, or a bare numeric value in a column labelled *age* or *age range*. Values containing inequalities, age ranges, the term *adult*, or multiplexing-related annotations were not treated as exact ages, and ages reported in hours were discarded. The adult subset was defined as samples with an exact reported age between 18 and 120 years, inclusive.

Count matrices were fetched from GEO using the Seqout R package. We dropped samples in which fewer than 200 cells survived cell-level quality control (at least 200 detected genes and at most 20% mitochondrial counts) or whose matrix lacked at least four of seven housekeeping genes (*ACTB, GAPDH, RPL13A, RPLP0, TBP, PGK1, B2M*). Across the scored subset, 402 samples from 56 studies passed quality control. Among these, 261 had an exact submitter-reported age, 76 had a harmonised age that failed the exact-age criteria (such as age ranges), and 65 were retained from earlier age-independent scoring passes.

#### Sex from the count matrix

We determined the sex of each sample from the expression matrix. Counts were summed across cells and expressed as counts per million. A sample was called male when the ten Y-chromosome genes (*RPS4Y1, DDX3Y, UTY, USP9Y, EIF1AY, KDM5D, NLGN4Y, ZFY, TMSB4Y* and *TXLNGY*) summed to more than 10 CPM and *XIST* was below 20 CPM, and female when *XIST* was above 20 CPM and the Y genes summed to less than 10 CPM. Samples where sex could not be determined confidently were excluded. For general use, we developed *SexSeek*, an R package that extends this marker-based approach to bulk and single-cell count matrices from other species.

#### Lineage assignment

Cells were labelled by marker-panel scoring. Eight panels were scored with UCell [146] at a rank cutoff of 1,500: T (*CD3D, CD3E, CD3G, TRAC, TRBC2, IL7R, LCK*), NK (*GNLY, NKG7, KLRD1, KLRF1, PRF1, GZMB, NCAM1*), B (*MS4A1, CD79A, CD79B, BANK1, IGHM, TCL1A*), myeloid (*LYZ, CD14, FCN1, S100A8, S100A9, VCAN, CST3, FCGR3A*), dendritic (*FCER1A, CLEC9A, LILRA4, IRF8, CLEC10A*), erythroid (*HBB, HBA1, HBA2, ALAS2, SLC4A1*), platelet (*PPBP, PF4, ITGA2B, TUBB1*) and haematopoietic stem and progenitor (*CD34, MPO, ELANE, AZU1, PRTN3*).

Each cell was assigned to the panel with the highest UCell score, provided that the score was at least 0.10 and exceeded the second-highest score by at least 0.05. Cells failing either criterion were left unassigned. To account for the overlap in cytotoxic markers between NK and T cells, cells initially classified as NK cells were reassigned to the T-cell category if they had non-zero counts for any of *CD3D, CD3E*, or *CD3G*.

As a sensitivity analysis, the annotation was repeated using an alternative labelling method. For each cell, this method assigned the panel with the highest mean gene-wise *z*-score of log-normalised expression.

Y loss was scored for the T, B, NK, myeloid and dendritic lineages. A sample was scored per lineage only if it retained at least 800 cells, and a lineage within a sample only if at least 150 cells carried its label. Dendritic cells met this threshold in only 11 samples from six studies (three male and three female healthy donors, and zero studies with multiple donor ages), too few for statistical testing; dendritic cells were therefore excluded from all downstream comparisons and age models, leaving four lineages (T, myeloid, NK and B).

#### Y loss corrected for dropout

For a given set of cells, raw Y loss was defined as the fraction of cells with zero counts across all ten Y-linked genes. However, this fraction also increases when Y-linked genes are expressed at lower levels or sequenced at lower depth. To account for this, we estimated the expected dropout at a matched expression level using the sample’s own autosomal genes and subtracted it from the observed zero fraction.

The autosomal background excluded the ten Y-linked genes, mitochondrial genes, ribosomal protein genes, and *XIST* and *TSIX*. We evaluated 24 pooled-expression levels on a logarithmic grid spanning 0.05 CPM to 95% of the pooled expression of the ten most highly expressed background genes. At each level, we identified the 60 background genes whose expression was closest to one tenth of the target level, randomly selected ten of them, and recorded their pooled expression and the fraction of cells with zero counts across the selected panel. Five random draws were averaged at each level for whole-sample estimates and three for lineage-specific estimates, yielding a curve of expected zero fraction as a function of pooled expression. Random draws were seeded using the sample accession to ensure reproducibility across runs.

Each dropout curve was evaluated at a common reference Y-expression level, defined as the median pooled Y expression across lineages of healthy adult male donors younger than 40 years. Expected dropout at this reference level was obtained by linear interpolation, with values outside the observed curve range clamped to the nearest endpoint. Evaluating all curves at the same reference level ensures comparability across lineages. Corrected Y loss was defined as the observed zero fraction minus the expected zero fraction at the reference level. This corrected quantity is referred to as ‘own Y loss’.

To account for sample-level effects, such as sequencing depth and sample handling, that may affect all lineages within a sample, we also quantified Y loss relative to the sample’s T cells. This within-sample measure was defined as the difference between the corrected Y loss of each lineage and that of the corresponding T-cell population.

Samples with an exact reported age were grouped into donors using study accession, exact age, sex and disease status, collapsing repeated samples from the same donor within a study. For age-independent analyses only (donor-level lineage contrasts and negative-control checks), the 136 sex-called samples lacking an exact reported age (65 unaged samples and 71 with non-exact age strings) were treated as independent donors; none of these samples entered the reference Y-expression calculation or any age-slope model. Corrected Y loss values were averaged across samples within each donor and lineage before statistical testing, ensuring that each donor contributed only one observation per lineage.

Female donors were analysed as a negative control using the same procedure. Since female cells lack a Y chromosome, their zero fractions are expected to be close to one across all lineages. Differences in corrected Y loss between lineages therefore capture residual bias in the dropout correction rather than biological Y loss. This residual was required to remain within 0.02 of zero.

A bias-corrected estimate was also reported, defined as the difference between the male and female medians. Percentile 95% confidence intervals were obtained by independently resampling male and female donors 4,000 times. The two-sided bootstrap *P* value was calculated from the resampling distribution, with a minimum reportable value of 1*/*4,000. Lineage-specific medians and their percentile 95% confidence intervals were estimated using 2,000-draw donor-level bootstraps. Differences between each non-T lineage with at least five healthy donors (myeloid, NK and B) and the donor’s own T-cell population were assessed using a two-sided one-sample Wilcoxon signed-rank test, conservatively Bonferroni-corrected across all four planned non-T lineages (including dendritic cells), while the female-bias-corrected bootstrap *P* values were Bonferroni-corrected across the three tested non-T lineages.

#### Age models

Both readouts, lineage-specific own Y loss and excess Y loss relative to T cells from the same donor, were modelled as a function of donor age strictly among healthy male donors with an exact submitter-reported age. Of the 390 sex-called samples (53 studies), 370 met the per-sample and per-lineage cell-count thresholds above (excluding 13 with fewer than 800 cells and 7 with fewer than 150 cells in every scored lineage); 167 of these were healthy male samples (40 studies), of which 96 had an exact reported age (27 studies), collapsing to 78 unique donors. As studies differ in experimental protocols, sequencing depth, donor populations and age distributions, we accounted for study-level variation using fixed effects, fitting a linear model with age (in decades) as the predictor and study as a fixed effect, restricted to studies contributing at least two distinct donor ages (yielding 38 myeloid, 37 NK and 32 B donors across 8, 9 and 7 studies for excess Y loss across all ages, and 35, 34 and 29 adult donors). The reported age slope corresponds to the age coefficient, accompanied by its 95% confidence interval.

*P* values were Bonferroni-corrected separately within the two families of tested readouts: four own-Y-loss readouts (T, myeloid, NK and B) and three excess-Y-loss readouts (myeloid, NK and B relative to T). Models were fitted in two strata: all ages and adults (*≥* 18 years). Results and Fig. 5f, g report the all-ages slopes, with adult-only slopes given alongside in Results.

To assess robustness, each model was refitted after excluding donors older than 90 years and under each leave-one-study-out configuration. The resulting range of age slopes is reported alongside the corresponding full-model estimate. For visualisation, data points were centred on their respective study means, thereby displaying the same within-study age contrasts captured by the fixed-effects models.

### Gene name correction

Gene name correction has two parts. The first converts gene identifiers (for example, Ensembl `ENSG` identifiers) into gene symbols. The second part repairs gene symbols that spreadsheet software has converted into dates or numbers, by checking every possible reconstruction against the same kind of annotation. Both parts are implemented in *genevintage*, a standalone R [147] package.

#### Reference annotation index

Species and release detection both rely on a precomputed index of 9,612 gene annotation sets covering 360 species. Most of the index comes from the main Ensembl database, which contributes 9,392 annotation sets for 359 species, drawn from Ensembl releases 47 to 116. These include vertebrates as well as the model organisms that Ensembl hosts, such as *Drosophila melanogaster, Caenorhabditis elegans* and *Saccharomyces cerevisiae*. The remaining species, *Arabidopsis thaliana*, is indexed from Ensembl Plants releases 7 to 63. For human and mouse, the index also includes 163 GENCODE [139] annotation sets (human releases 3b to 50, mouse releases M1 to M39). From human release 16 and mouse release M2 onwards, each release is indexed twice, once for the primary-assembly gene set and once for the larger set that also includes scaffolds, patches and haplotypes. Earlier releases provide only the primary set. Human annotations on the NCBI36, GRCh37 and GRCh38 assemblies are indexed separately. For each annotation set, the index records four summary values that together act as its fingerprint. These are the number of genes *n*, the 90th percentile *q*_90_ and the maximum *q*_max_ of the numeric parts of its identifiers, and the highest gene version number *v* .

#### Identifier normalisation and scheme recognition

Processing pipelines often add decorations to identifiers, which are removed as the first step in our pipeline. Text appended after `!`, `|` or `__` (e.g., `ENSG00000141510!TP53`) is stripped, while genuine Ensembl tags such as `_PAR_Y` are kept. Version suffixes (e.g., the `.16` in `ENSG00000141510.16`) are separated and recorded, so that matching works whether or not the input and the annotation are versioned. Each label is then assigned by regular expression to one of eight identifier schemes. These are Ensembl, FlyBase [148], WormBase [149], TAIR [150], SGD [151], Xenbase [152], RefSeq [153] and NCBI Entrez Gene [154]. Since release detection relies on identifier numbers increasing over time, each scheme is also classed as *numerically ordered* if more than 90% of its identifiers consist of a prefix followed by a single run of digits. TAIR and SGD identifiers embed the chromosome in the middle of the identifier, so these schemes are not ordered.

#### Species detection from identifiers

Since annotation release detection compares the input only against releases of a single species, the species must be known first. When it is not supplied, Seqout determines it from the identifiers. Each species in the index has a characteristic identifier pattern. For Ensembl, this is the species stem between `ENS` and the feature letter, such as `ENSMUS` for mouse. Seqout computes, for each species, the fraction of input identifiers that match its pattern, and ranks species by this fraction. Several genomes can share an identifier space (for example, mouse strains or dog breeds) and therefore tie. Such ties are broken by four criteria, applied in order. (i) The species with the longer matching prefix ranks higher. (ii) *Reach* assesses whether any release of the species contains identifier numbers at least as large as the maximum number observed in the input. (iii) *Fit* measures how closely the size of the input matches that of a complete gene set for the species. Let *n*_obs_ denote the number of unique input identifiers and *n*_*r*_ the number of genes in release *r* of the species. Fit is defined as min_*r*_ |log(1 + *n*_*r*_) *−* log(1 + *n*_obs_)|, where the minimum is taken over all indexed releases of the species. Lower fit values receive higher rankings. This criterion is informative only when the input represents a complete gene set, such as the row identifiers of a count matrix. (iv) Any remaining ties are broken by alphabetical order of species name, so that the ranking is reproducible. The highest-ranked species is selected and used for release detection and conversion. The user is warned when fewer than 50% of identifiers match the selected species, and when a second species with a different identifier prefix matches at least 10% of identifiers.

#### Annotation release detection

We choose the release in two steps. Releases that could not have produced the input are first excluded. The remaining releases are then ranked by how closely they resemble the input.

##### Exclusion

For each release *r*, we record *q*_max,*r*_, the largest numeric identifier, and *v*_max,*r*_, the highest gene version. For the input, we determine *m*_obs_, the largest identifier number, and *v*_obs_, the highest gene version. Since annotation databases generally assign identifier numbers and gene versions in increasing order, releases predating these assignments cannot contain them. A release *r* is excluded if *q*_max,*r*_ < 0.999 *m*_obs_ or *v*_max,*r*_ < *v*_obs_. The 0.1% tolerance accounts for occasional retirement of the highest-numbered genes, which can slightly reduce the maximum identifier number in later releases. For five species (*Camarhynchus parvulus, Corvus moneduloides, Melopsittacus undulatus, Ovis aries* and *Takifugu rubripes*), *q*_max,*r*_ falls by more than 1% between consecutive releases on the same assembly. The identifier-number test is skipped for these species as it would otherwise exclude valid releases.

##### Ranking

The releases that were not excluded are ranked by how closely their fingerprint matches the input. For release *r*, let *n*_*r*_ be its number of genes and *q*_90,*r*_ the 90th percentile of its identifier numbers. Let *n*_obs_ and *q*_90,obs_ be the same quantities for the input. The distance between release *r* and the input is quantified as

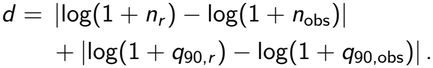

##### The first term compares gene counts

It uses a log scale so that a difference is judged relative to genome size. The second term compares how far the identifier numbers extend. It separates releases with similar gene counts but different identifiers, for example consecutive releases where some genes were added and others retired. The 90th percentile is used instead of the maximum because a few unusually high numbers can shift the maximum but barely change the percentile. For identifier schemes whose numbers are not assigned in increasing order, the second term is meaningless, so it is dropped, and so is the identifier-number exclusion test.

##### The release with the smallest distance is selected

Seqout warns when this release is the oldest or newest in the index for its annotation family, as the true release may lie outside the indexed range. If every release is excluded, which usually means the identifiers were merged from several releases, conversion stops instead of proceeding with an inconsistent annotation.

#### Annotation retrieval

The gene annotation (GTF) for the selected species, release, assembly and annotation family is streamed from the Ensembl, Ensembl Genomes or GENCODE FTP servers and decompressed in chunks. Only gene records are kept, so the full file is never written to disk. For assemblies whose annotation stopped being updated at an earlier release (e.g., human GRCh37, frozen at Ensembl release 87), that final annotation is used. The identifier, symbol, location, version and biotype of each gene are parsed, reading GENCODE’s `gene_type` attribute where Ensembl uses `gene_biotype`. The resulting table is cached locally, so each annotation is downloaded only once.

#### Identifier-to-symbol conversion

Identifiers are matched to symbols with version suffixes removed from both of them. An identifier that is missing from the release, or whose gene has no symbol, is kept as it is, so that every feature still has a usable label. If an identifier has more than one symbol in the annotation, the first is used and a warning is raised. A warning is also raised when fewer than half of the identifiers map, as this suggests the wrong species or release. Distinct identifiers can share a symbol, so matrix row names are made unique. A duplicated symbol is suffixed with its original identifier, and any duplicates that remain receive a numeric suffix.

#### Repair of spreadsheet-corrupted gene symbols

Each value is first cleaned of a leading apostrophe (used to force text entry in a spreadsheet), surrounding quotation marks and any trailing time of day. It is then tested against seven conversion patterns, applied in the order listed. (i) Day-month dates (`9-Sep`, `01.Mar`). (ii) Month-day dates (`Sep-9`, `Sep 15`). (iii) Day-month-year dates with a two- or four-digit year (`1-Mar-2019`). (iv) ISO dates (`2019-03-01`). (v) All-numeric dates (`9/3/2019`), which are read as both day/month and month/day because the spreadsheet’s locale is unknown. (vi) Five-digit Excel date serials, which are converted to calendar dates using Excel’s epoch of 30 December 1899. Zero-padded five-digit serials of 60 or below are ignored because they fall on or before Excel’s non-existent date of 29 February 1900. (vii) Scientific notation (`2.310009E+19`). Patterns (i) to (iii) accept `-`, `/`, `.` or a space as the separator, and full or abbreviated month names. Years are discarded.

##### Candidate generation

Each corrupted value is expanded into the list of gene symbols that could have produced it. For a value recognised as a date, we recover the month and the day and combine them to produce candidates. Excel reads several different spellings as the same month, so each month contributes all of its spellings. These are *MARCH, MARC* and *MAR* for March, *SEPT* and *SEP* for September, and the three-letter abbreviation for every other month. Each spelling is joined to the day to form a candidate, so `1-Mar` yields *MARCH1, MARC1* and *MAR1*.

Many of the affected genes have since been renamed by their nomenclature authorities, so the corrupted value may come from an older spelling of a gene that now has a different symbol. To cover these, Seqout includes a rename table that maps previous gene symbols and aliases to current symbols. The rename table was compiled from the nomenclature authority for each species, which is HGNC [38] for human, MGI [155] for mouse and ZFIN [156] for zebrafish. Each candidate is looked up in the rename table for the dataset’s species. When a candidate is listed as a previous symbol or alias, its current symbol is added to the candidates alongside the original spelling, because older annotation releases still use it and the annotation check described below decides which spelling applies. The rename table covers both respellings (e.g., *SEPT9 → SEPTIN9, MARCH1 → MARCHF1, DEC1 → DELEC1*) and outright renames that cannot be inferred from the spelling (e.g., *SEP15 → SELENOF, MARC1 → MTARC1*).

For values in scientific notation, Seqout attempts to reconstruct the original RIKEN clone name converted by Excel. For example, Excel interprets a clone name such as `2310009E13` as a number and displays it in scientific notation as `2.310009E+19`. Given a displayed value of the form *a*.*b*E+*e*, Seqout reconstructs the clone name by concatenating the digits of *a* and *b*, followed by `E` and the adjusted exponent *e −* |*b*|, where |*b*| denotes the number of digits in *b* (after the decimal point). The reconstruction can be done only when all digits of the original clone name are preserved in the displayed value. If Excel has rounded the value (e.g., displaying it as `2.31E+19`), thus losing some of the original digits, the original clone name cannot be recovered.

##### Candidate selection

Seqout compares candidates case-insensitively against gene symbols in the reference annotation retrieved as described above. The species and annotation release can be specified explicitly; otherwise, they are inferred from stable identifiers in the feature set. Correction candidates absent from the annotation are not considered. When multiple candidates remain, Seqout further filters them by excluding genes already represented elsewhere in the feature set by a non-corrupted symbol, as these genes cannot correspond to the corrupted value. Seqout confirms a value only when exactly one correction candidate remains after filtering. Values with multiple correction candidates are classified as ambiguous, while those with no candidates are classified as unresolved.

### Read-level verification of cell-therapy and single-cell cohorts

Index hopping and FASTQ header verification. We performed read-level verification of 690,757 quantified runs across 21,817 single-cell and single-nucleus studies following the procedure described under *Microbial and viral content*. We excluded COVID-19 studies by searching for variations of SARS-CoV-2 text in project titles and abstracts. For a run to be labelled as SARS-CoV-2 ‘bleed-through’, we required at least 50 viral reads to map with at least 5% genome breadth. Overall, pentimento profiled 465,598 post-2020 non-COVID runs from 14,684 studies and 140,381 pre-2020 runs from 1,644 studies as a negative control (zero hits; exact two-sided 95% Poisson upper bound 3.6889*/N*, where *N* = 140,381). We fitted a logistic regression model for the odds of bleed-through, controlling for release year and log(1 + total reads), with study-clustered standard errors using `sandwich::vcovCL` (HC1 [157]) in R.

Interestingly, our analysis revealed that SRA instrument fields do not always match the FASTQ headers. We parsed FASTQ headers to check hardware serial-number prefixes in 153 runs (70 unflagged runs and 83 viral hits) annotated as NovaSeq X or NextSeq 2000. To account for this misannotation, we rescaled each platform’s SRA-labelled rate by the ratio of the header-verified true-platform fraction among viral hits to that among unflagged baseline runs. Confidence intervals (95%) were generated using 100,000 Monte Carlo simulations, in each draw sampling the raw rate from its study-clustered normal approximation and independently sampling the two header-verified fractions from Beta distributions given the observed counts, then taking the 2.5th and 97.5th percentiles of the resulting corrected rates.

#### Single-cell infection verification and ACT census

To align the raw FASTQ reads from microbial-flagged runs, we used all reads rather than streaming the first 50,000. Specifically, we downloaded reads using `vdb-dump` [158] and aligned them with `minimap2`. For a microbe to be considered a candidate for infecting live single cells, it had to pass four filters: (1) the mapping rate of reads against the microbial genome had to exceed that against the host (human) genome; (2) reads had to lie outside masked vector loci and cover at least 1% of the microbial genome; (3) at least 10% of microbial reads had to match live cell barcodes from the same library (the random overlap between two unrelated 10x libraries is 1.88%); and (4) at most 10% of microbial reads could map to Read 1 of the library. A microbial detection was classified as intracellular only when at least 50% of reads carried a live cell barcode, and as extracellular or ambient when 10% to *<* 50% of reads carried live barcodes. These thresholds were learned from a curated cohort (Supplementary Fig. S10a, b).

#### Quantification of the adoptive cell therapy samples

For the adoptive cell therapy samples, namely CAR-374 (SRR30750043), CAR-369 (SRR30750044), MEL03 (SRR25932629), GSE291599 (GSM8838248 and GSM8838249) and GSE291443 (SRR32621890 and SRR32621889), we aligned raw reads using STARsolo v2.7.11b [74, 75] with the parameter `-soloCellFilter EmptyDrops_CR` [159]. For reference annotation, we concatenated human GRCh38 sequence (GENCODE v50 annotation) with complete RefSeq genomes for HHV-6B (`NC_000898.1`), EBV (`NC_007605.1`) and *M. hyorhinis* (`NC_014448.1`). Only uniquely mapped reads (`NH=1`) were retained for downstream analysis.

For differential gene expression analysis, we took a conservative approach and retained cells that had at least 100 HHV-6B UMIs. This retained 12 cells in CAR-374 and 14 cells in CAR-369. Given that cells carrying no HHV-6B were far more numerous, we selected 20 control cells per HHV-6B-positive cell, matched for *CD4* and *Abecma* (CAR) status by nearest-neighbour matching on log_10_(host UMIs). Differential expression was performed using a two-sided Mann–Whitney *U* test with Benjamini–Hochberg correction (FDR *<* 0.05). For sensitivity analysis, we permuted the cell labels 10,000 times within each group to calculate empirical *P* values, repeated the analysis leaving out one HHV-6B-positive cell at a time, and also tested five-marker activation and cell-cycle matching (adding *IL2RA, TNFRSF4* and *MKI67*) and a *≥* 20-UMI threshold (Supplementary Fig. S11f, g). We used the `enrichGO` function from clusterProfiler [160] to perform Gene Ontology over-representation analysis with the 9,651 expressed T-cell genes as the background set and `minGSSize` = 10. We also tested for coordinated expression shifts across ten GO Biological Process [161] gene sets by comparing each set’s average shift against 10,000 random label permutations within matched groups (Supplementary Fig. S11g). Because strongly co-expressed genes can inflate pathway enrichment, we measured co-expression within each set in control cells using the variance inflation factor, 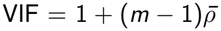, where *m* is the number of expressed genes in the set and 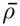 is their mean pairwise correlation.

#### Cellular versus extracellular localisation of bacterial reads

We used our previously applied STARsolo alignment workflow to determine if the bacterial reads in human single-cell samples originate from intact cells. We used five clinical bacterial runs (SRP584945, SRP438726 [162], SRP341560 [163], SRP354676 and SRP281212, which capture *Mycoplasma hominis, Ureaplasma parvum* and *Fusobacterium nucleatum*) along with the seven viral and *M. hyorhinis* cell-therapy runs (Supplementary Fig. S12). We classified droplets as (i) intact human cells (*≥* 500 host UMIs and *≥* 200 host genes), (ii) damaged human cells (*≥* 500 host UMIs and *<* 200 host genes), (iii) microbial clumps (*<* 500 host UMIs and *≥* 100 microbial UMIs), or (iv) ambient droplets (*<* 500 host UMIs and *<* 100 microbial UMIs). For each run, we quantified the relative distribution (percentage) of microbial or viral UMIs across the four categories (Supplementary Fig. S12a). For intact human cells, we used a naive *≥* 1-UMI threshold to define the percentage of cells marked positive and compared it against a background cutoff set at the 99.9th percentile of positive non-human droplets (*<* 500 host UMIs; Supplementary Fig. S12b). To assess whether bacterial load varies across cell types among intact cells, we also compared mean bacterial UMIs per 1,000 host UMIs across intact urinary cell types in SRP438726 (Supplementary Fig. S12c).

Finally, to test for within-sample differential expression in SRP438726 macrophages (*M. hominis* and *U. parvum*, pooled and separately) and *M. hyorhinis*-contaminated CAR-iNKT T cells (GSE291443 [164]), we paired each bacteria-positive cell 1:1 with a bacteria-negative control cell and used a two-sided paired Wilcoxon test (Benjamini–Hochberg FDR *<* 0.05). We compared four matching schemes: broad marker filtering; lineage purification followed by 1:1 matching on sequencing depth and mitochondrial fraction; and lineage purification followed by matching within *k* = 4 or *k* = 8 transcriptional subclusters (Supplementary Fig. S12d, e).

#### Expression and read-level analysis of *APOE3* Christchurch brain data (GSE206744)

To investigate the undeclared HSV-1-positive samples in GSE206744 [85], we performed two complementary analyses using both the GEO-deposited SAVER-imputed expression matrices [165] and the raw sequencing reads across all three brain regions (frontal cortex, hippocampus and occipital cortex). The expression matrices contain a total of 5,483 nuclei, which were normalised using `SCTransform` [166] (`vst.flavor=“v2”`) in Seurat [52]. We used the first 30 principal components to generate the UMAP, and used the SCTransform-normalised counts to visualise female *XIST* and relative marker expression. For the retinal score, we used the `AddModuleScore` function in Seurat to compute a 12-gene score from *EYS, CRX, OTX2, OTX2-AS1, NRL, RCVRN, PRPH2, ROM1, GNAT1, VSX2, RAX* and *SIX3* (Supplementary Fig. S13a–c).

#### We also examined the raw reads from all three sequencing runs

The indexes associated with the three regions were different: frontal cortex (SRR19792156; 10x single index `SI-GA-C11`), hippocampus (SRR19792155; `SI-GA-C12`) and occipital cortex (SRR19792154; `SI-GA-D11`). We aligned the raw reads to HSV-1 (`NC_001806.2`) using `minimap2` (`-x sr -secondary=no`; MAPQ *≥* 20) and ensured they came from valid single cells by matching their 16-bp Read 1 cell barcodes against the deposited cellular barcodes (Supplementary Fig. S13d). To distinguish endogenous infection from contamination by co-sequenced libraries, we used the Logan unitigs from each run and measured their coverage breadth across the 720-bp eGFP coding sequence of the recombinant HSV-1 strain *Patton-GFP-US11* (`MF959544.1` [87]). Similarly, we quantified the *k*-mer share of the wild-type *APOE* R136 allele (`CGC`) relative to the patient’s homozygous Christchurch R136S allele (`AGC`). Finally, to rule out lane-level index hopping, we aligned the raw reads from each run to Zika virus (`PRVABC59`, `NC_035889.1`) and counted viral reads whose Read 1 structure did not match an expected 10x 3^*′*^ v3 library (Supplementary Fig. S13g).

## Data availability

Seqout is accessible at https://seqout.org. The harmonised sample metadata and the Seqout metadata index, in Parquet format, are available directly at https://seqout.org/data, on Zenodo at https://doi.org/10.5281/zenodo.23728345, on Hugging Face at https://huggingface.co/datasets/saketlab/seqoutDB and on AIKosh at https://aikosh.indiaai.gov.in/web/datasets/details/seqoutdb.html.

## Code availability

The code behind Seqout is organised into the following repositories:

- **Web interface:** https://github.com/saketlab/seqout-web
- **Backend server:** https://github.com/saketlab/seqout-server
- **Data ingestion and sample metadata harmonisation pipeline:** https://github.com/saketlab/seqout-ingestion
- **yuj**, used to distribute LLM enrichment across multiple machines: https://github.com/saketlab/yuj
- **preflightx**, a command-line tool used to run pentimento’s read-level checks: https://github.com/saketlab/preflightx (also available as a WebAssembly web application at https://preflightx.saketlab.org)
- **genevintage**, an R package used for gene identifier conversion and gene name correction: https://github.com/saketlab/genevintage
- **SexSeek**, an R package used to infer sex from count matrices: https://github.com/saketlab/SexSeek
- **Seqout R package and Python library:** https://github.com/saketlab/seqout
- **Seqout MCP server:** https://seqout.org/mcp (also available in Anthropic’s Claude plugins directory at https://claude.ai/directory/seqout)
- **Agent skills for Seqout:** https://github.com/saketlab/seqout-skills
- **Scripts to reproduce the analyses in this paper:** https://github.com/saketlab/seqout-paper-reproducibility

The R package and Python library search Seqout and retrieve study metadata programmatically. For example, the following code searches for human liver cancer single-cell RNA-seq studies and retrieves the samples of one study. In Python (installed with `pip install seqout`):

~~~
**from** seqout **import** connect
sq = connect()
hits = sq.search(“liver cancer scRNA”,
                 organism=“Homo sapiens”)
samples = sq.get(“GSE151530”).samples
~~~

In R (installed with `install.packages(“seqout”)`):

~~~
**library**(seqout)
hits **<-** SeqoutSearch(“liver cancer scRNA”,
                                         organism = “Homo sapiens”)
samples **<-** SeqoutGet(“GSE151530”)**$**samples
~~~

Both clients also return the harmonised sample metadata of a study, the microbial detections that pentimento reports for a sample or a cohort, and the count matrices among a study’s supplementary files as AnnData or Seurat objects. In Python (the count readers are installed with `pip install “seqout[counts]”`):

~~~
**from** seqout **import** (SeqoutListCounts,
                                    microbe_detections)
*# Harmonised sample metadata*
enriched = sq.get(“GSE151530”).enriched.to_df()
*# Microbes in one sample, or in a cohort*
microbes = sq.microbes(“DRS062453”).to_df()
cohort = sq.sample_search(microbe=“HPV”,
                          limit=20)
detections = microbe_detections(cohort)
*# Counts of one sample as AnnData*
counts = SeqoutListCounts(“GSE297547”)
adata = counts.anndata(sample=“GSM8994520”)
~~~

In R:

~~~
*# Harmonised sample metadata*
enriched **<-** SeqoutGet(“GSE151530”)**$**enriched
*# Microbes in one sample, or in a cohort*
microbes **<-** SampleMicrobes(“DRS062453”)
cohort **<-** SampleSearch(microbe = “HPV”,
                                   limit = 20)
detections **<-** MicrobeDetections(cohort)
*# Counts of one sample as a Seurat object*
counts **<-** SeqoutListCounts(“GSE297547”)
obj **<-** Seqout2Seurat(counts,
                           **sample** = “GSM8994520”)
~~~

Documentation is available at https://seqout.org/cli/python for the Python library and https://seqout.org/cli/R for the R package. Instructions for setting up the Seqout MCP server are available at https://seqout.org/mcp.

## Disclosures

All text, analyses and methods were drafted and designed by the authors. Claude Code (Anthropic; Opus and Fable models) was used to assist with developing and debugging the software and analysis scripts and also to audit the analysis code against the manuscript text. The authors reviewed and tested the AI-assisted code and all edited text. The authors take full responsibility for the content of this work. The language models that form part of the Seqout harmonisation pipeline are described in Methods.

## Acknowledgements

We thank members of the Saket Lab at IIT Bombay for helpful discussions and feedback on earlier drafts of the manuscript. We also thank the wider genomics community for making their data publicly available, and the teams who maintain public sequencing archives for sustaining these resources. We would also like to thank all early adopters of seqout.org for feedback and suggestions.

## Funding

S.C. acknowledges funding from the Anusandhan National Research Foundation (ANRF/ECRG/2024/006839/LS and ANRF/AISE/2025/001295/AIBLS), the GKII-JHU KCDH Breakthrough Grant from the Gupta-Klinsky India Institute and the Koita Centre for Digital Health, Koita Foundation and the Technology Innovation Hub, IIT Bombay. A.M. acknowledges scholarship support from the Ministry of Education, Government of India.

## Author contributions

A.M. and S.C. conceived the study, designed the analyses and wrote the manuscript. A.M. and S.C. designed the website. A.M. and M.R. wrote the ingestion pipeline with input from S.C.

## Notes

https://seqout.org/

https://seqout.org/cli

http://seqout.org/mcp

https://seqout.org/data

https://doi.org/10.5281/zenodo.23728345

https://github.com/saketlab/seqout

https://github.com/saketlab/seqout-ingestion

https://github.com/saketlab/seqout-paper-reproducibility

### Competing Interest Statement

The authors have declared no competing interest.

