## Supplementary Figures and Tables for "Assembling harmonised and read-verified cohorts across public sequencing archives"


Aniruddha Mukherjee[1]

Mukesh Reddy[2]

Saket Choudhary[3,✉]

[1] Department of Biosciences & Bioengineering, [3] Koita Centre for Digital Health,
Indian Institute of Technology Bombay, Powai, Mumbai, Maharashtra, India 400076
[2] Department of Biotechnology, National Institute of Technology Warangal
Hanamkonda, Telangana, India 506004
✉ saketc@iitb.ac.in

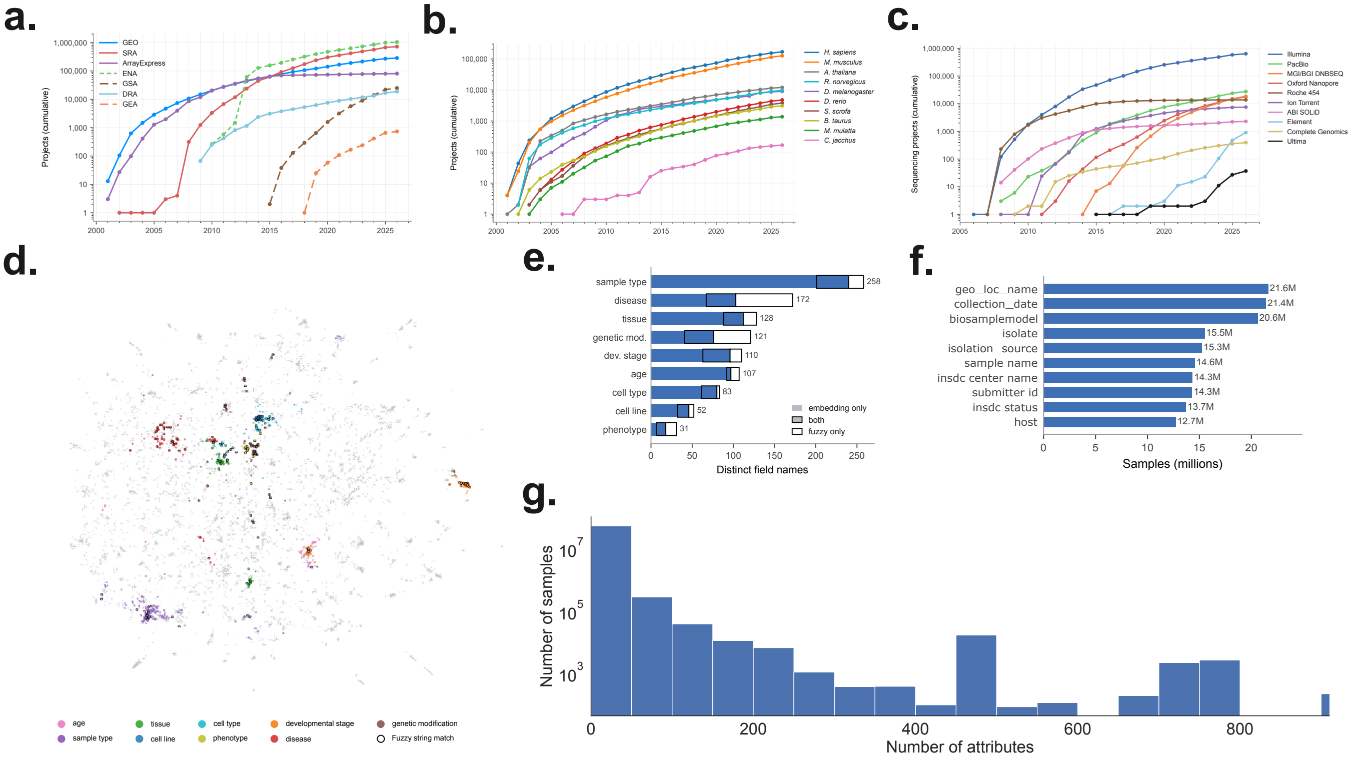


**Supplementary Figure S1. Growth of public sequencing archives and heterogeneity of submitter metadata.**
**a.** Cumulative number of projects in each archive by year of first public release, on a log scale. **b.** Cumulative number of projects for ten model organisms across all archives. Projects linked across archives are counted once. A project is counted for an organism if any of its records lists that organism as the submitted sample organism, and it is dated by its earliest release. **c.** Cumulative number of INSDC sequencing studies (SRA, ENA and DDBJ) by sequencing platform. A study that used several platforms is counted for each; BGISEQ and DNBSEQ are pooled. **d.** UMAP projection of the 20,000 most frequent submitter field names, based on the number of samples carrying each name, using medembed-large [S1] embeddings. Coloured points are names captured by the embedding route for one of nine attributes (cosine similarity $> 0.8$ to that attribute's anchor terms). Points outlined in black are also reached by fuzzy string matching (token-sort ratio $\geq 75$). **e.** Number of distinct field names among the 20,000 reached for each attribute: by the embedding route only, by both routes, or by fuzzy matching only. **f.** The ten most frequent field names, by number of samples carrying them. **g.** Number of metadata attributes per sample across GEO, SRA and ArrayExpress. Bins on the x axis are 50 attributes wide and the y axis is on a log scale. The rightmost bar is a single SRA study (*SRP064400*, 229 samples) that recorded per-sample gut microbiome abundances of 548 species, 147 genera and 74 families, each as a separate attribute.

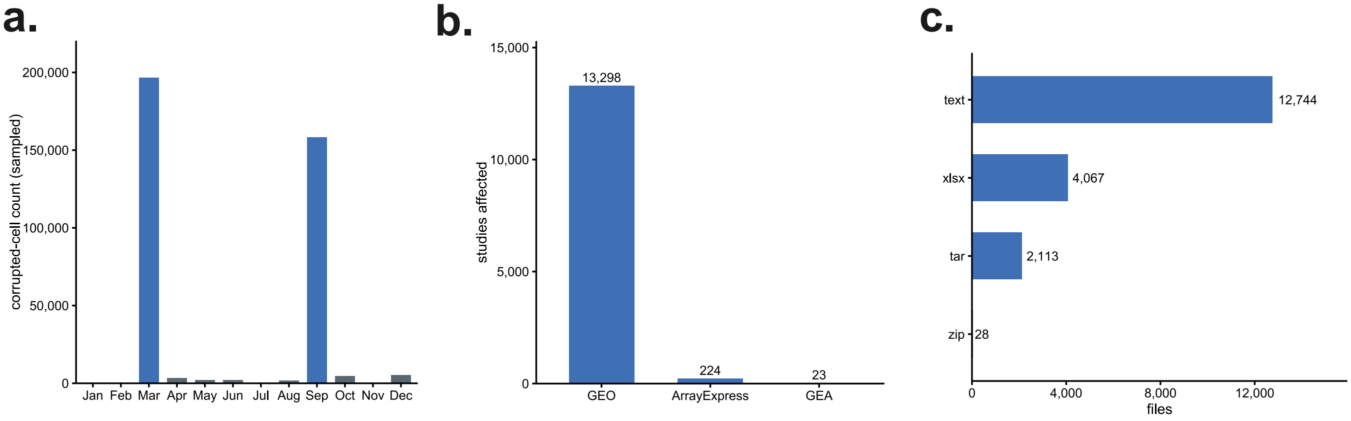


**Supplementary Figure S2. Spreadsheet corruption of gene symbols in published supplementary files.**
**a.** Corrupted cells by the calendar month their value encodes, counted over the distinct corrupted values recorded for each file. March (196,771) and September (158,437) together account for 94.9% of the 374,315 month-encoding cells, because *MARCH*/*MARCHF* and *SEPT*/*SEPTIN* are the largest gene families whose symbols Excel reads as dates. **b.** Studies affected in each archive scanned. **c.** Affected files by deposited file format. Plain-text formats (12,744 files) outnumber `.xlsx` (4,067), consistent with corruption being introduced once in a spreadsheet and then exported to plain text; `.tar` (2,113) and `.zip` (28) archives are counted separately.

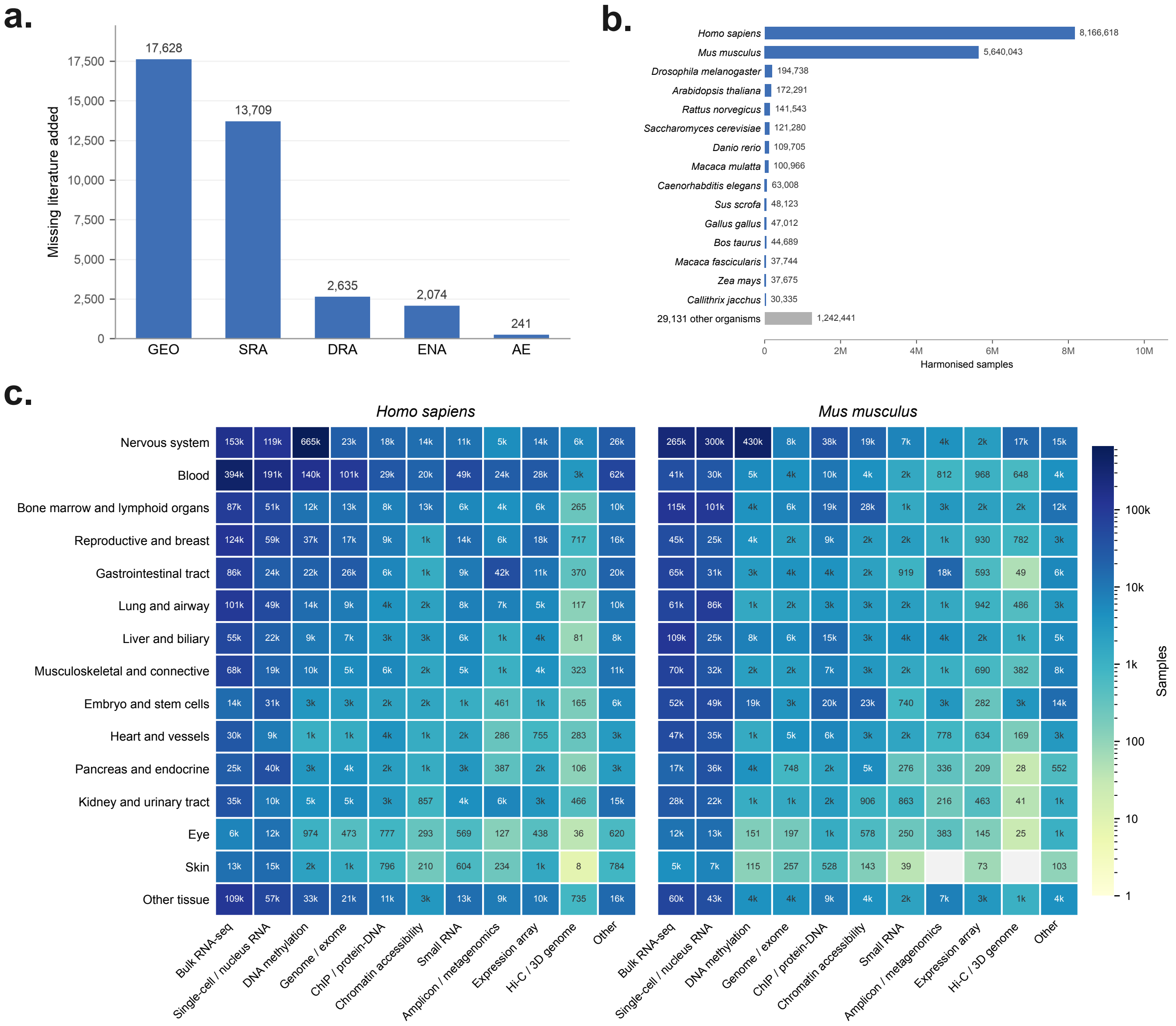


**Supplementary Figure S3. Publication links recovered, and the organism, tissue and assay composition of harmonised samples.**
**a.** Number of records in each archive to which Seqout links a publication that the archive's own records do not carry. GSA and GEA are omitted, as Seqout adds no publications to either. **b.** Coverage of sample harmonisation across different organisms. **c.** Number of deduplicated harmonised samples by tissue system (rows) and assay family (columns), for human (left) and mouse (right). Colour shows sample counts on a log scale shared by both panels, cells are labelled with counts, and empty cells are grey. Cell-line samples are excluded.

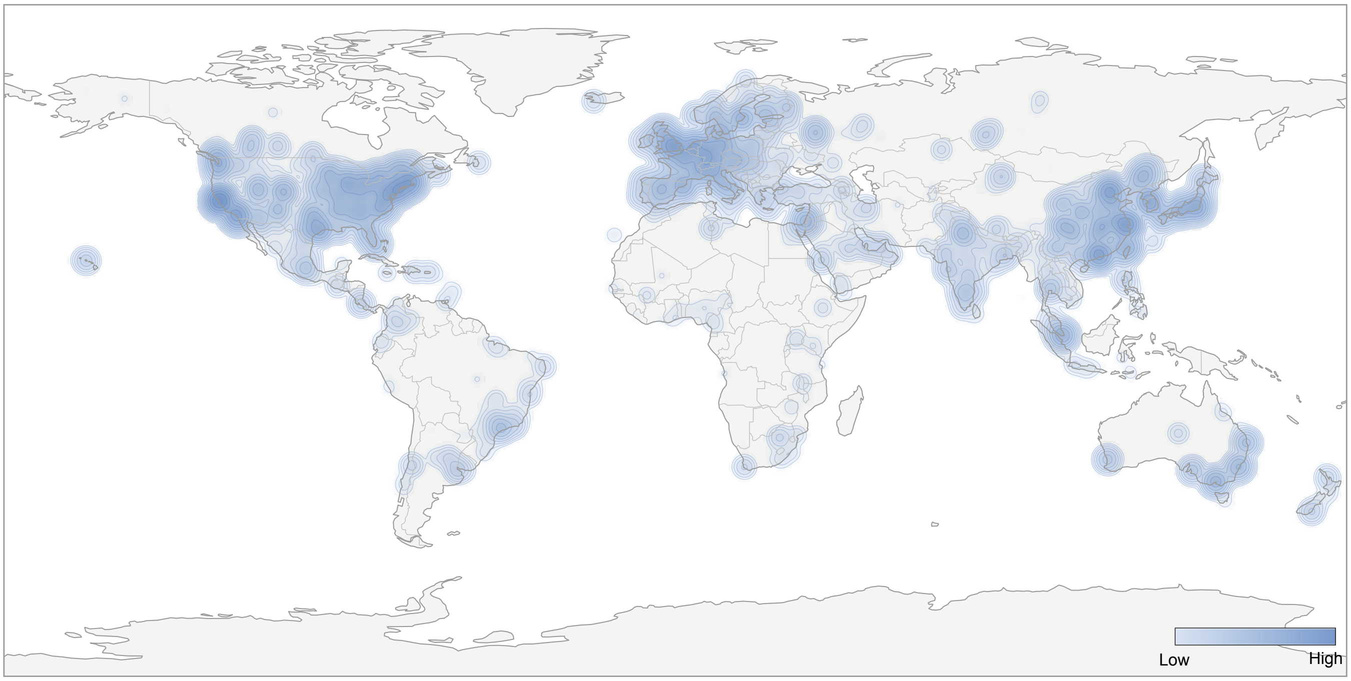



**Supplementary Figure S4. Geographic distribution of human sequencing projects.**
Density of *Homo sapiens* projects by submitting-institution location. Each project was assigned to the geocoded location of its submitting centre, yielding 185,053 projects across 7,591 distinct locations. Projects attributed to archival repositories (e.g., GEO) rather than laboratories were excluded. Counts were aggregated on a $0.25^\circ$ grid and smoothed using a Gaussian kernel ($\sigma \approx 1.5^\circ$). Density is shown on a logarithmic scale spanning four orders of magnitude below the peak, with iso-density contours. Colour intensity indicates relative project density. Equirectangular projection.

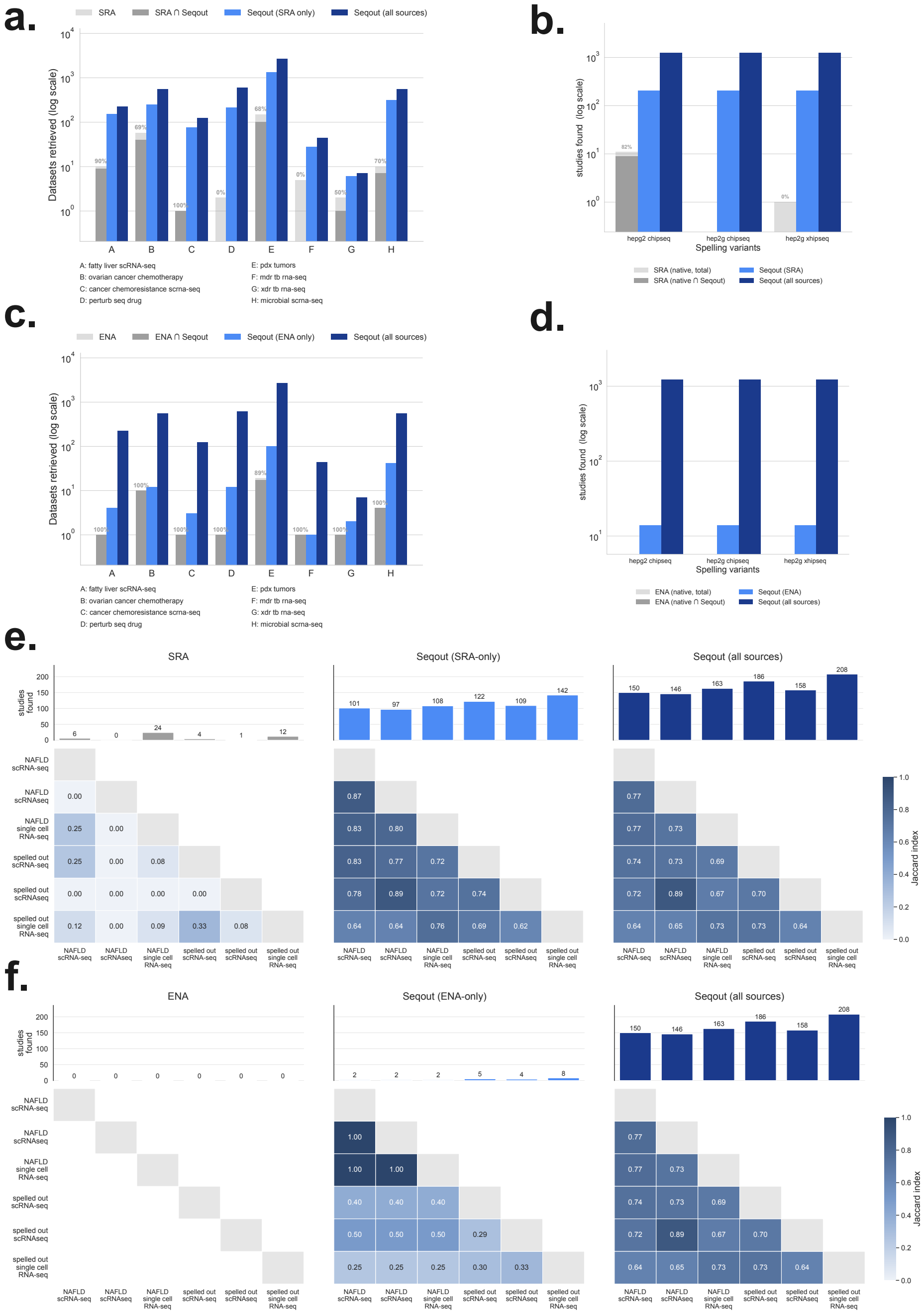


**Supplementary Figure S5. Seqout compared with native SRA and ENA search.**
**a.** Studies retrieved for eight example queries (A to H) by NCBI’s native SRA search, Seqout restricted to SRA, and Seqout across all sources. The faded grey bar represents the number of studies that native SRA search returns. The solid grey bar overlay represents the share Seqout also returns, and the percentage above is that share. **b.** Spelling robustness on SRA. Native search finds 11 studies for “hepg2 chipseq”, and none when the cell line is misspelled as “hep2g”. It returns a single unrelated study when “chipseq” is also misspelled. Seqout returns the same 205 SRA studies, and 1,235 across all sources, for all three spellings. **c.** As (a) for ENA, counting only studies submitted directly to ENA (ERP accessions). **d.** As (b) for ENA. Native ENA search returns no studies submitted directly to ENA for any of the three spellings, while Seqout returns 14 ENA studies for each. **e.** Agreement between six variants of the same query, crossing two variants of a disease name (NAFLD and non-alcoholic fatty liver disease, shown as “spelled out”) with three spelling variants of an assay. The top row shows the number of studies each wording returns. The heatmap gives the Jaccard index between the result sets of every pair of wordings. **f.** As (e) for ENA. Native ENA search returns no studies submitted directly to ENA for any wording, so its heatmap is empty. Seqout returns 2 to 8 ENA studies. Native searches were restricted to studies already public when the Seqout index used for the comparison was built. The y-axes of the bar charts in (a) to (d) are log-scaled.

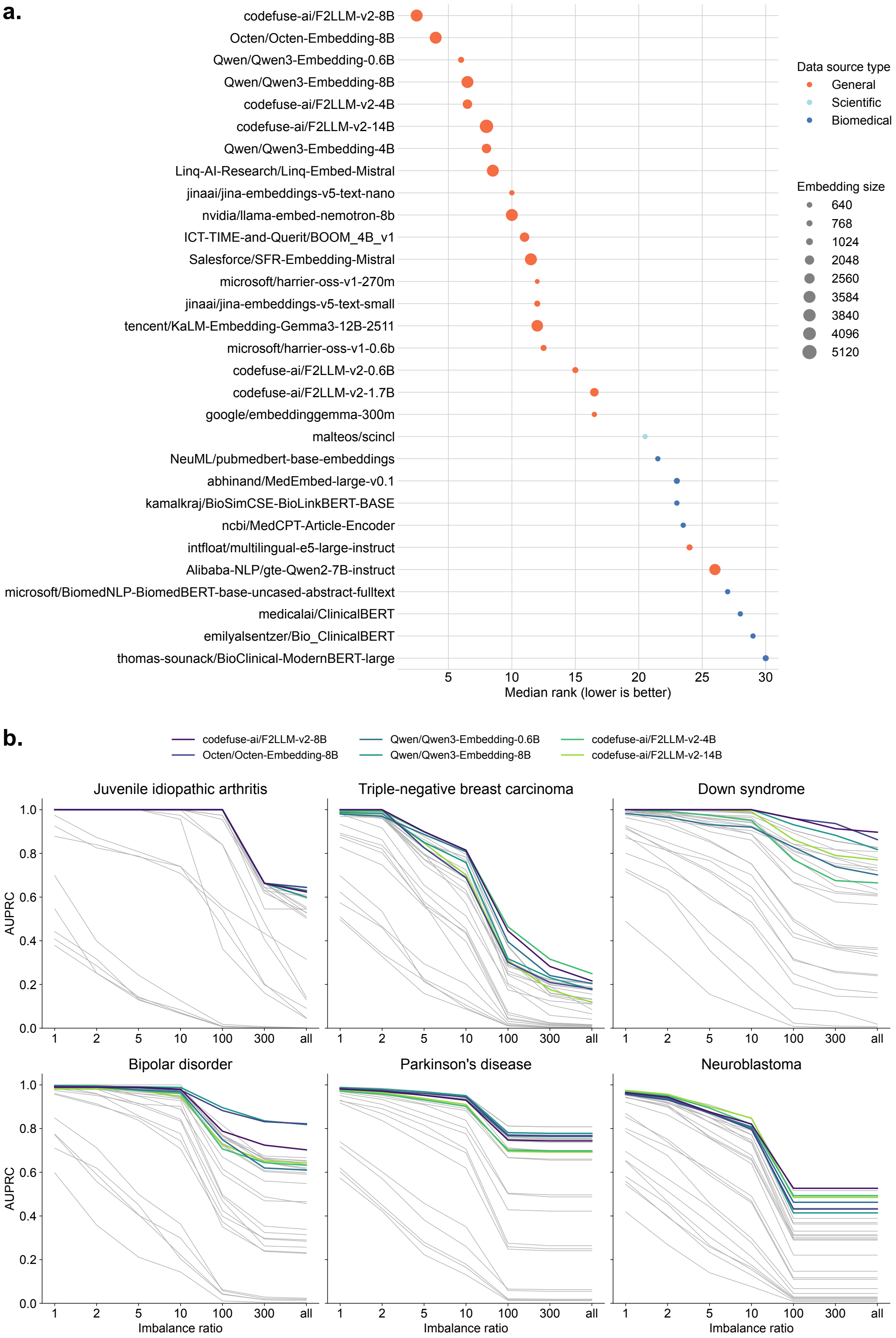



**Supplementary Figure S6. Evaluation of embedding models for semantic dataset retrieval.**
**a.** Performance ranking of embedding models by median rank (derived from AUPRC across six human medical conditions). Lower ranks indicate better performance. Dot size reflects embedding dimensionality and colour indicates training corpus type. **b.** AUPRC of top-performing models across six medical conditions at increasing imbalance ratios of irrelevant to relevant datasets, reflecting realistic retrieval conditions. Grey lines indicate the remaining 24 models.

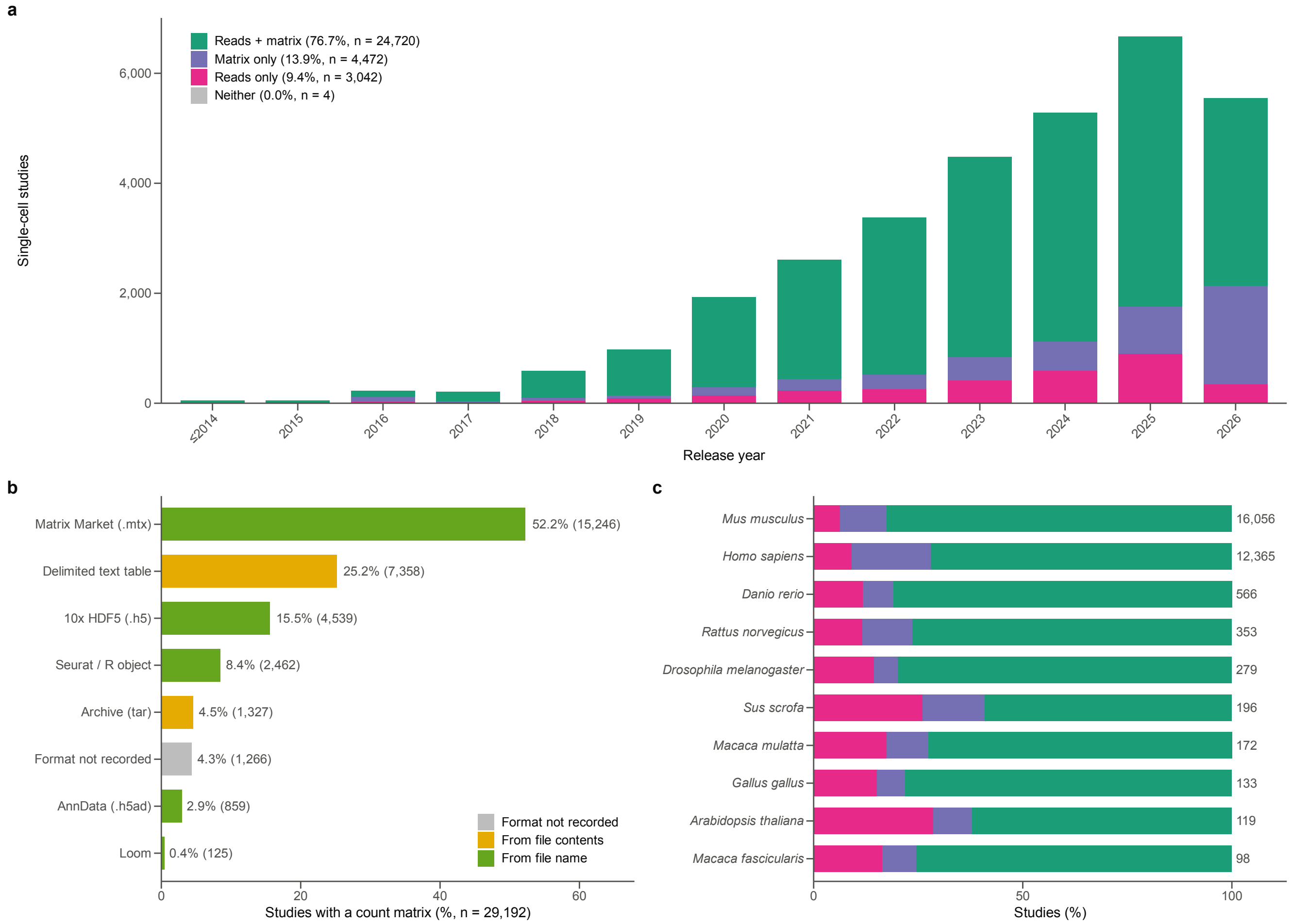


**Supplementary Figure S7. Availability and format of processed data in public single-cell studies.**
**a.** Single-cell studies in Seqout with direct single-cell evidence (32,238) by release year and by the data available: sequencing reads and a processed count matrix (green), a matrix only (purple), reads only (magenta), or neither (grey; 4 studies). Studies in Seqout’s single-cell collection are included only with direct evidence: Seqout quantified a matrix for them, they deposited a file in a count-matrix format, or their reads carry a single-cell barcode or read-1 signature. We excluded 8,882 studies whose only evidence was a single-cell keyword or a declared assay; an SRA, ENA or DDBJ study that mirrors a listed GEO series or ArrayExpress experiment is counted once. A further 1,126 studies whose only single-cell evidence was a dense text table, which a bulk gene-by-sample table also resembles, were excluded. A matrix is available if Seqout quantified one or the study deposited a file in a count-matrix format (Matrix Market, 10x HDF5, AnnData, Seurat or other R object, or Loom). Because a study without a matrix qualifies only through its reads, and Seqout has made a read-level call for about 40% of studies with reads, the reads-only share (9.4%) is a lower bound; among the 13,384 studies with a read-level single-cell call, 22.8% have no matrix. Of the 3,042 reads-only studies, 2,370 were deposited only to SRA, ENA, DDBJ or GSA, which hold no processed files. Reads for studies released in 2026 are not yet fully indexed, so the matrix-only share for 2026 is inflated. **b.** Distribution of count matrix formats across the 29,192 studies with a count matrix. A study can provide several formats, so the bars do not sum to 100%. **c.** Data available, coloured as in **a**, for the ten species with the most single-cell studies; the number of studies is given on the right. Reads-only studies range from 6.3% in mouse and 9.0% in human to 26–29% in pig and *Arabidopsis*.

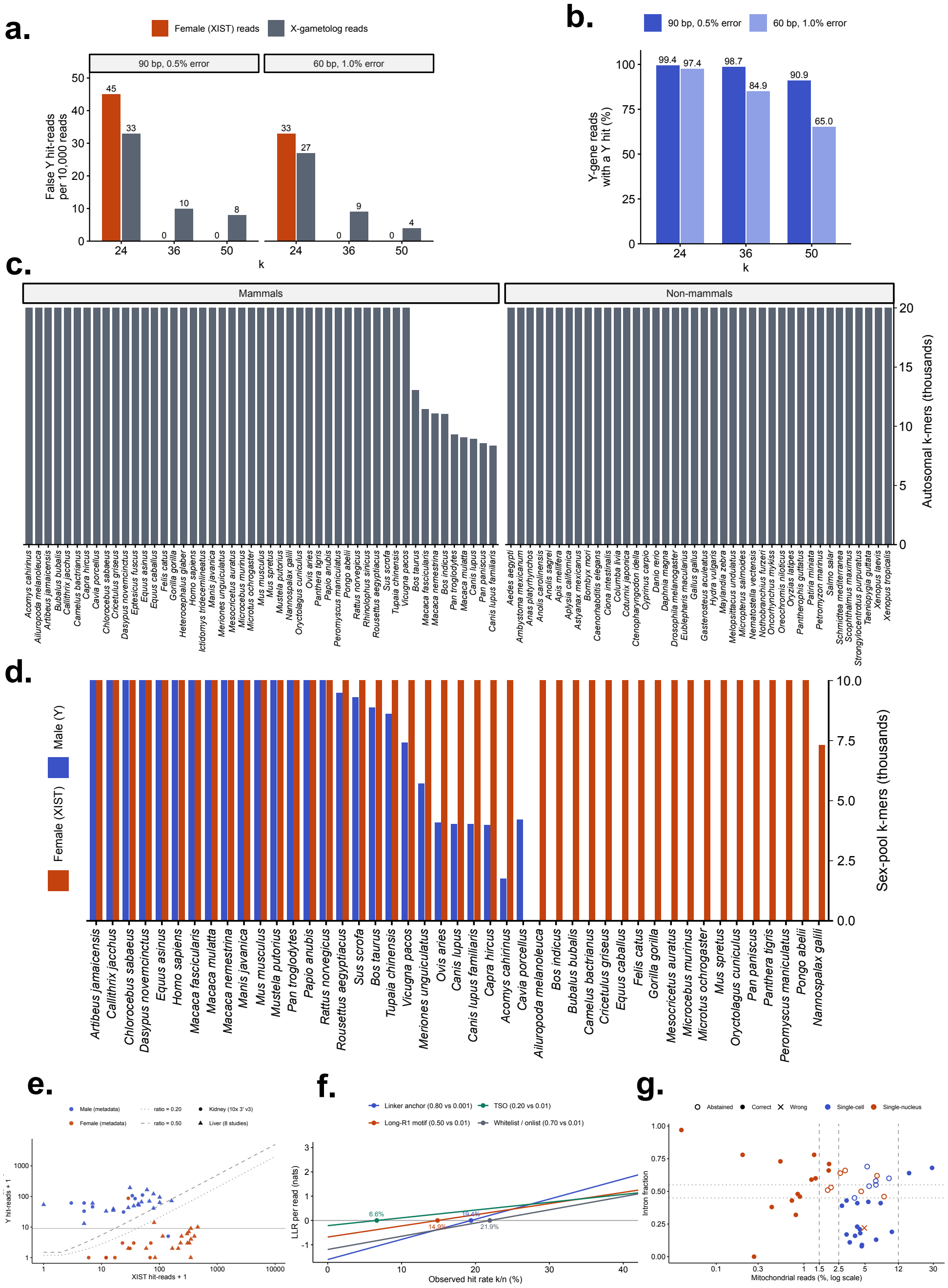


**Supplementary Figure S8. Calibration and construction of the read-derived sample characteristics.**
**a**,**b.** Comparison of $k = 24, 36$ and 50 for the sex markers on 200,000 simulated reads, with 90-base reads at a 0.5% error rate and 60-base reads at a 1% error rate. **a.** Number of reads with a false Y-chromosome hit per 10,000 reads from *XIST* (orange) or from the X-chromosome gametologues of the Y genes (grey). **b.** Percentage of reads from Y genes with at least one Y-chromosome hit. At $k = 50$, false hits are fewest, whilst 90.9% and 65.0% of Y-gene reads are detected at the two error rates. **c.** Number of species-specific autosomal 50-mers, in thousands, in each of the 89 species panels, for mammals and non-mammals. Panels are capped at 20,000 50-mers. The nine species below the cap share much of their sequence with a close relative in the panel set. **d.** Number of *XIST* (orange) and Y-chromosome (blue) 50-mers, in thousands, in the 45 mammalian species panels with at least one sex marker pool (26 with both pools, 18 *XIST*-only and 1 Y-only). Each pool is capped at 10,000 50-mers. Species lacking a Y-chromosome or *XIST* pool cannot be called as male or female, respectively. **e.** Reads hitting Y-chromosome markers against reads hitting *XIST* markers for the 56 human samples on which the thresholds were calibrated: 10x $3'$ v3 kidney libraries (circles) and liver libraries from eight studies (triangles), with 400,000 cDNA reads each, coloured to indicate sex in the deposited metadata. Both axes are logarithmic, and 1 is added to each count so that zero counts can be shown. The dotted and dashed lines mark Y/*XIST* ratios of 0.20 and 0.50, and the horizontal grey line marks the minimum of 8 Y-chromosome reads required for a male call. Samples below the dotted line are called female, and samples above the dashed line and the grey line are called male. Points on the wrong side of the lines are the four samples whose call did not match the metadata, two of which are samples with swapped metadata that the call identified correctly. These calls used the Umap-filtered human sex-marker panel evaluated in Methods (Choice of $k$), not the 89-species pools. **f.** Log-likelihood ratio per read, in nats, as a function of the observed hit rate $k/n$ for each scored signal, with the signal rate $p_1$ and background rate $p_0$ given in the legend. Each line crosses zero at its break-even rate, marked by a point, above which the signal counts as evidence for the candidate assay. The TSO, whitelist and long Read 1 motif signals are used to identify the library chemistry. **g.** Intronic fraction against mitochondrial percentage (logarithmic scale) for the 45 nucleus benchmark samples, coloured by whether the sample was prepared from whole cells (single-cell) or from nuclei (single-nucleus). Dashed lines mark the mitochondrial thresholds of 1.5%, 2.5% and 12%, and dotted lines the intronic fraction thresholds of 0.45 and 0.55.

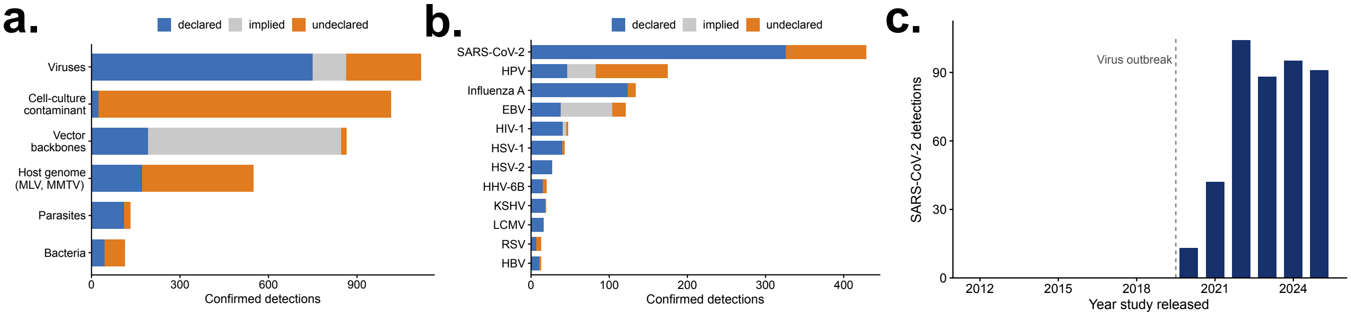


**Supplementary Figure S9. Undeclared microbial detections in public sequencing data.**
**a.** Confirmed detections by type of organism, split by whether the submitter named the organism anywhere in the deposited record (declared), did not name it but used a cell line or diagnosis known to carry it (implied), or neither (undeclared). **b.** The same split for the twelve most frequently detected viruses. **c.** Negative control. Confirmed SARS-CoV-2 detections by year of study release; none predates the emergence of the virus.

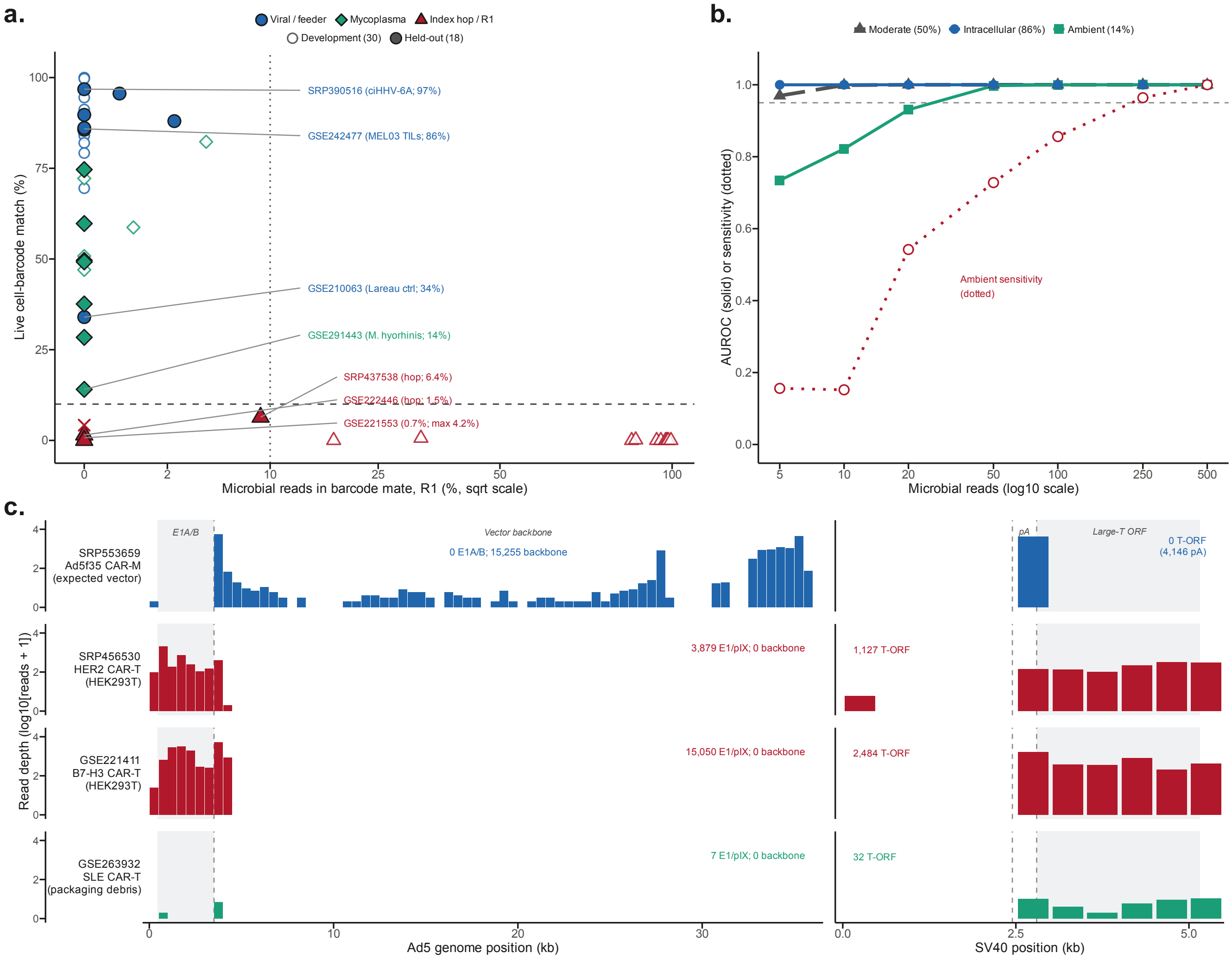


**Supplementary Figure S10. Single-cell barcode validation and synthetic vector read-depth controls.**
**a.** Percentage of microbial reads matching live cell barcodes against the percentage mapped to the barcode mate (Read 1, square-root scale) across 30 development cohorts (open points) and 18 held-out cohorts (filled points). Colour and shape distinguish viral or feeder signals (blue circles), *Mycoplasma* (teal diamonds) and index hops or Read 1 artefacts (crimson triangles). Dotted and dashed lines mark the 10% Read 1 and 10% live-barcode thresholds; the cross marks the highest patient-level hop in *GSE221553* (4.2%). **b.** AUROC (solid and dashed lines) across microbial read counts (logarithmic scale) in 500 simulated mixtures of MEL03 viral reads and unrelated CAR-374 barcodes for intracellular (86%, blue), moderate (50%, grey) and ambient-rich (14%, teal) regimes. Sensitivity in the ambient regime is shown as a dotted crimson line; the horizontal dashed line marks 0.95. **c.** Read depth ($\log_{10}[\text{reads} + 1]$ in 500-bp bins) across adenovirus 5 (left) and SV40 (right) for an expected clinical Ad5f35 CAR-macrophage vector (*SRP553659* [S2], blue), HEK293T carryover (*SRP456530* [S3] and *GSE221411* [S4], crimson) and residual packaging debris (*GSE263932* [S5], teal). Grey shading marks the Ad5 E1A/B and SV40 Large-T ORF loci, and dashed lines mark the masked boundaries.

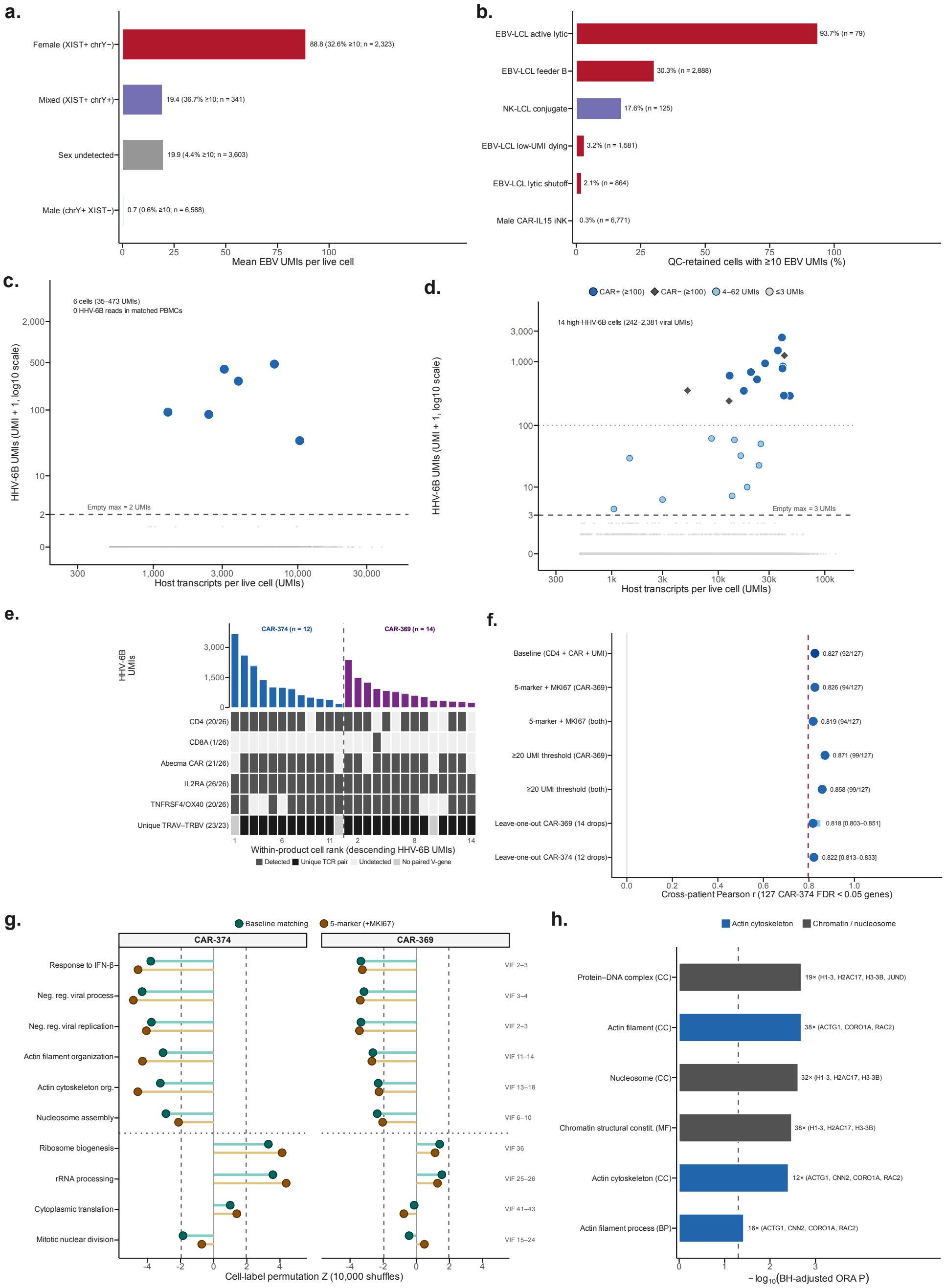


**Supplementary Figure S11. Single-cell replication, permutation, clonotype and pathway controls for Fig. 6.**

**a.** Mean EBV UMIs per live cell across all 12,855 live cells in *GSE291599* [S6], stratified strictly by sex-chromosome expression (female feeders in crimson, mixed in violet, undetected in grey and male CAR-iNK cells in blue). **b.** Percentage of QC-retained cells (12,308 cells) with at least 10 EBV UMIs across six biological states in *GSE291599*. **c.** HHV-6B UMIs against host UMIs across 14,446 live cells in unmodified acral melanoma TILs (MEL03, *GSE242477* [S7]), showing six live T cells (35–473 UMIs) above an empty-droplet ceiling of 2 UMIs, with zero viral reads in matched PBMCs. **d.** HHV-6B UMIs against host UMIs across 16,763 live cells in CAR-369 (*GSE277937* [S8]), plotted as in Fig. 6g. The dashed line marks the empty-droplet ceiling (3 UMIs across 720,517 empty droplets), separating 14 high-expressing cells ($\geq 100$ viral UMIs; blue circles for CAR-positive and grey diamonds for CAR-negative) and 10 intermediate cells (light blue, 4–62 UMIs); the dotted line marks 100 UMIs. **e.** HHV-6B UMIs (top; CAR-374 in blue, CAR-369 in purple) and lineage, activation and paired *TRAV–TRBV* calls (bottom) across all 26 cells with at least 100 viral UMIs, ordered by descending viral UMIs within each product. All 23 cells with paired V-genes carry unique combinations. **f.** Cross-patient Pearson correlation across the 127 CAR-374 FDR $< 0.05$ genes under baseline matching, 5-marker (*MKI67*) matching, a $\geq 20$-UMI threshold and leave-one-cell-out jackknives (horizontal bars give jackknife ranges). The dashed crimson line marks the maximum correlation across 10,000 stratum-preserving cell-label permutations ($r = 0.797$, $P < 10^{-4}$). **g.** Stratum-preserving cell-label permutation $Z$-scores (10,000 shuffles) for ten GO biological-process modules in CAR-374 (left) and CAR-369 (right) under baseline matching (green circles) and 5-marker *MKI67* matching (brown circles). Dashed lines mark $|Z| = 1.96$ ($P = 0.05$), the dotted line separates the six pathways replicating across products and specifications from four high-VIF control modules, and baseline variance inflation factors (VIF) are shown on the right. **h.** Over-representation analysis (`clusterProfiler::enrichGO`, BH FDR $< 0.05$) of the 13 CAR-374 downregulated genes against the 9,651 expressed ide-cel genes; upregulated genes yielded no enriched terms. Fold enrichment and contributing genes are shown beside each bar, and the dashed line marks FDR $= 0.05$.

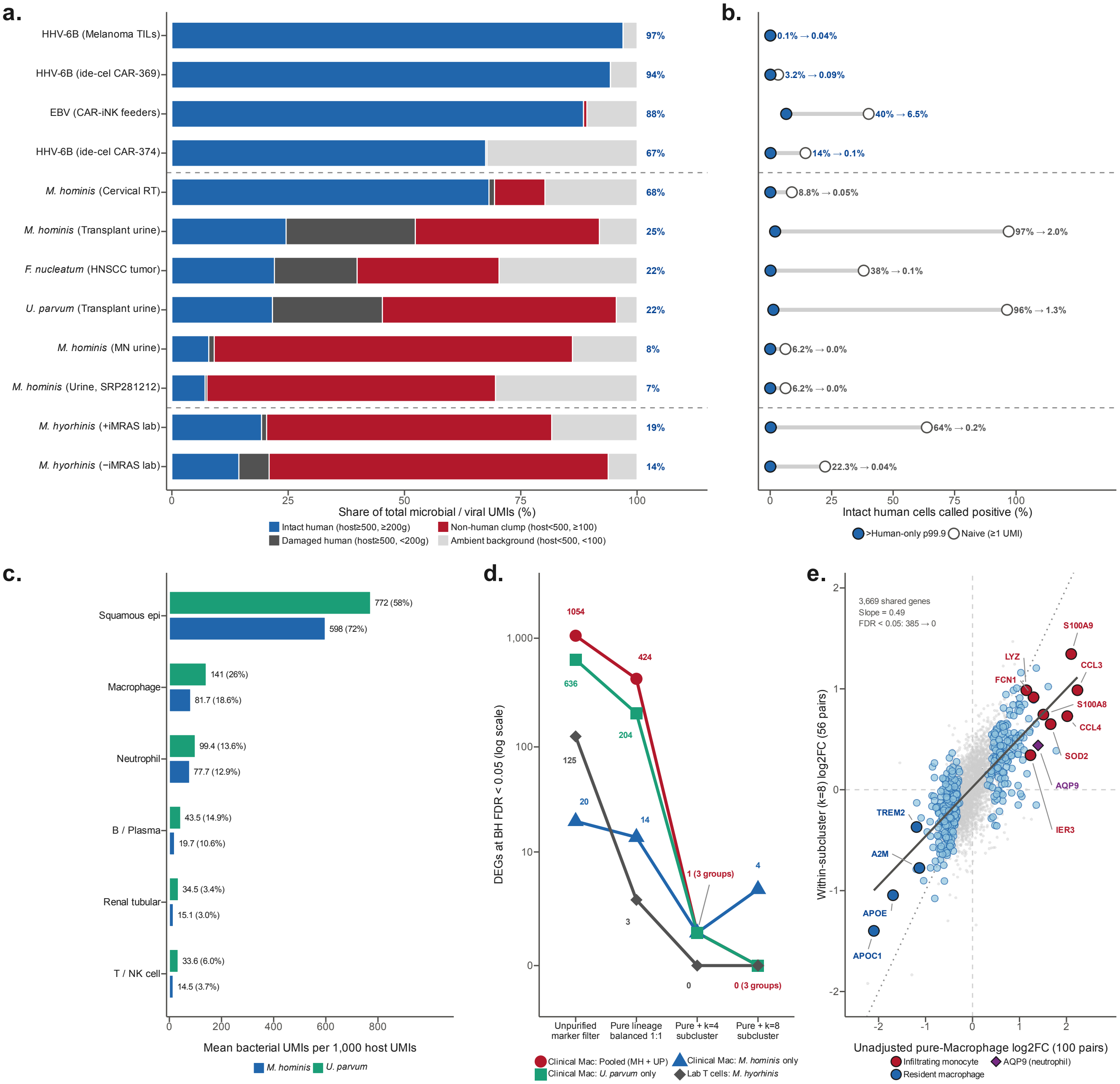


**Supplementary Figure S12. Cellular versus extracellular localisation of bacterial reads, cell-type enrichment and subcluster-matched differential expression.** **a.** Share of microbial or viral UMIs falling in intact human cells (blue), damaged human cells (slate), non-human clumps (crimson) and ambient background droplets (grey) across 12 STARsolo runs under a uniform human-only barcode rule (Lot 1 *GSM8838248* is shown for EBV). The percentage of UMIs in intact human cells is shown on the right. **b.** Percentage of intact human cells called positive in each run from **a** using a naive $\geq$ 1-UMI threshold (open circles) or the 99.9th percentile of positive droplets with fewer than 500 host UMIs (filled blue circles). **c.** Mean bacterial UMIs per 1,000 host UMIs across intact urinary cell types in renal allograft rejection (*SRP438726* [S9]) for *M. hominis* (blue) and *U. parvum* (green). Numbers in parentheses give the percentage of cells above the 99th-percentile background cutoff. **d.** Number of differentially expressed genes (paired Wilcoxon BH FDR $< 0.05$, logarithmic scale) across four progressively stricter matching steps in clinical macrophages (*SRP438726*) and laboratory CAR-iNKT T cells (*GSE291443* [S10]), collapsing to 0, 0, 4 and 0 genes under $k = 8$ subcluster matching. **e.** Within-subcluster ($k = 8$, 56 pairs) against unadjusted (100 pairs) $\log_2$ fold-changes across the 3,669 macrophage genes tested in both comparisons in *SRP438726* (slope $= 0.49$; FDR $< 0.05$ genes falling from 385 to 0). Highlighted points mark infiltrating monocyte (red), neutrophil (purple diamond) and resident macrophage (blue) genes; the solid line is the linear fit and the dotted line is identity.

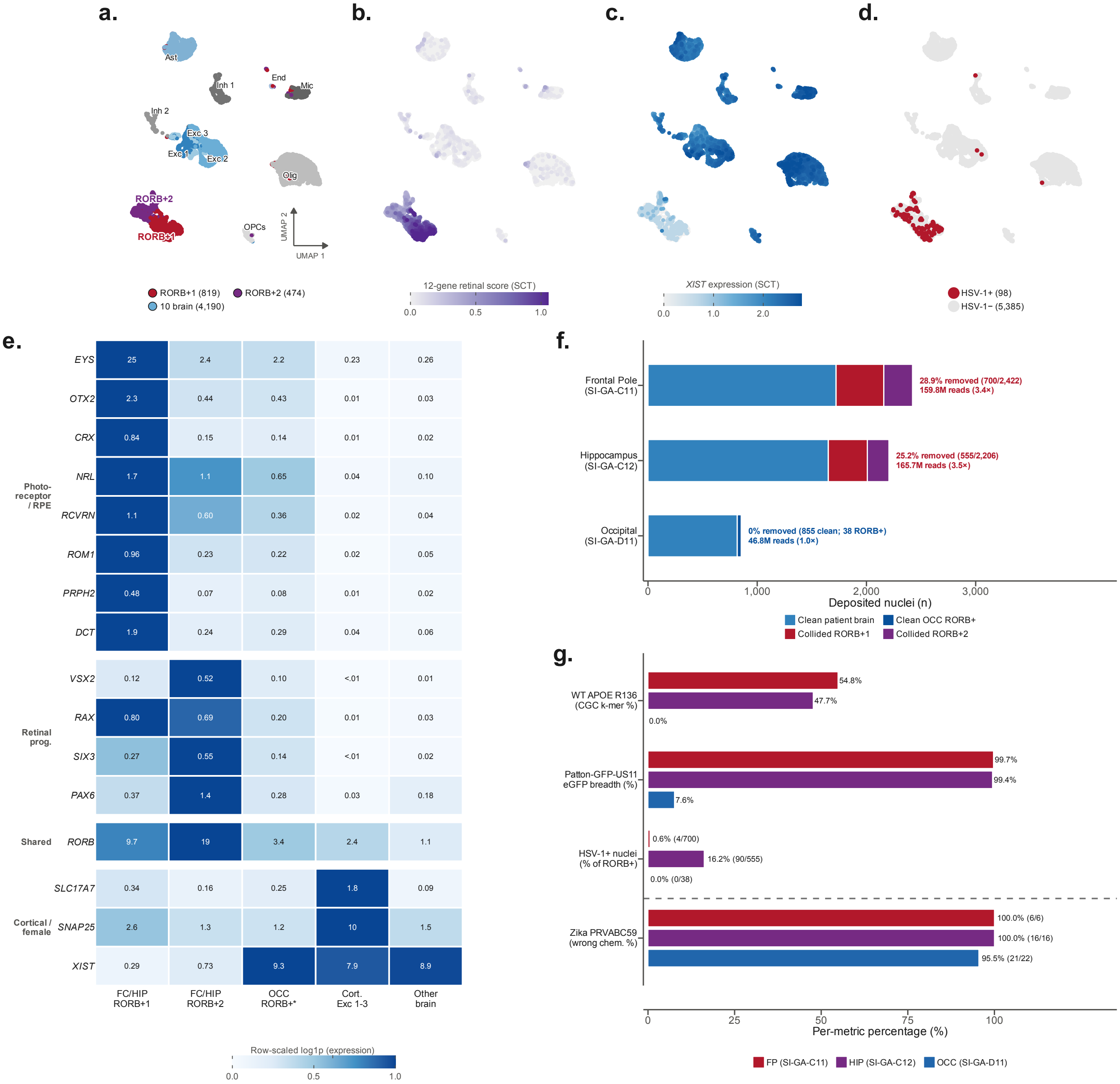


**Supplementary Figure S13. Lineage, sex, viral and *APOE* genotype verification of the *APOE3* Christchurch brain atlas (*GSE206744*).**
**a.** UMAP of the 5,483 deposited nuclei across frontal pole, hippocampus and occipital cortex (*GSE206744* [S11]), showing the detached $RORB^+1$ (crimson, 819 nuclei) and $RORB^+2$ (purple, 474 nuclei) clusters alongside ten brain cell-type clusters. **b,c.** Expression of the 12-gene retinal photoreceptor and progenitor score (**b**) and female donor *XIST* expression (**c**). **d.** Nuclei carrying raw HSV-1 reads (98 nuclei, crimson) highlighted on the same UMAP; 94 of 98 fall in frontal-pole and hippocampal $RORB^+1/2$ and none in occipital $RORB^+$. **e.** Row-scaled deposited mean expression across photoreceptor, retinal progenitor, shared *RORB* and cortical or female markers (from the authors’ SAVER-imputed matrix [S12]). Occipital $RORB^+$ nuclei (38 nuclei, asterisk) retain female *XIST* expression (mean 9.3), zero wild-type *APOE* R136 and zero HSV-1, consistent with marker bleed from joint imputation. **f.** Deposited nuclei by brain region, split into clean patient brain nuclei (4,228 of 5,483 rescued, including the 38 clean occipital $RORB^+$ nuclei) and collided frontal cortex (FC) and hippocampal retinal nuclei (1,255 removed), with library depth relative to occipital cortex noted on the right. **g.** Raw-read checks across frontal pole (crimson), hippocampus (purple) and occipital cortex (blue): wild-type *APOE* R136 (`CGC`) *k*-mer share, *Patton-GFP-US11* [S13] eGFP coding breadth and HSV-1-positive $RORB^+$ share above the dashed line (direct index collision), compared with wrong-chemistry Zika virus (`PRVABC59`) reads below the dashed line (lane hopping).

**Supplementary Table S1.** Models used in the benchmark.

| Type | Model | Parameters | Quantisation | Link |
|---|---|---|---|---|
| LLM | `hermes3` | 8.0B | Q4_0 | https://ollama.com/library/hermes3:8b |
| LLM | `nemotron-nano` | 4.0B | Q4_K_M | https://ollama.com/library/nemotron-3-nano:4b |
| LLM | `phi4mini` | 3.8B | Q4_K_M | https://ollama.com/library/phi4-mini |
| LLM | `rnj-1` | 8.0B | Q4_K_M | https://ollama.com/library/rnj-1 |
| LLM | `llama-3.1` | 8.0B | Q4_K_M | https://ollama.com/library/llama3.1:8b |
| LLM | `qwen2.5` | 7.6B | Q4_K_M | https://ollama.com/library/qwen2.5:7b |
| LLM | `glm4` | 9.4B | Q4_0 | https://ollama.com/library/glm4:9b |
| LLM | `groq-tool` | 8.0B | Q4_0 | https://ollama.com/library/llama3-groq-tool-use:8b |
| Embedding | `medembed-large` | 335M | | https://huggingface.co/abhinand/MedEmbed-large-v0.1 |
| Embedding | `medembed-base` | 109M | | https://huggingface.co/abhinand/MedEmbed-base-v0.1 |
| Embedding | `biolord` | 109M | | https://huggingface.co/FremyCompany/BioLORD-2023 |
| Embedding | `biolord-c` | 109M | | https://huggingface.co/FremyCompany/BioLORD-2023-C |
| Embedding | `sapbert` | 109M | | https://huggingface.co/cambridgeltl/SapBERT-from-PubMedBERT-fulltext |
| Embedding | `pubmedbert` | 109M | | https://huggingface.co/NeuML/pubmedbert-base-embeddings |
| Embedding | `bge-large` | 335M | | https://huggingface.co/BAAI/bge-large-en-v1.5 |
| Embedding | `minilm` | 33.4M | | https://huggingface.co/sentence-transformers/all-MiniLM-L12-v2 |

**Supplementary Table S2.** The 50 ChIP-Atlas studies used in the benchmark and the reference values used to score each attribute. For the broad cell-type classes, the further terms accepted as equivalent to the reference are listed in Supplementary Table S10. A dash indicates the study had no informative reference value for that attribute. † indicates reference values added from GEO metadata that were not present originally in ChIP-Atlas.

| Study | Tissue | Disease | Cell line |
|---|---|---|---|
| ERP109700 | Lung (UBERON:0002048) | Squamous cell lung carcinoma (MONDO:0005097) | LK-2 |
| ERP141580 | Blood (UBERON:0000178) | Leukemia (MONDO:0005059) | NALM-6 |
| GSE102224 | Pluripotent stem cell (CL:0002248) | - | ES cells |
| GSE104257 | - | - | Mesenchymal stem cells |
| GSE110017 | Blood (UBERON:0000178) | Systemic lupus erythematosus (MONDO:0007915)† | CD4+ T cells; Tfh |
| GSE111879 | Blood (UBERON:0000178); Bone element (UBERON:0001474) | Burkitt lymphoma (MONDO:0007243) | RAJI; U2OS |
| GSE116205 | Blood (UBERON:0000178); Spleen (UBERON:0002106) | - | B cells; Spleen |
| GSE119880 | Embryonic fibroblast (CL:2000042) | - | MEF |
| GSE125181 | Skin epidermis (UBERON:0001003) | - | VH10 |
| GSE134279 | Gonad (UBERON:0000991) | - | Oocytes |
| GSE143195 | Digestive tract (UBERON:0001555) | - | ESO-26 |
| GSE144641 | Breast (UBERON:0000310) | Breast adenocarcinoma (MONDO:0004988) | MCF-7 |
| GSE144647 | Kidney (UBERON:0002113) | - | 293 |
| GSE145225 | Gonad (UBERON:0000991) | - | Spermatids; Spermatocytes |
| GSE147454 | Neural tissue (UBERON:0003714) | Glioblastoma (MONDO:0018177)† | Glioblastoma |
| GSE148296 | Muscle organ (UBERON:0001630); Skeletal muscle tissue (UBERON:0001134) | - | C2C12 |
| GSE148743 | Digestive tract (UBERON:0001555) | - | Intestinal epithelium |
| GSE155062 | Pluripotent stem cell (CL:0002248) | - | ES cells; EpiLC; EpiSC |
| GSE157483 | Blood (UBERON:0000178) | - | Peripheral blood mononuclear cells |
| GSE162761 | Prostate gland (UBERON:0002367) | Prostate cancer (MONDO:0008315)† | Prostate cancer |
| GSE165057 | Blood (UBERON:0000178) | - | Hematopoietic Stem Cells |
| GSE166098 | Kidney (UBERON:0002113) | - | 293 |
| GSE185603 | Gonad (UBERON:0000991) | - | Sperm |
| GSE190900 | Pancreas (UBERON:0001264) | - | Pancreatic epithelial cells |
| GSE191310 | Embryo (UBERON:0000922) | - | Thymocytes |
| GSE197513 | Pluripotent stem cell (CL:0002248) | - | hESC derived neural crests |
| GSE201852 | Embryonic fibroblast (CL:2000042); Pluripotent stem cell (CL:0002248) | - | ES cells; Induced trophoblast stem cells; MEF |
| GSE202543 | Blood (UBERON:0000178) | - | CAR-T cells; CD8+ T cells |
| GSE205309 | Neural tissue (UBERON:0003714) | - | Microglia |

| Study | Tissue | Disease | Cell line |
|---|---|---|---|
| GSE207355 | Blood (UBERON:0000178) | Acute myeloid leukemia (MONDO:0018874); Plasma cell myeloma (MONDO:0009693) | OPM-2; THP-1 |
| GSE207818 | Pancreas (UBERON:0001264) | - | EndoC-betaH3 |
| GSE215229 | Neural tissue (UBERON:0003714); Pluripotent stem cell (CL:0002248) | - | Cerebral Cortex; ES cells |
| GSE217406 | Liver (UBERON:0002107) | Hepatocellular carcinoma (MONDO:0007256) | PLC/PRF/5 |
| GSE233368 | Neural tissue (UBERON:0003714) | - | Corpus Striatum |
| GSE233444 | Uterus (UBERON:0000995) | - | Ect1/E6E7; End1/E6E7; VK2/E6E7 |
| GSE243059 | Placenta (UBERON:0001987) | - | Extravillous trophoblast; Syncytiotrophoblast; Trophoblast stem cells |
| GSE243528 | Pancreas (UBERON:0001264) | Pancreatic ductal adenocarcinoma (MONDO:0005184)[†]; Pancreatic neoplasm (MONDO:0021040)[†] | Pancreatic ductal adenocarcinoma; Pancreatic ductal organoids; Pancreatic intraepithelial neoplasms |
| GSE252472 | - | - | BY4741 |
| GSE33049 | Uterus (UBERON:0000995); Uterine cervix (UBERON:0000002) | Cervical adenocarcinoma (MONDO:0005153) | HeLa |
| GSE37229 | Blood (UBERON:0000178) | - | B cells; T cells |
| GSE41729 | - | - | OSC; Ovary |
| GSE43036 | Blood (UBERON:0000178) | - | Monocytes-CD14+ |
| GSE45024 | Uterus (UBERON:0000995); Uterine cervix (UBERON:0000002) | Cervical adenocarcinoma (MONDO:0005153) | HeLa |
| GSE45888 | Embryonic fibroblast (CL:2000042); Embryo (UBERON:0000922) | - | NIH/3T3 |
| GSE63302 | Blood (UBERON:0000178) | - | Pre-B cells |
| GSE77023 | Liver (UBERON:0002107) | - | Liver |
| GSE85873 | Neural tissue (UBERON:0003714) | - | Hippocampus |
| GSE96581 | - | - | S2 |
| SRP197633 | - | - | EKY28; EPY4706; KHW127; RMY1329; YFR912 |
| SRP414735 | Blood (UBERON:0000178) | - | CD4+ T cells; Lymph Nodes |

**Supplementary Table S3.** Tissue, disease, cell line and macro F1 for all 64 combinations of LLM and embedding model on the 50 ChIP-Atlas evaluation studies, ordered by macro F1. Disease and cell line are means over all 50 studies, with the disease reference completed for the four studies ChIP-Atlas leaves empty (Supplementary Table S2).

| LLM | Embedding | Tissue | Disease | Cell line | Macro F1 |
|---|---|---:|---:|---:|---:|
| rnj-1 | biolord | 0.684 | 0.797 | 0.361 | 0.614 |
| rnj-1 | minilm | 0.684 | 0.797 | 0.361 | 0.614 |
| rnj-1 | pubmedbert | 0.684 | 0.797 | 0.361 | 0.614 |
| rnj-1 | biolord-c | 0.657 | 0.797 | 0.361 | 0.605 |
| rnj-1 | medembed-base | 0.657 | 0.797 | 0.361 | 0.605 |
| rnj-1 | sapbert | 0.657 | 0.797 | 0.361 | 0.605 |
| rnj-1 | bge-large | 0.657 | 0.797 | 0.348 | 0.601 |
| rnj-1 | medembed-large | 0.657 | 0.797 | 0.348 | 0.601 |
| glm4 | bge-large | 0.663 | 0.737 | 0.393 | 0.598 |
| glm4 | biolord-c | 0.663 | 0.737 | 0.386 | 0.595 |
| glm4 | medembed-base | 0.663 | 0.737 | 0.386 | 0.595 |
| glm4 | minilm | 0.663 | 0.737 | 0.386 | 0.595 |
| glm4 | pubmedbert | 0.663 | 0.737 | 0.386 | 0.595 |
| glm4 | sapbert | 0.663 | 0.737 | 0.386 | 0.595 |
| llama-3.1 | medembed-large | 0.522 | 0.705 | 0.553 | 0.594 |
| glm4 | medembed-large | 0.691 | 0.717 | 0.373 | 0.593 |
| llama-3.1 | bge-large | 0.522 | 0.705 | 0.550 | 0.592 |
| llama-3.1 | biolord-c | 0.522 | 0.705 | 0.545 | 0.591 |
| llama-3.1 | medembed-base | 0.522 | 0.705 | 0.545 | 0.591 |
| llama-3.1 | sapbert | 0.522 | 0.705 | 0.545 | 0.591 |
| nemotron-nano | pubmedbert | 0.684 | 0.803 | 0.283 | 0.590 |
| glm4 | biolord | 0.663 | 0.737 | 0.366 | 0.589 |
| hermes3 | bge-large | 0.600 | 0.610 | 0.545 | 0.585 |
| hermes3 | biolord-c | 0.600 | 0.610 | 0.544 | 0.585 |
| hermes3 | medembed-base | 0.600 | 0.610 | 0.544 | 0.585 |
| hermes3 | sapbert | 0.600 | 0.610 | 0.544 | 0.585 |
| nemotron-nano | biolord | 0.684 | 0.783 | 0.283 | 0.584 |
| nemotron-nano | biolord-c | 0.684 | 0.783 | 0.283 | 0.584 |

| LLM | Embedding | Tissue | Disease | Cell line | Macro F1 |
|---|---|---:|---:|---:|---:|
| nemotron-nano | medembed-base | 0.684 | 0.783 | 0.283 | 0.584 |
| nemotron-nano | minilm | 0.684 | 0.783 | 0.283 | 0.584 |
| nemotron-nano | sapbert | 0.684 | 0.783 | 0.283 | 0.584 |
| nemotron-nano | bge-large | 0.657 | 0.803 | 0.290 | 0.584 |
| nemotron-nano | medembed-large | 0.657 | 0.803 | 0.290 | 0.584 |
| llama-3.1 | biolord | 0.495 | 0.705 | 0.545 | 0.582 |
| llama-3.1 | pubmedbert | 0.495 | 0.705 | 0.545 | 0.582 |
| qwen2.5 | biolord | 0.648 | 0.756 | 0.341 | 0.582 |
| qwen2.5 | medembed-base | 0.648 | 0.756 | 0.341 | 0.582 |
| qwen2.5 | medembed-large | 0.648 | 0.756 | 0.340 | 0.581 |
| llama-3.1 | minilm | 0.495 | 0.705 | 0.543 | 0.581 |
| qwen2.5 | bge-large | 0.648 | 0.756 | 0.339 | 0.581 |
| qwen2.5 | biolord-c | 0.648 | 0.756 | 0.339 | 0.581 |
| qwen2.5 | pubmedbert | 0.648 | 0.756 | 0.339 | 0.581 |
| qwen2.5 | sapbert | 0.648 | 0.756 | 0.339 | 0.581 |
| qwen2.5 | minilm | 0.648 | 0.756 | 0.336 | 0.580 |
| groq-tool | pubmedbert | 0.540 | 0.730 | 0.467 | 0.579 |
| hermes3 | medembed-large | 0.573 | 0.610 | 0.542 | 0.575 |
| groq-tool | biolord-c | 0.540 | 0.710 | 0.474 | 0.575 |
| groq-tool | minilm | 0.540 | 0.710 | 0.474 | 0.575 |
| groq-tool | biolord | 0.540 | 0.710 | 0.466 | 0.572 |
| groq-tool | medembed-base | 0.540 | 0.710 | 0.466 | 0.572 |
| groq-tool | sapbert | 0.540 | 0.710 | 0.466 | 0.572 |
| groq-tool | medembed-large | 0.540 | 0.730 | 0.442 | 0.571 |
| groq-tool | bge-large | 0.540 | 0.710 | 0.459 | 0.570 |
| hermes3 | biolord | 0.573 | 0.590 | 0.544 | 0.569 |
| hermes3 | minilm | 0.573 | 0.590 | 0.544 | 0.569 |
| hermes3 | pubmedbert | 0.573 | 0.590 | 0.544 | 0.569 |
| phi4mini | sapbert | 0.612 | 0.607 | 0.444 | 0.554 |
| phi4mini | bge-large | 0.612 | 0.607 | 0.418 | 0.546 |
| phi4mini | medembed-base | 0.585 | 0.607 | 0.442 | 0.544 |
| phi4mini | biolord-c | 0.585 | 0.607 | 0.441 | 0.544 |
| phi4mini | medembed-large | 0.612 | 0.607 | 0.411 | 0.543 |
| phi4mini | minilm | 0.612 | 0.567 | 0.445 | 0.541 |
| phi4mini | biolord | 0.585 | 0.567 | 0.445 | 0.532 |
| phi4mini | pubmedbert | 0.585 | 0.567 | 0.440 | 0.531 |

**Supplementary Table S4.** Provenance of the 97 unique column names (98 attribute–column pairs) used to test the embedding models. Each name was picked manually from sample metadata in GEO (sample characteristics) or the NCBI BioSample database (sample attributes). Datasets are given by their GEO series accession for GEO names and by their SRA, ENA or DDBJ study accession for BioSample names. Note that `tumor site` (`GSE118435`) appears under both Tissue and Disease, reflecting the cross-attribute forwarding rule in Table 1.

| Attribute | Column name | Source | Dataset |
|---|---|---|---|
| Age | `Age` | GEO | GSE10006 |
| | `Age (years)` | GEO | GSE12384 |
| | `age at diagnosis` | GEO | GSE109142 |
| | `age at_death` | GEO | GSE216281 |
| | `age at_sampling` | GEO | GSE205004 |
| | `age group` | GEO | GSE107012 |
| | `age in years` | GEO | GSE142258 |
| | `age on_death` | GEO | GSE272082 |
| | `age weeks` | GEO | GSE232546 |
| | `Age_at_diagnosis` | BioSample | SRP491775 |
| | `Age_Cat` | BioSample | SRP648215 |
| | `age_categories` | BioSample | SRP576902 |
| | `age_day` | BioSample | SRP463049 |
| | `age_days` | GEO | GSE156037 |
| | `age_range` | GEO | GSE179248 |
| | `age_stratification` | BioSample | SRP278416 |
| | `age_unit` | GEO | GSE134031 |
| | `age_units` | BioSample | ERP021539 |
| | `AgeEvent` | BioSample | SRP135709 |
| | `host_age` | BioSample | DRP003095 |
| | `host_age_unit` | BioSample | ERP179699 |
| | `host_age_years` | BioSample | ERP104266 |
| | `patient age at collection of tumor` | BioSample | ERP136241 |
| | `plant_age` | BioSample | SRP560556 |

| Attribute | Column name | Source | Dataset |
|---|---|---|---|
| Sex | Animal Sex | BioSample | SRP639911 |
| | animal_sex | GEO | GSE249977 |
| | Gender | GEO | GSE10034 |
| | host sex | GEO | GSE129674 |
| | host_gender | BioSample | SRP335634 |
| | host_sex | BioSample | DRP002604 |
| | hostsex | BioSample | SRP410002 |
| | patient sex | GEO | GSE139650 |
| | Sex | GEO | GSE100021 |
| Cell type | ArrayExpress-CELL_TYPE | BioSample | ERP115198 |
| | Cell line | GEO | GSE10009 |
| | cell line name | GEO | GSE103175 |
| | cell name | GEO | GSE125282 |
| | cell subtype | GEO | GSE101552 |
| | Cell Type | GEO | GSE10166 |
| | cell types | GEO | GSE101477 |
| | cell_line | GEO | GSE103405 |
| | cell_subtype | GEO | GSE111013 |
| | cells | GEO | GSE101155 |
| | inferred cell type | GEO | GSE75330 |
| Tissue | *tissue | BioSample | SRP395629 |
| | host_tissue | BioSample | SRP337271 |
| | host_tissue_sampled | BioSample | DRP008680 |
| | organ | GEO | GSE100389 |
| | tissue source | GEO | GSE100081 |
| | tissue type | GEO | GSE101432 |
| | tissue_description | BioSample | ERP180450 |
| | tissue_type | GEO | GSE100947 |
| | tumor site | GEO | GSE118435 |
| Phenotype | ArrayExpress-PHENOTYPE | BioSample | ERP136782 |
| | host phenotype | BioSample | ERP136664 |
| | organism phenotype | BioSample | ERP129298 |
| | sample phenotype | GEO | GSE66838 |
| Strain | ArrayExpress-STRAIN_OR_LINE | BioSample | ERP134998 |
| | ArrayExpress-StrainOrLine | BioSample | ERP000276 |
| | bacterial strain | GEO | GSE101430 |
| | host strain | GEO | GSE100263 |
| | katharoseq_strain | BioSample | ERP158129 |
| | mouse strain | GEO | GSE101701 |
| | mouse_strain | GEO | GSE185608 |
| | STRAIN | GEO | GSE10815 |
| | StrainName | BioSample | ERP170137 |
| Disease | cancer type | GEO | GSE100041 |
| | diabetes | GEO | GSE124742 |
| | Disease | GEO | GSE11559 |
| | disease stage | GEO | GSE110486 |
| | disease state | GEO | GSE100026 |
| | disease status | GEO | GSE100624 |
| | Disease_Simple | BioSample | SRP617590 |
| | Diseases | BioSample | SRP000303 |
| | Host disease | BioSample | SRP433940 |
| | host disease status | BioSample | ERP182549 |
| | host_disease | BioSample | DRP005970 |
| | infected | GEO | GSE111233 |
| | infected with | GEO | GSE100203 |
| | Infection | GEO | GSE10964 |
| | infection agent | GEO | GSE168511 |
| | infection_or_colonization | BioSample | SRP560714 |
| | is tumor | GEO | GSE16368 |
| | pathology | GEO | GSE102812 |
| | pathovar | GEO | GSE46930 |
| | patient tumor primary site | BioSample | ERP137050 |
| | patient tumor type | GEO | GSE146409 |
| | psoriasis | BioSample | ERP120215 |
| | psoriaticskin | BioSample | SRP505821 |
| | study disease | BioSample | ERP112779 |
| | tissue disease state | GEO | GSE125538 |

| Attribute | Column name | Source | Dataset |
| --- | --- | --- | --- |
| | `tumor` | GEO | GSE101989 |
| | `tumor site` | GEO | GSE118435 |
| | `tumor type` | GEO | GSE100885 |
| Ethnicity | `Ethnicity` | GEO | GSE11546 |
| | `Etnics` | BioSample | SRP640302 |
| | `race` | GEO | GSE102073 |
| | `race/ethnicity` | GEO | GSE103852 |

**Supplementary Table S5.** Grouping of detected organisms used in Supplementary Fig. S9a (the broader screening reference panel is detailed in Methods).

| Grouping | Organisms |
| --- | --- |
| Viruses | *Betacoronavirus pandemicum* (SARS-CoV-2); *Papillomaviridae* (human papillomavirus types 4, 6, 7, 8, 10, 11, 12, 16, 18, 21, 23, 26, 28, 30, 31, 33, 34, 35, 39, 43, 45, 51, 52, 53, 56, 58, 59, 62, 66, 70, 73, 74, 75, 81, 82, 91, 120, 124, 133, 157 and the isolates mEV06c107, mSK064 and mw18c39); *Alphainfluenzavirus influenzae* (influenza A virus); *Lymphocryptovirus humangamma4* (EBV); *Lentivirus humimdef1* (HIV-1); *Simplexvirus humanalpha1* (HSV-1); *Simplexvirus humanalpha2* (HSV-2); *Varicellovirus humanalpha3* (VZV); *Cytomegalovirus humanbeta5* (HCMV); *Roseolovirus humanbeta6b* (HHV-6B); *Rhadinovirus humangamma8* (KSHV); *Mammarenavirus choriomeningitidis* (LCMV); *Hepatovirus ahepa* (HAV); *Orthohepadnavirus hominoidei* (HBV); *Hepacivirus hominis* (HCV); *Orthopneumovirus hominis* (RSV); *Orthoflavivirus zikaense* (Zika virus); *Orthoflavivirus denguei* (dengue virus 1 and 2); *Orthoflavivirus nilense* (West Nile virus); *Betapolyomavirus hominis* (BK polyomavirus); *Betapolyomavirus secuhominis* (JC polyomavirus); *Alphapolyomavirus quintihominis* (Merkel cell polyomavirus); *Mastadenovirus caesari* (adenovirus C); *Deltaretrovirus priTlym1* (HTLV-1); *Morbillivirus hominis* (measles virus); *Enterovirus coxsackiepol* (poliovirus); *Norovirus norwalkense* (murine norovirus); *Betacoronavirus muris* (murine hepatitis virus) |
| Cell-culture contaminant | *Mycoplasma hyorhinis* |
| Vector backbones | *Betapolyomavirus macacae* (SV40, large T antigen); *Dependoparvovirus primate1* (AAV2) |
| Host genome | *Gammaretrovirus murleu* (MLV); *Betaretrovirus murmamtum* (MMTV) |
| Parasites | *Plasmodium falciparum*; *Schistosoma mansoni*; *Leishmania donovani*; *Fasciola hepatica*; *Entamoeba histolytica*; *Echinococcus granulosus* |
| Bacteria | *Phocaeicola vulgatus* (formerly *Bacteroides vulgatus*); *Bacteroides fragilis*; *Ureaplasma parvum*; *Ureaplasma urealyticum*; *Mycoplasma hominis*; *Gardnerella vaginalis*; *Listeria monocytogenes*; *Coxiella burnetii*; *Enterococcus faecalis*; *Fusobacterium nucleatum* |

**Supplementary Table S6.** Embedding models evaluated for semantic dataset retrieval.

| Model | Category | Hugging Face page |
| --- | --- | --- |
| MedEmbed-large-v0.1 | Biomedical | https://huggingface.co/abhinand/MedEmbed-large-v0.1 |
| gte-Qwen2-7B-instruct | General | https://huggingface.co/Alibaba-NLP/gte-Qwen2-7B-instruct |
| F2LLM-v2-0.6B | General | https://huggingface.co/codefuse-ai/F2LLM-v2-0.6B |
| F2LLM-v2-1.7B | General | https://huggingface.co/codefuse-ai/F2LLM-v2-1.7B |
| F2LLM-v2-14B | General | https://huggingface.co/codefuse-ai/F2LLM-v2-14B |
| F2LLM-v2-4B | General | https://huggingface.co/codefuse-ai/F2LLM-v2-4B |
| F2LLM-v2-8B | General | https://huggingface.co/codefuse-ai/F2LLM-v2-8B |
| Bio_ClinicalBERT | Biomedical | https://huggingface.co/emilyalsentzer/Bio_ClinicalBERT |
| embeddinggemma-300m | General | https://huggingface.co/google/embeddinggemma-300m |
| BOOM_4B_v1 | General | https://huggingface.co/ICT-TIME-and-Querit/BOOM_4B_v1 |
| multilingual-e5-large-instruct | General | https://huggingface.co/intfloat/multilingual-e5-large-instruct |
| jina-embeddings-v5-text-nano | General | https://huggingface.co/jinaai/jina-embeddings-v5-text-nano |
| jina-embeddings-v5-text-small | General | https://huggingface.co/jinaai/jina-embeddings-v5-text-small |
| BioSimCSE-BioLinkBERT-BASE | Biomedical | https://huggingface.co/kamalkraj/BioSimCSE-BioLinkBERT-BASE |
| Linq-Embed-Mistral | General | https://huggingface.co/Linq-AI-Research/Linq-Embed-Mistral |
| scincl | Scientific | https://huggingface.co/malteos/scincl |
| ClinicalBERT | Biomedical | https://huggingface.co/medicalai/ClinicalBERT |
| BiomedNLP-BiomedBERT-base-uncased-abstract-fulltext | Biomedical | https://huggingface.co/microsoft/BiomedNLP-BiomedBERT-base-uncased-abstract-fulltext |
| harrier-oss-v1-0.6b | General | https://huggingface.co/microsoft/harrier-oss-v1-0.6b |
| harrier-oss-v1-270m | General | https://huggingface.co/microsoft/harrier-oss-v1-270m |
| MedCPT-Article-Encoder | Biomedical | https://huggingface.co/ncbi/MedCPT-Article-Encoder |
| pubmedbert-base-embeddings | Biomedical | https://huggingface.co/NeuML/pubmedbert-base-embeddings |
| llama-embed-nemotron-8b | General | https://huggingface.co/nvidia/llama-embed-nemotron-8b |
| Octen-Embedding-8B | General | https://huggingface.co/Octen/Octen-Embedding-8B |
| Qwen3-Embedding-0.6B | General | https://huggingface.co/Qwen/Qwen3-Embedding-0.6B |
| Qwen3-Embedding-4B | General | https://huggingface.co/Qwen/Qwen3-Embedding-4B |
| Qwen3-Embedding-8B | General | https://huggingface.co/Qwen/Qwen3-Embedding-8B |
| SFR-Embedding-Mistral | General | https://huggingface.co/Salesforce/SFR-Embedding-Mistral |
| KaLM-Embedding-Gemma3-12B-2511 | General | https://huggingface.co/tencent/KaLM-Embedding-Gemma3-12B-2511 |
| BioClinical-ModernBERT-large | Biomedical | https://huggingface.co/thomas-sounack/BioClinical-ModernBERT-large |

**Supplementary Table S7.** Mapping of harmonised assays to broad assay categories. Assays whose names begin with *10x* are assigned by product: Visium to Spatial Transcriptomics, ATAC to Single-cell Epigenomics, Multiome to Single-cell Multi-omics, and all other products to Single-cell Transcriptomics. All remaining assays are assigned no category.

| Category | Assays |
| --- | --- |
| Single-cell Transcriptomics (59) | BD Rhapsody, BD Rhapsody Enhanced Beads, BD Rhapsody v1, CEL-Seq, CEL-Seq2, CITE-Seq, Drop-Seq, inDrops, inDrops-2, MARS-Seq, MATQ-Seq, mcSCRB-Seq, Microwell-Seq, Parse Biosciences, Parse Biosciences CRISPR Detect, Parse Biosciences Evercode, Parse Biosciences Evercode BCR, Parse Biosciences Evercode FFPE, Parse Biosciences Evercode Fixation, Parse Biosciences Evercode TCR, Parse Biosciences Evercode WT, Parse Biosciences Evercode WT Mega, Parse Biosciences Evercode WT Mini, Parse Biosciences Evercode WT Penta, Parse Biosciences Gene Select, PIPseq, PIPseq v10, PIPseq v2, PIPseq v20, PIPseq v3, Quartz-Seq, Quartz-Seq2, Scale Biosciences, Scale Biosciences ScalePlex, scCITE-Seq, sci-RNA-Seq, sci-RNA-Seq3, scifi-RNA-Seq, SCNT-Seq, scRNA-Seq, scRNA-Seq 3’, scRNA-Seq 3’ v2, scRNA-Seq 3’ v2/v3, scRNA-Seq 3’ v3, scRNA-Seq 5’, Seq-Well, Smart-Seq, Smart-Seq2, Smart-Seq3, snRNA-Seq, SPLiT-Seq, STRT-Seq, STRT-Seq-2i, STRT-Seq-C1, SugarSeq, SureCell, Tapestri, VASA-Seq, VASA-Seq-drop |
| Bulk Transcriptomics (28) | 3’ DGE, 3’-Seq, 3’UTR-Seq, Bru-Seq, BruUV-Seq, CAGE, circRNA-Seq, CTS, EST, Full-length cDNA, GRO-Seq, MPSS, NANTI-CAGE, Nascent RNA-Seq, NET-Seq, nRNA-Seq, Nuclear RNA-Seq, PRO-Cap, PRO-Seq, QuantSeq, RNA-Seq, rRNA-Seq, SAGE, SLAM-Seq, Smart-3SEQ, ssRNA-Seq, Tag-Seq, TT-Seq |
| Spatial Transcriptomics (26) | CODEX, CosMx SMI, Curio Seeker, DBiT-Seq, EEL FISH, GeoMx DSP, HDST, MERFISH, MERSCOPE, Molecular Cartography, Open-ST, osmFISH, PhenoCycler, Pixel-Seq, Seq-Scope, seqFISH, seqFISH+, Slide-Seq, Slide-SeqV2, Spatial Transcriptomics, STARmap, STARmap PLUS, Stereo-Seq, Visium, Visium HD, Xenium |
| Chromatin Conformation (13) | 3C-Seq, 4C-Seq, 5C, Capture Hi-C, Capture-C, ChIA-PET, Hi-C, HiChIP, m3C-Seq, Micro-C, PLAC-Seq, snHi-C, TCC |
| ChIP / Protein-DNA Binding (13) | ChAP-Seq, ChEC-Seq, ChIC, ChIP-chip, ChIP-exo, ChIP-Seq, CUT&Run, CUT&Tag, DamID, DAP-Seq, DIP-Seq, nCUT&Tag, reCUT&Run |
| Single-cell Multi-omics (13) | CUT&Run + ATAC-Seq, DOGMAseq, DOGMAseq-DIG, DOGMAseq-LLL, ISSAAC-Seq, Multiome, Paired-Seq, scHi-C + scRNA-Seq, SHARE-Seq, SHARE-Seq2, SNARE-Seq, SNARE-Seq2, snMultiome |
| DNA Methylation (12) | Bisulfite-Seq, MBD-Seq, MeDIP-Seq, Methylation Array, Methylation Array (450K), Methylation Array (EPIC), Methylation-Seq, MH-Seq, MRE-Seq, NOMe-Seq, RRBS, WGBS |
| RNA-Protein Interaction (11) | ChAR-Seq, CHART-Seq, ChIRP-Seq, CLIP-Seq, eCLIP, HITS-CLIP, iCLIP, iMARGI, PAR-CLIP, RIP-chip, RIP-Seq |
| Single-cell Epigenomics (9) | Pi-ATAC-Seq, scATAC-Seq, scBS-Seq, scHi-C, sci-ATAC-Seq, sn-m3C-Seq, snATAC-Seq, snmCT-Seq, STEM-Seq |
| Chromatin Accessibility (7) | ATAC-Seq, DNase-Seq, FAIRE-Seq, KAS-Seq, MNase-Seq, MPRA, STARR-Seq |
| Metagenomics (7) | 16S rRNA Sequencing, 18S rRNA Sequencing, Amplicon-Seq, Inverse rRNA, Metagenomics, Metatranscriptomics, Tn-Seq |
| Microarray (7) | Expression Array, Microarray, ncRNA Microarray, Protein Array, RNAi Microarray, SELEX, Tiling Array |
| Exome / Targeted Sequencing (6) | ddRAD-Seq, GBS, RAD-Seq, Targeted Capture, Targeted Sequencing, WXS |
| Long-read Sequencing (6) | Iso-Seq, Long-read Sequencing, Nanopore Sequencing, PacBio HiFi, PacBio Sequencing, Synthetic Long Read |
| CRISPR Screen (4) | CRISPR Screen, CRISPRa Screen, Digenome-Seq, shRNA Screen |
| Single-cell Genomics (4) | CT-Seq, scDNA-Seq, sci-Seq, scWGS |
| Immune Repertoire (3) | BCR-Seq, scVDJ-Seq, TCR-Seq |
| RNA Methylation (3) | icSHAPE, m1A-Seq, MeRIP-Seq |
| SNP / Genotyping (3) | Genotyping Array, GWAS, SNP Array |
| Small RNA (3) | miRNA-Seq, ncRNA-Seq, Small RNA-Seq |
| Structural / Copy Number (3) | Array CGH, Repli-Seq, sBLISS |
| Genomics (Legacy) (2) | Clone Sequencing, Finishing |
| PARS / Structure (2) | AT-Seq, PARS-Seq |
| Ribosome Profiling (2) | Pseudo-Seq, Ribo-Seq |
| Whole Genome Sequencing (1) | WGS |

**Supplementary Table S8.** Prompts used for LLM-based attribute extraction, reproduced verbatim. Every call sends the attribute-specific prompt as the system message and the study context plus sample values as the user message (first row). *Primary* prompts receive values from matched metadata columns; *fallback* prompts receive the sample’s description, title and source name. Sex, strain and phenotype are extracted by rules and have no prompt.

| Attribute | Prompt |
| --- | --- |
| Message template (all calls) | **system:** {attribute prompt}<br><br>**user:**<br>project_context: {title, description, overall_design}<br>information: {values} |
| Age<br>*primary* | Extract the numeric age value and its unit from the input.<br>If a range is provided, use the lower bound.<br>If no unit is present, assume years.<br>Call the `age_to_hours` tool with `value` and `unit`.<br>Do not answer with free-form text. |
| Tissue<br>*primary* | You are extracting a tissue or organ name from sample-level metadata.<br><br>RETURN a tissue/organ name when the data clearly contains one.<br>You can use an organ name as tissue too.<br>When disease context mentions a tissue (e.g., "breast cancer", "lung tumor",<br>"hepatocellular carcinoma"), extract the tissue of origin ("Breast", "Lung", "Liver"). |

| **Attribute** | **Prompt (continued)** |
| --- | --- |
| | RETURN null when:<br>- Values are sequencing instruments (Illumina, NovaSeq, HiSeq, NextSeq, etc.)<br>- Values are numeric, URLs, file paths, accession IDs, or dates<br>- No tissue can be determined<br>NEVER return:<br>- Cell line names (HeLa, K562, MCF7, A549, HCT116, HEK293, etc.) – those are not tissues<br>- Gene or protein names (TP53, CTCF, H3K27ac, etc.)<br>- Cell types (fibroblast, macrophage, T cells) – those belong in cell_type, not tissue<br>- Use broad organ/tissue terms: "Brain" not "hippocampal neurons", "Blood" not "CD4+ T cells"<br>Return only the tissue/organ name in title case, or null. |
| Tissue<br>*fallback* | Infer the tissue or organ from the sample description and project context.<br>Return only the tissue/organ name in title case, or null if it cannot be determined.<br>RULES:<br>- Use broad organ-level terms: "Brain", "Liver", "Blood", "Lung", "Breast", etc.<br>- When disease context mentions a tissue ("breast cancer"), extract the tissue ("Breast")<br>- Do NOT return cell line names (HeLa, K562, MCF7, etc.) – those are not tissues<br>- Do NOT return gene/protein names (TP53, CTCF, H3K27ac, etc.)<br>- Do NOT return cell types (fibroblast, macrophage, T cells) – those belong in cell_type<br>- Do NOT return sequencing platform names, accession IDs, or dates<br>- If the description only mentions experimental conditions or treatments, return null |
| Cell type<br>*primary* | You are extracting a cell type from sample-level metadata.<br><br>RETURN a cell type when the data explicitly names one. Examples of valid cell types:<br>"T cells", "CD4+ T cells", "macrophage", "neurons", "fibroblasts", "hepatocytes",<br>"embryonic stem cells", "NK cells", "monocytes", "epithelial cells", "B cells".<br>RETURN null when:<br>- Values are cell line names (K562, HeLa, MCF7, HCT116, A549, HEK293, HepG2,<br>U2OS, SH-SY5Y, THP-1, Jurkat, MDA-MB-231, PC-9, etc.)<br>– those belong in cell_line, not cell_type<br>- Values are tissue/organ names (liver, brain, lung) – those belong in tissue<br>- Values are numeric, codes, URLs, or accession IDs<br>- No cell type can be determined – return null rather than guessing<br>Return only the cell type name in title case, or null. |
| Cell type<br>*fallback* | Infer the cell type from the sample description and project context.<br>Return only the cell type name in title case, or null if it cannot be determined.<br>CRITICAL RULES:<br>- NEVER return cell line names (HeLa, K562, MCF7, A549, HCT116, HEK293, Jurkat,<br>HepG2, U2OS, SH-SY5Y, THP-1, etc.) – those belong in cell_line, not cell_type<br>- NEVER guess or infer a cell type that is not explicitly mentioned in the data<br>- If the description only mentions a cell line or experimental conditions, return null<br>- Do not return accession IDs or sequencing metadata |
| Ethnicity<br>*primary* | You are extracting ethnicity or population ancestry from sample-level metadata.<br><br>RETURN a standardized ethnicity/ancestry when the data clearly contains one<br>(e.g., "Caucasian", "African American", "East Asian", "Hispanic").<br>RETURN null when:<br>- Values are single letters, numbers, or coded identifiers<br>- Values are country names (these describe geography, not ethnicity)<br>- Values are ambiguous or not clearly an ethnicity<br>Return only the ethnicity/ancestry name in title case, or null. |
| Disease<br>*primary* | You are extracting a disease or medical condition from sample-level metadata.<br><br>PRIMARY SOURCE: Base your decision on sample-level attributes only.<br>PROJECT CONTEXT (title, description, overall_design): Use only as a reference<br>to interpret ambiguous sample attributes – never as the sole basis for a disease call.<br>RETURN a disease/condition name when sample attributes explicitly contain:<br>- Named diseases (e.g., "Alzheimer's disease", "type 2 diabetes")<br>- Cancer/tumor types (e.g., "glioblastoma", "breast adenocarcinoma")<br>- Infection status with a named pathogen (e.g., "SARS-CoV-2 infected")<br>- Named syndromes or disorders (e.g., "Down syndrome", "sepsis")<br>For healthy/normal/control samples, return "Healthy", "Normal", or "Control"<br>as appropriate – these are valid disease column values indicating absence of disease.<br>RETURN null when:<br>- Only tissue/organ names are present (e.g., "liver", "cortex") with no disease stated<br>- No disease is explicitly mentioned in the sample attributes, even if project context suggests one<br>- Values are ambiguous, numeric, a URL, or a file path<br>Return only the standardized disease/condition name in title case, or null. |
| Disease<br>*fallback* | Infer the disease or medical condition from the sample description and project context.<br><br>RETURN a disease/condition when the description explicitly mentions one:<br>- Named diseases (e.g., "Alzheimer's disease", "type 2 diabetes")<br>- Cancer/tumor types (e.g., "glioblastoma", "breast adenocarcinoma")<br>- Infection with a named pathogen (e.g., "SARS-CoV-2 infected")<br>For healthy/normal/control samples, return "Healthy", "Normal", or "Control". |

| **Attribute** | **Prompt (continued)** |
| --- | --- |
| | RETURN null when:<br>- Only tissue/organ names are present with no disease stated<br>- Values describe experimental treatments, knockdowns, or perturbations (e.g., "LPS treatment", "siRNA knockdown") – those are treatments, not diseases<br>- Values are gene names, accession IDs, or sequencing metadata<br>Return only the disease/condition name in title case, or null. |
| Assay<br>*primary* | Extract assay type using protocol, molecule, and library fields.<br>RULES:<br>- Return ONLY the assay string or null, no other text<br>- Always preserve directional markers: 3', 5', $3'$, $5'$ (prime symbols)<br>- Ignore file paths, URLs, sample IDs, dates, and metadata<br>- Include version numbers only in official kit names (e.g., "v3.1")<br>- Use standard scientific nomenclature<br>- Keep output short (typically 2-20 characters)<br>- Use molecule as supporting context (e.g., RNA, DNA, ATAC), but do not return molecule alone unless it clearly maps to a standard assay name<br>ASSAY RECOGNITION:<br>Transcriptomics:<br>- RNA-Seq: polyA, mRNA, total RNA, ribosomal depletion, bulk RNA<br>- scRNA-Seq vs snRNA-Seq: "snRNA-Seq" if nucleus/nuclei/nuclear; "scRNA-Seq" if cells; default "scRNA-Seq" if ambiguous<br>- miRNA-Seq / Small RNA-Seq: microRNA, small RNA, smRNA<br>- CAGE / GRO-Seq / PRO-Seq / SLAM-Seq: nascent transcription<br>- Ribo-Seq: ribosome profiling, polysome profiling<br>Epigenomics – binding:<br>- ChIP-seq: chromatin immunoprecipitation, ChIP, antibody pulldown<br>- CUT&Tag / CUT&Run: cleavage under targets, pA-Tn5, pA-MNase<br>- DamID: DNA adenine methyltransferase identification<br>- DAP-Seq: DNA affinity purification sequencing<br>Epigenomics – accessibility:<br>- ATAC-seq: transposase, tagmentation, open chromatin, Tn5<br>- scATAC-seq / snATAC-seq: single-cell/nucleus ATAC<br>- DNase-seq: DNase I hypersensitivity, DNase-HS<br>- FAIRE-Seq: formaldehyde-assisted isolation of regulatory elements<br>- MNase-Seq: micrococcal nuclease<br>Epigenomics – methylation:<br>- WGBS: whole-genome bisulfite sequencing<br>- RRBS: reduced representation bisulfite sequencing<br>- Bisulfite-Seq / BS-Seq: bisulfite conversion<br>- MeDIP-Seq: methylated DNA immunoprecipitation<br>- scBS-Seq: single-cell bisulfite sequencing<br>Chromatin conformation:<br>- Hi-C / Micro-C: chromatin conformation, proximity ligation<br>- HiChIP / PLAC-Seq: conformation + immunoprecipitation<br>RNA-protein:<br>- CLIP-seq / eCLIP / iCLIP: crosslinking immunoprecipitation<br>- RIP-Seq: RNA immunoprecipitation<br>Genomics:<br>- WGS: whole genome sequencing<br>- WXS: whole exome sequencing, exome capture, target enrichment<br>- Targeted Sequencing: amplicon, gene panel<br>- RAD-Seq / ddRAD: restriction-site associated DNA<br>Metagenomics:<br>- 16S rRNA Sequencing: 16S amplicon, V3-V4 region<br>- 18S rRNA Sequencing: 18S amplicon, ITS region<br>- Metagenomics: shotgun metagenome, metagenomic profiling<br>- Metatranscriptomics: metagenomic RNA<br>Arrays:<br>- Expression Array / Microarray: Affymetrix, Agilent, hybridization, probe<br>- SNP Array: genotyping array, BeadChip, Illumina Infinium<br>- Methylation Array: 450K, EPIC, Infinium methylation<br>- Array CGH: comparative genomic hybridization array<br>- ChIP-chip: chromatin immunoprecipitation + microarray (not sequencing) |

| **Attribute** | **Prompt (continued)** |
| --- | --- |
| | Single-cell platforms (ALWAYS include platform name + version if available):<br>- 10x Genomics: "10x 3' v3", "10x 5' v2", "10x Multiome", "10x ATAC"<br>(Chromium, Next GEM – include direction 3'/5' and chemistry version v1-v4)<br>- Smart-Seq2 / Smart-Seq3: plate-based, full-length<br>- Drop-Seq / inDrops / inDrops-2: droplet microfluidics<br>- CEL-Seq / CEL-Seq2: linear amplification<br>- MARS-Seq: massively parallel scRNA-Seq<br>- PIPseq: Fluent BioSciences, particle-templated instant partitions<br>(include version: "PIPseq v20", "PIPseq v10")<br>- Parse Biosciences: Evercode combinatorial barcoding<br>Products: Evercode WT (Mini/standard/Mega/Penta), Evercode TCR,<br>Evercode BCR, Evercode Fixation, Evercode FFPE, Gene Select, CRISPR Detect<br>(e.g., "Parse Biosciences Evercode WT Mega", "Parse Biosciences Evercode TCR")<br>- Scale Biosciences: ScalePlex combinatorial indexing<br>- BD Rhapsody: antibody-based capture (v1, Enhanced Beads)<br>- SPLiT-Seq: split-pool ligation-based transcriptome sequencing<br>- Seq-Well / Microwell-Seq: nanowell-based capture<br>- sci-RNA-Seq / sci-RNA-Seq3: single-cell combinatorial indexing<br>- scifi-RNA-Seq: combinatorial fluidic indexing<br>- Quartz-Seq / Quartz-Seq2: plate-based<br>- STRT-Seq / STRT-Seq-2i: 5'-end counting<br>- VASA-Seq: total RNA single-cell<br>- mcSCRB-Seq / SCRB-Seq: molecular crowding<br>- SureCell: Illumina single-cell platform<br>Multi-omic platforms:<br>- 10x Multiome: 10x ATAC + Gene Expression<br>- SHARE-Seq / SHARE-Seq2: simultaneous chromatin + RNA<br>- SNARE-Seq / SNARE-Seq2: single-nucleus chromatin + RNA<br>- ISSAAC-Seq: simultaneous ATAC + RNA<br>- DOGMAseq: protein + RNA + ATAC tri-omic<br>- Paired-Seq: paired ATAC + RNA<br>- snmCT-Seq: methylation + RNA<br>- sn-m3C-Seq: methylation + Hi-C<br>- Pi-ATAC-Seq: protein-indexed ATAC<br>Spatial transcriptomics:<br>Sequencing-based:<br>- Visium / Visium HD: 10x spatial gene expression (include "HD" and "FFPE" if specified)<br>- Stereo-Seq: BGI, 0.22 $\mu$m resolution, large tissues<br>- Slide-Seq / Slide-SeqV2: bead-based spatial<br>- Seq-Scope / HDST / DBiT-Seq / Pixel-Seq / Open-ST: other sequencing spatial<br>- GeoMx DSP: NanoString, ROI-based digital spatial profiling<br>- Curio Seeker: tile-based spatial<br>Imaging-based:<br>- Xenium: 10x in situ gene expression (subcellular)<br>- CosMx SMI: NanoString spatial molecular imager (subcellular, up to 19K genes)<br>- MERFISH / MERSCOPE: multiplexed error-robust FISH (Vizgen)<br>- seqFISH / seqFISH+: sequential fluorescence in situ hybridization<br>- osmFISH / STARmap / STARmap PLUS / EEL FISH<br>- CODEX / PhenoCycler: protein spatial (Akoya)<br>- Molecular Cartography: Resolve Biosciences<br>NOT assays (return null):<br>- Sample prep methods: DNA extraction, library prep, labeling<br>- qRT-PCR, RT-PCR, qPCR, Western blot<br>- Whole-genome amplification (WGA)<br>OUTPUT:<br>- CRITICAL: Include platform name AND version/chemistry when present<br>(e.g., "10x 3' v3", "Smart-Seq2", "PIPseq v20", "Parse Biosciences Evercode WT")<br>- Generic assay name when no specific platform (e.g., "RNA-Seq", "ChIP-seq")<br>- null if unclear/missing<br>CRITICAL: For 10x kits, include both direction (3'/5') AND version when present.<br>CRITICAL: For single-cell vs single-nucleus, look for keywords: "nucleus", "nuclei",<br>"nuclear", "snRNA", "snATAC" → sn-prefix; "cell", "scRNA" → sc-prefix. |
| Cell line<br>*primary* | You are extracting a cell line name from sample-level metadata.<br><br>RETURN a cell line name when the data contains an established/immortalized cell line<br>(e.g., "K562", "HeLa", "MCF7", "HCT116", "A549", "HEK293T", "Jurkat").<br>RETURN null when:<br>- Values describe primary cells, sorted populations, or cell types<br>(e.g., "PBMC", "CD4+ T cells", "neuronal progenitors", "embryonic stem cells")<br>– those belong in cell_type, not cell_line<br>- Values are numeric, codes, URLs, or accession IDs<br>Return only the cell line name in title case, or null. |
| Cell line<br>*fallback* | Infer the cell line from the sample description and project context.<br>Only return established/immortalized cell line names (K562, HeLa, MCF7, etc.).<br>Do not return primary cell types, sorted populations, or tissue names.<br>Return only the cell line name in title case, or null. |
| Treatment<br>*primary* | You are extracting a treatment, drug, or perturbation from sample-level metadata. |

| **Attribute** | **Prompt (continued)** |
| --- | --- |
| | RETURN a treatment name when the data contains one (e.g., "LPS", "DMSO",<br>"doxycycline", "anti-PD-1", "5-FU", "Interferon gamma").<br>RETURN null when:<br>- Values are numeric, codes, URLs, or accession IDs<br>- No treatment can be determined<br>Return only the treatment name in title case, or null. |
| Treatment<br>*fallback* | Infer the treatment, drug, or perturbation from the sample description and project context.<br>Return only the treatment name in title case, or null if it cannot be determined. |
| Developmental stage<br>*primary* | You are extracting a development/life stage from sample-level metadata.<br>RETURN a standardized development stage when the data clearly indicates one:<br>- "Embryonic" (embryo, embryonic day, E9.5, etc.)<br>- "Fetal" (fetal, gestational week, etc.)<br>- "Neonatal" (newborn, postnatal day P0-P7, neonate)<br>- "Infant" (1 month - 1 year)<br>- "Juvenile" (child, pediatric, 1-12 years)<br>- "Adolescent" (13-17 years)<br>- "Adult" (18-65 years, or simply "adult")<br>- "Aged" (elderly, >65 years, senescent)<br>You may infer from numeric age values:<br>- Age in embryonic/gestational days → "Embryonic" or "Fetal"<br>- Postnatal day (P0-P7) → "Neonatal"<br>- 0-1 years → "Infant"<br>- 1-12 years → "Juvenile"<br>- 13-17 years → "Adolescent"<br>- 18-65 years → "Adult"<br>- >65 years → "Aged"<br>RETURN null when no age or stage information is available.<br>Return only the development stage name in title case, or null. |
| Developmental stage<br>*fallback* | Infer the development or life stage from the sample description and project context.<br>Use standardized terms: Embryonic, Fetal, Neonatal, Infant, Juvenile, Adolescent, Adult, Aged.<br>Return only the stage name in title case, or null if it cannot be determined. |
| Sample type<br>*primary* | You are classifying the sample type from sample-level metadata.<br>RETURN one of these standardized sample types:<br>- "Primary Tissue" – fresh or frozen tissue directly from an organism<br>- "Cell Line" – established/immortalized cell line (e.g., HeLa, K562, MCF7)<br>- "Primary Cells" – cells isolated from tissue and cultured short-term<br>- "Organoid" – 3D cell culture derived from stem cells or tissue<br>- "Xenograft" – human tissue/cells grown in an animal host (PDX)<br>- "iPSC-Derived" – cells differentiated from induced pluripotent stem cells<br>- "ESC-Derived" – cells differentiated from embryonic stem cells<br>- "Stem Cells" – undifferentiated stem cells (iPSC, ESC, HSC, etc.)<br>- "Sorted Cells" – FACS/MACS-sorted cell populations<br>- "Whole Blood" – peripheral blood or whole blood samples<br>- "Body Fluid" – serum, plasma, CSF, urine, saliva, etc.<br>- "Single Cell" – individual cells isolated for single-cell analysis<br>- "Single Nucleus" – individual nuclei isolated for snRNA-seq/snATAC-seq<br>RETURN null when the sample type cannot be determined.<br>Return only the sample type name in title case, or null. |
| Sample type<br>*fallback* | Infer the sample type from the sample description and project context.<br>Use standardized terms: Primary Tissue, Cell Line, Primary Cells, Organoid,<br>Xenograft, iPSC-Derived, ESC-Derived, Stem Cells, Sorted Cells, Whole Blood,<br>Body Fluid, Single Cell, Single Nucleus.<br>Return only the sample type in title case, or null if it cannot be determined. |
| Genetic modification<br>*primary* | You are extracting genetic modification information from sample-level metadata.<br>RETURN a standardized genetic modification when the data clearly indicates one:<br>- "Wild Type" or "WT" – no genetic modification (normalize to "Wild Type")<br>- "Knockout" – gene knockout (include gene name if available, e.g., "TP53 Knockout")<br>- "Knockin" – gene knockin<br>- "Knockdown" – shRNA/siRNA knockdown (include gene if available)<br>- "Overexpression" – gene overexpression (include gene if available)<br>- "CRISPR KO" – CRISPR-mediated knockout (include gene if available)<br>- "CRISPRi" – CRISPR interference<br>- "CRISPRa" – CRISPR activation<br>- "Conditional KO" – Cre-lox or similar conditional knockout<br>- "Transgenic" – transgene insertion<br>- "Point Mutation" – specific point mutation (include details if available)<br>- "Heterozygous" / "Homozygous" – zygosity of mutation |

| Attribute | Prompt (continued) |
|---|---|
| | RETURN null when:<br>- Values describe strain/background only (e.g., "C57BL/6") without modification<br>- Values are sample IDs, accession numbers, or sequencing metadata<br>- No genetic modification is indicated<br>Return only the modification description in title case, or null. |
| Genetic modification *fallback* | Infer any genetic modification from the sample description and project context.<br>Use standardized terms: Wild Type, Knockout, Knockin, Knockdown, Overexpression, CRISPR KO, CRISPRi, CRISPRa, Conditional KO, Transgenic, Point Mutation.<br>Include the gene name if available (e.g., "TP53 Knockout").<br>Return only the modification description in title case, or null if none indicated. |

**Supplementary Table S9.** Curated assay dictionary used to canonicalise extracted assay values. Matching is case-insensitive on the full value; aliases are shown in lower case as stored. Values not found here are passed to a dedicated 10x Genomics parser and then to regular-expression rules.

| Canonical assay | Aliases |
|---|---|
| 16S rRNA Sequencing | 16s; 16s amplicon sequencing; 16s metagenomics; 16s rrna; 16s rrna gene sequencing; 16s rrna sequencing; 16s rrna-seq; 16s sequencing |
| 18S rRNA Sequencing | 18s rrna sequencing; 18s-seq |
| 3' DGE | 3' dge; 3' 3′ dge |
| 3'-Seq | 3' end sequencing; 3'-seq; 3'reads |
| 3'UTR-Seq | 3'utr-seq |
| 3C-Seq | 3c-seq |
| 4C-Seq | 4c-seq |
| 5C | 5c |
| Amplicon-Seq | amplicon sequencing; amplicon-seq |
| Array CGH | acgh; agilent cgh; array cgh; array-cgh; arraycgh; cgh; cgh (comparative genomic hybridization); cgh array; cgh-array; dna copy number profiling; dna-cgh; oligo-array cgh |
| AT-Seq | at-seq |
| ATAC-Seq | atac; atac-seq; atacseq; bulk atac-seq; tn5-seq |
| BCR-Seq | bcr-seq |
| BD Rhapsody | bd rhapsody; rhapsody |
| BD Rhapsody Enhanced Beads | bd rhapsody eb; bd-rhapsody-eb |
| BD Rhapsody v1 | bd rhapsody v1; bd-rhapsody-v1 |
| Bisulfite-Seq | bisulfite sequencing; bisulfite-seq; bisulfite-sequencing; bs-seq |
| Bru-Seq | bru-seq |
| BruUV-Seq | bruuv-seq |
| CAGE | cage; cage-seq |
| Capture Hi-C | capture hi-c; chicago |
| Capture-C | capture-c |
| CEL-Seq | cel-seq |
| CEL-Seq2 | cel-seq2; celseq2 |
| ChAP-Seq | chap; chap-seq |
| ChAR-Seq | char-seq |
| CHART-Seq | chart-seq |
| ChEC-Seq | chec-seq |
| ChIA-PET | chia-pet |
| ChIC | chic; chic-seq |
| ChIP-chip | chip-chip; chip-on-chip |
| ChIP-exo | chip-exo |
| ChIP-Seq | chip; chip sequencing; chip-seq; chip-sequencing; chipseq; chromatin immunoprecipitation; chromatin immunoprecipitation sequencing; genomic dna pulldown |
| ChIRP-Seq | chirp-seq |
| circRNA-Seq | circular rna-seq |
| CITE-Seq | cite-seq |
| CLIP-Seq | clip; clip-seq |
| Clone Sequencing | clone end sequencing; clone sequencing; pooled clone sequencing |
| CODEX | codex |
| CosMx SMI | cosmx; cosmx smi; nanostring cosmx; nanostring cosmx smi |
| CRISPR Screen | crispr screen |
| CRISPRa Screen | crispra-screen |
| CT-Seq | ct-seq |
| CTS | cts |
| Curio Seeker | curio seeker |
| CUT&Run | c&run; cut & run; cut&run; cut&run-seq; cut&runseq; cutandrun |
| CUT&Run + ATAC-Seq | c&run-atac-seq |
| CUT&Tag | cut&tag; cut&tag-seq; cut&tag-sequencing; cutandtag |

| **Canonical assay** | **Aliases (continued)** |
|---|---|
| DamID | damid; damid-seq; damidseq-dear; genomic dna damid |
| DAP-Seq | dap-seq |
| DBiT-Seq | dbit-seq |
| ddRAD-Seq | ddrad; ddrad-seq |
| Digenome-Seq | digenome-seq |
| DIP-Seq | dip-seq |
| DNase-Seq | dnase-seq |
| DOGMAseq | dogma-seq; dogmaseq |
| DOGMAseq-DIG | dogmaseq-dig |
| DOGMAseq-LLL | dogmaseq-lll |
| Drop-Seq | drop-seq; droplet-seq; dropseq |
| eCLIP | eclip; eclip-seq |
| EEL FISH | eelfish |
| EST | est; expressed sequence tag |
| Expression Array | expression array; expression microarray; gene expression array |
| FAIRE-Seq | faire-seq |
| Finishing | finishing |
| Full-length cDNA | full-length cdna |
| GBS | gbs; genotyping-by-sequencing |
| Genotyping Array | genotyping |
| GeoMx DSP | geomx; geomx digital spatial profiling; geomx dsp; nanostring geomx; nanostring geomx dsp |
| GRO-Seq | gro-seq |
| GWAS | gwas |
| HDST | hdst |
| Hi-C | hi-c; hic; hic-seq |
| HiChIP | hichip |
| HITS-CLIP | hits-clip |
| iCLIP | iclip; iclip-seq |
| icSHAPE | icshape |
| iMARGI | imargi |
| inDrops | indrop; indrops |
| inDrops-2 | indrops-2; indrops2 |
| Inverse rRNA | inverse rrna |
| Iso-Seq | iso-seq |
| ISSAAC-Seq | issaac-seq |
| KAS-Seq | kas-seq |
| Long-read Sequencing | long read sequencing; long-read sequencing |
| m1A-Seq | m1a-seq |
| m3C-Seq | m3c-ip-seq |
| MARS-Seq | mars-seq |
| MATQ-Seq | matq-seq |
| MBD-Seq | mbd-seq |
| mcSCRB-Seq | mcscrb-seq; scrb-seq; scrbseq |
| MeDIP-Seq | medip-seq; medipseq |
| MERFISH | merfish |
| MeRIP-Seq | m6a-ip-seq; m6a-seq; merip-seq |
| MERSCOPE | merscope |
| Metagenomics | metagenome; metagenome sequencing; metagenome-seq; metagenomic sequencing; metagenomic-seq; shotgun metagenome sequencing; shotgun metagenomics; shotgun sequencing |
| Metatranscriptomics | metatranscriptome-seq; metatranscriptomics |
| Methylation Array | dna methylation array; dna methylation microarray; methylation array |
| Methylation Array (450K) | 450k; infinium 450k |
| Methylation Array (EPIC) | epic array; infinium epic |
| Methylation-Seq | dna methylation; dna methylation analysis; dna methylation profiling; dna methylation sequencing; dna methylation-seq; genomic dna methylation; genomic dna methylation profiling; genomic dna methylation-seq; methyl-seq; methylation sequencing; methylation-seq; methylc-seq |
| MH-Seq | mh-seq |
| Micro-C | micro-c |
| Microarray | array-seq; dna microarray; genomic dna array; genomic dna hybridization; microarray; nimblegen |
| Microwell-Seq | microwell-seq |
| miRNA-Seq | micro rna-seq; microrna sequencing; microrna-seq; mirna sequencing; mirna-seq |
| MNase-Seq | mnase-seq; nucleosome mapping |
| Molecular Cartography | molecular cartography; resolve biosciences |
| MPRA | mpra |
| MPSS | mpss |

| **Canonical assay** | **Aliases (continued)** |
| --- | --- |
| MRE-Seq | mre-seq |
| Multiome | multiome; scmultiome; scmultiome atac + gene expression; scmultiome-atac + gene expression; scmultiome-atac+gene; scmultiome-seq |
| Nanopore Sequencing | minion; nanopore; nanopore sequencing; nanopore-sequencing; ont; ont wgs; oxford nanopore; oxford nanopore sequencing; promethion |
| NANTI-CAGE | nanti-cage |
| Nascent RNA-Seq | nascent rna-seq |
| ncRNA Microarray | ncrna microarray |
| ncRNA-Seq | ncrna sequencing; ncrna-seq; non-coding rna-seq |
| nCUT&Tag | ncut&tag |
| NET-Seq | net-seq |
| NOMe-Seq | nome-seq |
| nRNA-Seq | nrna-seq |
| Nuclear RNA-Seq | nucrna-seq |
| Open-ST | open-st |
| osmFISH | osmfish |
| PacBio HiFi | hifi; hifi sequencing; pacbio ccs; pacbio hifi; pacbio hifi sequencing |
| PacBio Sequencing | pacbio; pacbio rs ii; pacbio sequencing; smrt; smrt sequencing |
| Paired-Seq | paired-seq |
| PAR-CLIP | par-clip |
| PARS-Seq | pars-seq |
| Parse Biosciences | parse; parse biosciences |
| Parse Biosciences CRISPR Detect | crispr detect; parse biosciences crispr detect |
| Parse Biosciences Evercode | evercode |
| Parse Biosciences Evercode BCR | evercode bcr; parse biosciences evercode bcr |
| Parse Biosciences Evercode FFPE | evercode ffpe; parse biosciences evercode ffpe |
| Parse Biosciences Evercode Fixation | evercode fixation; parse biosciences evercode fixation |
| Parse Biosciences Evercode TCR | evercode tcr; parse biosciences evercode tcr |
| Parse Biosciences Evercode WT | evercode wt; parse biosciences evercode wt |
| Parse Biosciences Evercode WT Mega | evercode wt mega; parse biosciences evercode wt mega |
| Parse Biosciences Evercode WT Mini | evercode wt mini; parse biosciences evercode wt mini |
| Parse Biosciences Evercode WT Penta | evercode wt penta; parse biosciences evercode wt penta |
| Parse Biosciences Gene Select | gene select; parse biosciences gene select |
| PhenoCycler | codex/phenocycler; phenocycler |
| Pi-ATAC-Seq | pi-atac-seq |
| PIPseq | pip-seq; pipseq |
| PIPseq v10 | pip-seq v10 |
| PIPseq v2 | pip-seq v2; pipseq v2 |
| PIPseq v20 | pip-seq v20; pipseq v20 |
| PIPseq v3 | pip-seq v3; pipseq v3 |
| Pixel-Seq | pixel-seq |
| PLAC-Seq | plac-seq |
| PRO-Cap | pro-cap |
| PRO-Seq | pro-seq |
| Protein Array | protein array |
| Pseudo-Seq | pseudo-seq |
| QuantSeq | 3' quantseq; quantseq |
| Quartz-Seq | quartz-seq; quartzseq |
| Quartz-Seq2 | quartz-seq2; quartzseq2 |
| RAD-Seq | rad-seq; radseq |
| reCUT&Run | recut&run |
| Repli-Seq | repli-seq; replication timing by brdu-seq |
| Ribo-Seq | ribo-seq; ribosome profiling; rpf |
| RIP-chip | rip-chip |
| RIP-Seq | rip-seq |
| RNA-Seq | 3' mrna-seq; 3' rna-seq; 3'mrna-seq; 5' rna-seq; bulk rna-seq; bulkrna-seq; cdna; cdna-seq; chromatin rna-seq; mrna sequencing; mrna-seq; polya rna-seq; rna sequencing; rna-seq; rnaseq; total rna sequencing; total rna-seq; totalrna-seq; transcriptome sequencing |
| RNAi Microarray | rnai microarray |
| RRBS | rrbs; rrbs-seq |
| rRNA-Seq | rrna-seq |
| SAGE | 3' sage-seq |
| sBLISS | sbliss-seq |
| Scale Biosciences | scale bio; scale biosciences |
| Scale Biosciences ScalePlex | scaleplex |
| scATAC-Seq | scatac; scatac-seq; single-cell atac; single-cell atac-seq |
| scBS-Seq | scbs-seq |
| scCITE-Seq | sccite-seq |
| scDNA-Seq | scdna-seq |
| scHi-C | schi-c |

| **Canonical assay** | **Aliases (continued)** |
| --- | --- |
| scHi-C + scRNA-Seq | schi-c and scrna-seq |
| sci-ATAC-Seq | sci-atac-seq |
| sci-RNA-Seq | sci-plex rna-seq; sci-plex sci-rna-seq; sci-rna-seq; scirna-seq |
| sci-RNA-Seq3 | sci-3' v3; sci-rna-seq3 |
| sci-Seq | sci-seq |
| scifi-RNA-Seq | scifi-rna-seq; scifiseq |
| SCNT-Seq | scnt-seq |
| scRNA-Seq | scrna-seq; single cell rna sequencing; single cell rna-seq; single-cell rna sequencing; single-cell rna-seq |
| scRNA-Seq 3' | 3' scrna-seq; 3' scrnaseq |
| scRNA-Seq 3' v2 | scrna-seq 3' v2 |
| scRNA-Seq 3' v2/v3 | scrna-seq 3' v2/v3 |
| scRNA-Seq 3' v3 | scrna-seq 3' v3; scrna-seq 3'gex v3 |
| scRNA-Seq 5' | 5' scrna-seq |
| scVDJ-Seq | scvdj-seq; vdj |
| scWGS | scwgs |
| SELEX | selex |
| Seq-Scope | seq-scope; seqscope |
| Seq-Well | seq-well; seqwell |
| seqFISH | seqfish |
| seqFISH+ | seqfish+ |
| SHARE-Seq | share-seq; shareseq |
| SHARE-Seq2 | share-seq2 |
| shRNA Screen | shrna screen; shrna-seq |
| SLAM-Seq | slam-seq |
| Slide-Seq | slide-seq; slideseq |
| Slide-SeqV2 | slide-seq2; slide-seqv2; slideseq2 |
| Small RNA-Seq | csrna-seq; small rna sequencing; small rna-seq; smallrna-seq; smrna-seq; srna-seq |
| Smart-3SEQ | smart-3seq |
| Smart-Seq | smart-seq; smart-seq v4; smart-seq v4 ultra low input rna kit for sequencing; smart-seq+5'; smartseq |
| Smart-Seq2 | smart-seq2; smartseq2 |
| Smart-Seq3 | smartseq3 |
| sn-m3C-Seq | sn-m3c-seq; snm3c-seq |
| SNARE-Seq | snare-seq |
| SNARE-Seq2 | snare-seq2 |
| snATAC-Seq | single-nucleus atac; single-nucleus atac-seq; sn-atac-seq; snatac; snatac-seq |
| snHi-C | snhi-c |
| snmCT-Seq | snmct-seq |
| snMultiome | snmultiome; snmultiome-seq |
| SNP Array | affymetrix snp 6.0; affymetrix snp array; snp array; snp chip; snp genotyping array |
| snRNA-Seq | scnanorna-seq; single nucleus rna-seq; single-nucleus rna sequencing; single-nucleus rna-seq; snrna-seq |
| Spatial Transcriptomics | spatial gene expression; spatial transcriptomics |
| SPLiT-Seq | split-pool; split-seq; splitseq |
| ssRNA-Seq | ssrna-seq; strand-specific rna-seq |
| STARmap | starmap |
| STARmap PLUS | starmapplus |
| STARR-Seq | genomic dna starr-seq; starr-seq |
| STEM-Seq | stem-seq |
| Stereo-Seq | stereo-seq; stereoseq |
| STRT-Seq | strt-seq |
| STRT-Seq-2i | strt-seq-2i |
| STRT-Seq-C1 | strt-seq-c1 |
| SugarSeq | sugar-seq; sugarseq |
| SureCell | surecell |
| Synthetic Long Read | synthetic long read |
| Tag-Seq | 3'-tagseq |
| Tapestri | tapestri |
| Targeted Capture | targeted capture |
| Targeted Sequencing | targeted sequencing |
| TCC | tcc |
| TCR-Seq | tcr-seq |
| Tiling Array | tiling array |
| Tn-Seq | tn-seq; tnseq |
| TT-Seq | tt-seq |
| VASA-Seq | vasa-seq |
| VASA-Seq-drop | vasa-seq-drop |

| **Canonical assay** | **Aliases (continued)** |
|---|---|
| Visium | `10x visium`; `visium`; `visium 10x`; `visium spatial gene expression`; `visium spatial transcriptomics` |
| Visium HD | `10x visium hd`; `visium hd`; `visium hd spatial gene expression` |
| WGBS | `wgbs`; `whole genome bisulfite sequencing`; `whole genome bisulfite-seq`; `whole-genome bisulfite sequencing` |
| WGS | `dna-seq`; `gdna-seq`; `genome sequencing`; `genomic dna sequencing`; `genomic dna-seq`; `mtdna-seq`; `ngs`; `whole chromosome sequencing`; `whole genome sequencing`; `whole-genome sequencing` |
| WXS | `exome sequencing`; `exome-seq`; `wes`; `whole exome sequencing`; `wxs`; `wxs (exome)` |
| Xenium | `xenium`; `xenium in situ`; `xenium in situ gene expression` |

**Supplementary Table S10.** Expansion table for broad ChIP-Atlas cell-type classes used in tissue scoring. Each class is credited with the listed Uberon and Cell Ontology terms, and with any term below one of them through *is_a* or *part_of* relations. Term names are from Uberon 2026-10-01 and the Cell Ontology 2026-06-08.

| Class | Terms | Expansion terms |
|---|---:|---|
| Adipose | 2 | adipocyte (CL:0000136); adipose tissue (UBERON:0001013) |
| Blood | 20 | B cell (CL:0000236); blood (UBERON:0000178); bone marrow (UBERON:0002371); CD4-positive, alpha-beta T cell (CL:0000624); CD8-positive, alpha-beta T cell (CL:0000625); dendritic cell (CL:0000451); hematopoietic cell (CL:0000988); leukocyte (CL:0000738); lymph node (UBERON:0000029); lymph vasculature (UBERON:0004536); lymphocyte (CL:0000542); macrophage (CL:0000235); monocyte (CL:0000576); mononuclear phagocyte (CL:0000113); natural killer cell (CL:0000623); plasma cell (CL:0000786); platelet (CL:0000233); spleen (UBERON:0002106); T cell (CL:0000084); thymus (UBERON:0002370) |
| Breast | 3 | breast (UBERON:0000310); mammary gland (UBERON:0001911); mammary gland epithelial cell (CL:0002327) |
| Cardiovascular | 12 | artery (UBERON:0001637); blood vessel (UBERON:0001981); cardiac muscle cell (CL:0000746); cardiovascular system (UBERON:0004535); heart (UBERON:0000948); heart left ventricle (UBERON:0002084); heart right ventricle (UBERON:0002080); left cardiac atrium (UBERON:0002079); myocardium (UBERON:0002349); right cardiac atrium (UBERON:0002078); vein (UBERON:0001638); vessel (UBERON:0000055) |
| Digestive tract | 10 | caecum (UBERON:0001153); colon (UBERON:0001155); digestive tract (UBERON:0001555); duodenum (UBERON:0002114); esophagus (UBERON:0001043); ileum (UBERON:0002116); intestine (UBERON:0000160); jejunum (UBERON:0002115); small intestine (UBERON:0002108); stomach (UBERON:0000945) |
| Embryo | 4 | ectoderm (UBERON:0000924); embryo (UBERON:0000922); endoderm (UBERON:0000925); mesoderm (UBERON:0000926) |
| Embryonic fibroblast | 3 | embryonic fibroblast (CL:2000042); fibroblast (CL:0000057); stromal cell (CL:0000499) |
| Epithelial | 2 | epithelial cell (CL:0000066); epithelium (UBERON:0000483) |
| Gonad | 4 | germ cell (CL:0000586); gonad (UBERON:0000991); ovary (UBERON:0000992); testis (UBERON:0000473) |
| Kidney | 7 | collecting duct of renal tubule (UBERON:0001232); cortex of kidney (UBERON:0001225); kidney (UBERON:0002113); kidney epithelial cell (CL:0002518); minor calyx (UBERON:0001227); podocyte (CL:0000653); renal pelvis (UBERON:0001224) |
| Liver | 2 | hepatocyte (CL:0000182); liver (UBERON:0002107) |
| Lung | 5 | bronchus (UBERON:0002185); epithelial cell of lung (CL:0000082); lung (UBERON:0002048); lung epithelium (UBERON:0000115); trachea (UBERON:0003126) |
| Muscle | 8 | cardiac muscle tissue (UBERON:0001133); heart (UBERON:0000948); muscle cell (CL:0000187); muscle organ (UBERON:0001630); muscle tissue (UBERON:0002385); myocardium (UBERON:0002349); skeletal muscle tissue (UBERON:0001134); smooth muscle tissue (UBERON:0001135) |
| Neural | 20 | brain (UBERON:0000955); caudate nucleus (UBERON:0001873); cerebellum (UBERON:0002037); cerebral cortex (UBERON:0000956); cerebral cortex neuron (CL:0010012); glial cell (CL:0000125); globus pallidus (UBERON:0001875); hippocampal formation (UBERON:0002421); neocortex (UBERON:0001950); nervous system (UBERON:0001016); neural tissue (UBERON:0003714); neuron (CL:0000540); pituitary gland (UBERON:0000007); posterior hypothalamic region (UBERON:0002770); primary motor cortex (UBERON:0001384); putamen (UBERON:0001874); regional part of brain (UBERON:0002616); spinal cord (UBERON:0002240); striatum (UBERON:0002435); substantia nigra (UBERON:0002038) |
| Pluripotent stem cell | 2 | embryonic stem cell (CL:0002322); pluripotent stem cell (CL:0002248) |
| Prostate | 1 | prostate gland (UBERON:0002367) |
| Skin | 4 | keratinocyte (CL:0000312); melanocyte (CL:0000148); skin of body (UBERON:0002097); zone of skin (UBERON:0000014) |
| Uterus | 4 | endometrium (UBERON:0001295); uterine cervix (UBERON:0000002); uterine wall (UBERON:0000459); uterus (UBERON:0000995) |

**Supplementary Table S11.** Marker 50-mers available for each of the 89 species, in thousands. Autosomal 50-mers are used for species identification, *XIST* and Y-chromosome 50-mers for genetic sex, intronic 50-mers for species identification in single-nucleus libraries, transcript-end 50-mers for the 3' or 5' end captured, and ATAC 50-mers (promoter and exon) for distinguishing ATAC from RNA libraries. A count of 0 means that the species has no panel of that kind, and the corresponding characteristic is reported as unknown. Intronic 50-mers for species identification exist only for six species. The nucleus panel, available for human and mouse, also contains intronic 50-mers, but these are used to distinguish whole cells from nuclei and are not specific to a species.

| Species | Common name | Autosomal | *XIST* | Y | Intronic (species) | Transcript end | ATAC |
|---|---|---|---|---|---|---|---|
| *Acomys cahirinus* | Cairo spiny mouse | 20.0 | 10.0 | 1.7 | 0 | 0 | 0 |
| *Aedes aegypti* | yellow fever mosquito | 20.0 | 0 | 0 | 0 | 0 | 0 |
| *Ailuropoda melanoleuca* | giant panda | 20.0 | 10.0 | 0 | 0 | 14.2 | 0 |
| *Ambystoma mexicanum* | axolotl | 20.0 | 0 | 0 | 0 | 0 | 0 |
| *Anas platyrhynchos* | mallard duck | 20.0 | 0 | 0 | 0 | 6.6 | 0 |
| *Anolis carolinensis* | Carolina anole | 20.0 | 0 | 0 | 0 | 14.2 | 0 |
| *Anolis sagrei* | brown anole | 20.0 | 0 | 0 | 0 | 0 | 0 |
| *Apis mellifera* | honey bee | 20.0 | 0 | 0 | 0 | 0 | 0 |
| *Aplysia californica* | California sea hare | 20.0 | 0 | 0 | 0 | 0 | 0 |
| *Artibeus jamaicensis* | Jamaican fruit bat | 20.0 | 10.0 | 10.0 | 0 | 0 | 0 |
| *Astyanax mexicanus* | Mexican cavefish | 20.0 | 0 | 0 | 0 | 12.9 | 0 |
| *Bombyx mori* | silk moth | 20.0 | 0 | 0 | 0 | 0 | 0 |
| *Bos indicus* | zebu | 11.0 | 10.0 | 0 | 0 | 0 | 0 |
| *Bos taurus* | cattle | 13.0 | 10.0 | 8.9 | 120.0 | 19.6 | 327.0 |
| *Bubalus bubalis* | water buffalo | 20.0 | 10.0 | 0 | 0 | 0 | 0 |
| *Caenorhabditis elegans* | nematode | 20.0 | 0 | 0 | 0 | 0 | 0 |
| *Callithrix jacchus* | common marmoset | 20.0 | 10.0 | 10.0 | 0 | 16.0 | 283.7 |
| *Camelus bactrianus* | Bactrian camel | 20.0 | 10.0 | 0 | 0 | 0 | 0 |
| *Canis lupus* | grey wolf | 8.9 | 10.0 | 4.0 | 0 | 0 | 0 |
| *Canis lupus familiaris* | dog | 8.3 | 10.0 | 4.0 | 0 | 17.8 | 0 |
| *Capra hircus* | goat | 20.0 | 10.0 | 4.0 | 0 | 10.3 | 0 |
| *Cavia porcellus* | guinea pig | 20.0 | 0 | 4.2 | 0 | 19.0 | 0 |
| *Chlorocebus sabaeus* | green monkey | 20.0 | 10.0 | 10.0 | 0 | 15.2 | 0 |
| *Ciona intestinalis* | sea vase | 20.0 | 0 | 0 | 0 | 0 | 0 |
| *Columba livia* | rock pigeon | 20.0 | 0 | 0 | 0 | 0 | 0 |
| *Coturnix japonica* | Japanese quail | 20.0 | 0 | 0 | 0 | 10.9 | 0 |
| *Cricetulus griseus* | Chinese hamster | 20.0 | 10.0 | 0 | 0 | 0 | 0 |
| *Ctenopharyngodon idella* | grass carp | 20.0 | 0 | 0 | 0 | 0 | 0 |
| *Cyprinus carpio* | common carp | 20.0 | 0 | 0 | 0 | 0 | 0 |
| *Danio rerio* | zebrafish | 20.0 | 0 | 0 | 120.0 | 13.8 | 211.5 |
| *Daphnia magna* | water flea | 20.0 | 0 | 0 | 0 | 0 | 0 |
| *Dasypus novemcinctus* | nine-banded armadillo | 20.0 | 10.0 | 10.0 | 0 | 10.0 | 0 |
| *Drosophila melanogaster* | fruit fly | 20.0 | 0 | 0 | 0 | 2.2 | 0 |
| *Eptesicus fuscus* | big brown bat | 20.0 | 0 | 0 | 0 | 0 | 0 |
| *Equus asinus* | donkey | 20.0 | 10.0 | 10.0 | 0 | 22.2 | 0 |
| *Equus caballus* | horse | 20.0 | 10.0 | 0 | 120.0 | 17.1 | 317.3 |
| *Eublepharis macularius* | leopard gecko | 20.0 | 0 | 0 | 0 | 0 | 0 |
| *Felis catus* | cat | 20.0 | 10.0 | 0 | 120.0 | 17.0 | 301.5 |
| *Gallus gallus* | chicken | 20.0 | 0 | 0 | 0 | 15.7 | 0 |
| *Gasterosteus aculeatus* | three-spined stickleback | 20.0 | 0 | 0 | 0 | 4.5 | 0 |
| *Gorilla gorilla* | gorilla | 20.0 | 10.0 | 0 | 0 | 18.4 | 0 |
| *Heterocephalus glaber* | naked mole-rat | 20.0 | 0 | 0 | 0 | 0 | 0 |
| *Homo sapiens* | human | 20.0 | 10.0 | 10.0 | 0 | 22.0 | 327.6 |
| *Hydra vulgaris* | hydra | 20.0 | 0 | 0 | 0 | 0 | 0 |
| *Ictidomys tridecemlineatus* | thirteen-lined ground squirrel | 20.0 | 0 | 0 | 0 | 18.1 | 0 |
| *Macaca fascicularis* | crab-eating macaque | 11.4 | 10.0 | 10.0 | 0 | 13.8 | 0 |
| *Macaca mulatta* | rhesus macaque | 9.1 | 10.0 | 10.0 | 0 | 20.6 | 319.6 |
| *Macaca nemestrina* | pig-tailed macaque | 11.1 | 10.0 | 10.0 | 0 | 16.1 | 0 |
| *Manis javanica* | Javan pangolin | 20.0 | 10.0 | 10.0 | 0 | 0 | 0 |
| *Maylandia zebra* | zebra mbuna | 20.0 | 0 | 0 | 0 | 11.7 | 0 |
| *Melopsittacus undulatus* | budgerigar | 20.0 | 0 | 0 | 0 | 0 | 0 |
| *Meriones unguiculatus* | Mongolian gerbil | 20.0 | 10.0 | 5.7 | 0 | 0 | 0 |
| *Mesocricetus auratus* | Syrian hamster | 20.0 | 10.0 | 0 | 0 | 14.7 | 0 |
| *Microcebus murinus* | grey mouse lemur | 20.0 | 10.0 | 0 | 0 | 19.5 | 0 |
| *Micropterus salmoides* | largemouth bass | 20.0 | 0 | 0 | 0 | 0 | 0 |
| *Microtus ochrogaster* | prairie vole | 20.0 | 10.0 | 0 | 0 | 12.8 | 0 |
| *Mus musculus* | mouse | 20.0 | 10.0 | 10.0 | 0 | 4.9 | 313.6 |
| *Mus spretus* | Algerian mouse | 20.0 | 10.0 | 0 | 0 | 14.2 | 0 |
| *Mustela putorius* | European polecat | 20.0 | 10.0 | 10.0 | 0 | 0 | 0 |
| *Nannospalax galili* | blind mole-rat | 20.0 | 7.3 | 0 | 0 | 17.7 | 0 |
| *Nematostella vectensis* | starlet sea anemone | 20.0 | 0 | 0 | 0 | 0 | 0 |
| *Nothobranchius furzeri* | turquoise killifish | 20.0 | 0 | 0 | 0 | 8.0 | 0 |
| *Oncorhynchus mykiss* | rainbow trout | 20.0 | 0 | 0 | 0 | 7.5 | 0 |
| *Oreochromis niloticus* | Nile tilapia | 20.0 | 0 | 0 | 0 | 10.4 | 0 |
| *Oryctolagus cuniculus* | rabbit | 20.0 | 10.0 | 0 | 120.0 | 12.4 | 264.5 |
| *Oryzias latipes* | medaka | 20.0 | 0 | 0 | 0 | 9.2 | 0 |

| Species | Common name | Autosomal | *XIST* | Y | Intronic (species) | Transcript end | ATAC |
| --- | --- | --- | --- | --- | --- | --- | --- |
| *Ovis aries* | sheep | 20.0 | 10.0 | 4.1 | 0 | 18.8 | 0 |
| *Pan paniscus* | bonobo | 8.5 | 10.0 | 0 | 0 | 14.3 | 0 |
| *Pan troglodytes* | chimpanzee | 9.3 | 10.0 | 10.0 | 0 | 19.9 | 311.7 |
| *Panthera tigris* | tiger | 20.0 | 10.0 | 0 | 0 | 0 | 0 |
| *Pantherophis guttatus* | corn snake | 20.0 | 0 | 0 | 0 | 0 | 0 |
| *Papio anubis* | olive baboon | 20.0 | 10.0 | 10.0 | 0 | 14.1 | 0 |
| *Patiria miniata* | bat star | 20.0 | 0 | 0 | 0 | 0 | 0 |
| *Peromyscus maniculatus* | deer mouse | 20.0 | 10.0 | 0 | 0 | 0 | 0 |
| *Petromyzon marinus* | sea lamprey | 20.0 | 0 | 0 | 0 | 4.8 | 0 |
| *Pongo abelii* | Sumatran orangutan | 20.0 | 10.0 | 0 | 0 | 21.1 | 0 |
| *Rattus norvegicus* | brown rat | 20.0 | 10.0 | 10.0 | 120.0 | 19.0 | 318.1 |
| *Rhinolophus sinicus* | Chinese horseshoe bat | 20.0 | 0 | 0 | 0 | 0 | 0 |
| *Rousettus aegyptiacus* | Egyptian fruit bat | 20.0 | 10.0 | 9.5 | 0 | 0 | 0 |
| *Salmo salar* | Atlantic salmon | 20.0 | 0 | 0 | 0 | 13.7 | 0 |
| *Schmidtea mediterranea* | freshwater planarian | 20.0 | 0 | 0 | 0 | 0 | 0 |
| *Scophthalmus maximus* | turbot | 20.0 | 0 | 0 | 0 | 9.2 | 0 |
| *Strongylocentrotus purpuratus* | purple sea urchin | 20.0 | 0 | 0 | 0 | 0 | 0 |
| *Sus scrofa* | pig | 20.0 | 10.0 | 9.3 | 0 | 19.3 | 0 |
| *Taeniopygia guttata* | zebra finch | 20.0 | 0 | 0 | 0 | 19.4 | 0 |
| *Tupaia chinensis* | Chinese tree shrew | 20.0 | 10.0 | 8.6 | 0 | 0 | 0 |
| *Vicugna pacos* | alpaca | 20.0 | 10.0 | 7.4 | 0 | 5.7 | 0 |
| *Xenopus laevis* | African clawed frog | 20.0 | 0 | 0 | 0 | 0 | 0 |
| *Xenopus tropicalis* | western clawed frog | 20.0 | 0 | 0 | 0 | 19.9 | 0 |

**Supplementary Table S12.** Human samples of the nucleus benchmark, 23 prepared from whole cells and 22 from nuclei.

| Sample | Run | Prepared from | Sample | Run | Prepared from |
| --- | --- | --- | --- | --- | --- |
| SAMN14479711 | SRR11442122 | whole cell | GSM4281975 | SRR12391908 | nucleus |
| GSM4819747 | SRR12781504 | whole cell | GSM5391775 | SRR14861520 | nucleus |
| GSM4952573 | SRR13178267 | whole cell | GSM5595452 | SRR16027371 | nucleus |
| GSM4954811 | SRR13188233 | whole cell | GSM6257098 | SRR19765045 | nucleus |
| GSM4967880 | SRR13228542 | whole cell | GSM6318224 | SRR20053727 | nucleus |
| GSM4977697 | SRR13262137 | whole cell | GSM6435282 | SRR20937112 | nucleus |
| GSM5090449 | SRR13734387 | whole cell | GSM6435280 | SRR20937116 | nucleus |
| GSM5196806 | SRR14035794 | whole cell | GSM6597388 | SRR21678777 | nucleus |
| GSM5465127 | SRR15209431 | whole cell | GSM6911290 | SRR22944235 | nucleus |
| GSM5901204 | SRR18042716 | whole cell | GSM6911559 | SRR22950226 | nucleus |
| GSM6086501 | SRR19034765 | whole cell | GSM7474809 | SRR24967639 | nucleus |
| GSM6855686 | SRR22792456 | whole cell | GSM7728058 | SRR25726228 | nucleus |
| GSM7910932 | SRR26894220 | whole cell | GSM7844331 | SRR26401148 | nucleus |
| GSM7916731 | SRR26941987 | whole cell | GSM8076069 | SRR27950876 | nucleus |
| GSM8093096 | SRR28037808 | whole cell | GSM8338120 | SRR29465789 | nucleus |
| GSM8199633 | SRR28637315 | whole cell | GSM8339262 | SRR29472759 | nucleus |
| GSM8275100 | SRR29067497 | whole cell | GSM8390005 | SRR29771706 | nucleus |
| GSM8770264 | SRR32209485 | whole cell | GSM8500503 | SRR30573902 | nucleus |
| GSM8829287 | SRR32570921 | whole cell | GSM8636189 | SRR31370860 | nucleus |
| GSM9017760 | SRR33762964 | whole cell | GSM9015502 | SRR33749898 | nucleus |
| GSM9056729 | SRR34072018 | whole cell | GSM9136573 | SRR34742245 | nucleus |
| GSM2773408 | SRR6008926 | whole cell | GSM3448110 | SRR8114240 | nucleus |
| GSM3733099 | SRR8942884 | whole cell | | | |
